# Intrinsic limitations of telomere maintenance promote subtelomeric recombination and diversification in *Saccharomyces cerevisiae*

**DOI:** 10.64898/2026.12.15.774266

**Authors:** Alexandra Avrutis, Rita Hanry, Katsunori Sugimoto

## Abstract

Subtelomeric regions are among the most rapidly evolving domains of eukaryotic genomes, yet the mechanisms underlying their diversification remain poorly understood. To dissect the basis of this plasticity, we developed a genetic assay in *Saccharomyces cerevisiae* that quantifies spontaneous homologous recombination across different positions along chromosome arms. We show that, even in telomerase-proficient wild-type cells, recombination occurs at higher rates near chromosome ends than at centromere-proximal loci, indicating that telomere maintenance does not fully prevent spontaneous terminal recombination. Forced telomerase recruitment suppressed chromosome-end recombination, whereas impaired telomerase activity increased recombination. Elevated temperature also increased subtelomeric recombination, an effect suppressed by forced telomerase recruitment. Molecular and genetic analyses of the recombination products indicated a substantial contribution from break-induced replication. We further show that subtelomeric X-core elements serve as homologous templates for recombination with other X-core sequences while suppressing recombination between internal chromosomal loci and chromosome ends. Together, our findings support a model in which intrinsic limitations in telomere maintenance leave chromosome ends susceptible to spontaneous recombination, providing opportunities for subtelomeric diversification even under unperturbed growth conditions.

**Summary:** Subtelomeric regions near chromosome ends evolve rapidly, yet the mechanisms driving their diversification remain poorly understood. To investigate this process, we developed a genetic assay in the budding yeast *Saccharomyces cerevisiae* to measure spontaneous recombination across chromosome arms. We found that recombination occurs at elevated rates near chromosome ends, even in cells with intact telomere maintenance, and our data implicate break-induced replication in driving these events. Furthermore, repetitive subtelomeric X-core sequences mediate homologous recombination while suppressing it at more internal chromosomal positions. Together, these findings reveal how telomere dynamics and subtelomeric sequence architecture shape chromosome-end recombination and genome diversification.

## Introduction

Subtelomeric regions, which are located immediately adjacent to telomeres of eukaryotic chromosomes, are among the most rapidly evolving domains of genomes, exhibiting high levels of sequence turnover, recombination, and structural variation (Mefford and Trask 2002). These regions contain repetitive DNA sequences near chromosome ends and gene families associated with environmental adaptation and phenotypic diversification. Although their sequence composition varies considerably among eukaryotic species, they often share similar overall organizational features, including an enrichment of repetitive sequences (Mefford and Trask 2002). In *Saccharomyces cerevisiae*, subtelomeric repetitive elements include X-core elements and Y’ sequences (Louis et al. 1994; Louis 1995). The genetic plasticity of these regions is thought to contribute to genome evolution and adaptive diversification (Mefford and Trask 2002; Brown et al. 2010; Kanoh 2023). Recent evidence suggests that subtelomeric diversification, such as large-scale Y’ repeat amplification, can further impact cellular fitness and gene expression (Hénault et al. 2026). Despite this biological significance, the molecular mechanisms underlying this plasticity remain incompletely understood.

Telomeres protect chromosome ends from being recognized as DNA damage sites and maintain chromosome stability through specialized mechanisms involving telomerase and telomere-associated proteins (Wellinger and Zakian 2012; de Lange 2018; Shay and Wright 2019). In most eukaryotes, telomerase counteracts progressive telomere shortening during DNA replication by extending chromosome termini (Wellinger and Zakian 2012; de Lange 2018; Shay and Wright 2019). However, telomerase action is not uniform across chromosome ends: telomerase preferentially targets shorter telomeres but does not efficiently elongate every chromosome end (Teixeira et al. 2004; Greider 2016; Berardi et al. 2026). Consequently, even in cells with fully functional telomerase, telomere extension is inherently variable among individual ends.

When telomere maintenance is impaired, chromosome ends can engage homologous recombination pathways as an alternative mechanism for chromosome-end maintenance (Wellinger and Zakian 2012; Dilley and Greenberg 2015; Sobinoff and Pickett 2017). One possible outcome of such events is break-induced replication (BIR), a *RAD52*-dependent process that repairs one-ended DNA lesions and can generate extensive sequence alterations during DNA synthesis (Kockler et al. 2021; Liu and Malkova 2022). However, recombination-based chromosome-end maintenance has primarily been studied in the context of telomerase loss or defective telomere protection (McEachern and Haber 2006; Cesare and Reddel 2010). Thus, whether and how homologous recombination occurs spontaneously near chromosome ends in telomerase-proficient cells and contributes to subtelomeric organization and diversification remain unclear.

Here, we developed a genetic system in *S. cerevisiae* to quantify spontaneous homologous recombination near chromosome ends and compare it with recombination at internal chromosomal loci. We show that recombination occurs at elevated rates near chromosome ends, even in telomerase-proficient cells, and is modulated by telomere maintenance: enhancing telomerase recruitment suppresses recombination, whereas impairing telomerase function increases it. We further demonstrate that repetitive subtelomeric X-core elements restrict recombination between chromosome ends and internal chromosomal loci while channeling donor choice toward other X-core sequences. Together, these findings reveal how intrinsic limitations of telomere maintenance promote subtelomeric recombination, while subtelomeric sequences shape their own diversification.

## Materials and Methods

### Plasmids

pKS1515, an XbaI site-containing derivative of pKS1506 (Tamai et al. 2024), was constructed as follows. A DNA fragment was generated by PCR amplification using primers 3889 and X001, which introduce an XbaI site. The sequences of oligonucleotides are listed in Supplementary Table S1. The amplified fragment was digested with EcoRI and SalI and used to replace the corresponding EcoRI–SalI fragment in pKS1506.

pKS1526 was constructed as follows. X-core sequences were amplified by PCR using primer pair 3612/3927, which introduces XbaI and EcoRI restriction sites. The resulting PCR product was cloned into XbaI/EcoRI-digested pKS1515. Sequencing analysis confirmed that the insert is most closely related to the X-core sequence at chromosome XIIR in the reference S288C strain (Supplementary Fig. 1). The variable subtelomeric repeat (STR) regions of X-elements consist of repetitive sequences enriched for consensus binding sites for Reb1 and Tbf1 (Fourel et al. 1999; Fukunaga et al. 2012; Wellinger and Zakian 2012), whereas the conserved X-core sequence lacks binding sites for both Tbf1 and Reb1.

YEp-EST1 was constructed by subcloning the *EST1* fragment from YCpU-EST1 (Fukunaga et al. 2012) into YEplac181 (Gietz and Sugino 1988) using BamHI and SalI restriction sites. Similarly, YEp-EST2 was generated by subcloning the *EST2* fragment from pKF404 (Friedman and Cech 1999) into YEplac181 using BamHI and SalI restriction sites. YCp-CDC13-EST1, YCp-CDC13-EST2 and YCp-CDC13-est2-D670A have been described (Evans and Lundblad 1999). The plasmid GAL-HO has been described (Tamai et al. 2024). The oligonucleotides used in this study are listed in Supplementary Table S1.

### Strains

#### Nura-15 cell

The Kan-ura3-ΔC cassette was integrated at the *ADH4* locus, located 15 kb from the telomere (Goto et al. 2015).

#### Nura-0 cell

To generate the *Nura-0* strain, a DNA fragment containing Kan-ura3-ΔC-HO was amplified with primers X002/2182 using pKS1506 as a template, replacing the HO recognition site with a 33-bp telomeric TG repeat (Goto et al. 2015). The fragment was integrated at the *ADH4* locus, generating a telomere adjacent to the 5′ half of the *URA3* sequence.

#### Nura-X-0 cell

DNA fragments containing Kan-ura3-ΔC-X-core were amplified by PCR using primers X002/2182 with pKS1526 as a template, replacing the HO recognition site with a 33-bp telomeric TG repeat. The resulting fragments were integrated into the *ADH4* locus.

#### Nura-M-0 cell

A 400-bp fragment of *MNT2* containing a 33-bp telomeric repeat was amplified from pUN-O0 (Goto et al. 2015) using primers X002/2188 and integrated at the *ADH4* locus.

#### X-core-HOcs-HIS2 cell

Plasmid pKS1526 (KanMX-ura3-X-core-HOcs) was digested with SalI and NotI and integrated at the *ADH4* locus in *mnt2::HIS2* (KSC4352) cells (Tamai et al. 2024).

#### HOcs-HIS2 cell

Plasmid pKS1515 (KanMX-ura3-HOcs) was digested with SalI and NotI and introduced at the *ADH4* locus in *mnt2::HIS2* cells.

### Other constructs

The *HphMX*-*ura3-*Δ*N* cassette was integrated at the *YER186* locus, located 15 kb from the telomere (Goto et al. 2015), and is referred to as *Cra3*. Strains carrying *rad52*Δ, *rif1*Δ *rif2*Δ and *tel1*Δ mutations have been described (Hirano et al. 2009; Fukunaga et al. 2011; Goto et al. 2015; Tamai et al. 2024). The *pol32*Δ and *rad51*Δ strains were generated by a PCR based method (Goldstein and McCusker 1999). The strains used in this study are *MAT*a haploid and isogenic to BF264-15Dau (Richardson et al. 1989). All strains are listed in Supplementary Table S2.

### Fluctuation Assay for Ura⁺ Colony Formation

Cells were streaked onto 5-fluoroorotic acid (5-FOA) plates (Boeke et al. 1987) to obtain single colonies, and individual Ura⁻ colonies were grown to saturation in liquid YEPD medium. Cells carrying *LEU2*-marked plasmids were streaked onto leucine-dropout 5-FOA plates, and individual colonies were grown to saturation in the corresponding selective liquid medium. After appropriate dilution, cultures were plated onto uracil-dropout medium to determine the number of Ura⁺ colonies relative to the total number of cells. At least six independent cultures were analyzed for each strain or condition, using two or more independent experiments. Total viable cell numbers were determined by serial dilution and plating onto nonselective YEPD medium from four representative independent cultures, and the mean across these four cultures was applied as a fixed parameter for all parallel cultures. Ura⁺ colony formation rates and 95% confidence intervals (CIs) were calculated using the Ma-Sandri-Sarkar (MSS) maximum likelihood method implemented in the *rSalvador* package in R (Sarkar et al. 1992; Zheng 2017). For pairwise comparisons, non-overlapping 95% CIs were used as a conservative criterion for statistical significance (*p* < 0.05, denoted by asterisks in the figures). When the 95% CIs overlapped, statistical significance was evaluated using the likelihood ratio test (LRT) implemented in the *rSalvador* package, and the corresponding *p*-values are reported in the figures. Raw Ura⁺ colony counts, total cell numbers, and the culture volumes plated on uracil-dropout medium are provided in Supplementary Files 1 and 2. Graphs were plotted by Microsoft Copilot based on the calculated colony formation rates and corresponding 95% CIs.

### Cell viability assay after HO-mediated DSB induction

Cells carrying the *ADE1*-marked GAL-HO plasmid were precultured in adenine– and histidine-dropout medium containing sucrose (Tamai et al. 2024). For the mock-treatment control, cells were plated directly on nonselective YEPD medium. For HO induction, cells were transferred to medium containing 2% galactose and incubated at 30°C for 6 h before plating on nonselective YEPD medium. Following overnight incubation at 25°C, cell viability was assessed by microscopic examination in three independent experiments. Colonies containing 10 or more cell bodies were scored as viable (Weinert and Hartwell 1990). Relative viability (%) was calculated by dividing the viability at 6 h after galactose induction by the viability at 0 h. Graph was generated by Microsoft Copilot. Raw data are provided in Supplementary File 3.

### Sequence analysis of X-core recombination products

Genomic DNA was prepared by phenol-chloroform extraction following mechanical disruption with glass beads. The DNA was subjected to terminal deoxynucleotidyl transferase (TdT)-mediated 3′ dA tailing in a 50 μL reaction containing 1× TdT buffer, 2.5 mM CoCl₂, 0.2 mM dATP, and TdT (New England Biolabs). The reaction was incubated at 37°C for 1 h, followed by heat inactivation at 70°C for 10 min.

The dA-tailed DNA was annealed to a poly(T) primer (4047) at 55°C and subsequently amplified by PCR using primers 3865 and 4078 with a 4-min extension. Nested PCR was then performed using three different primer pairs (3863/4052, 3863/4079, and 4077/4079), and each reaction was subjected to sequencing analysis independently. Primers 3863 and 4077 anneal within the *K. lactis URA3* gene, whereas primers 4052 and 4079 anneal to the 5′ region of the poly(T) primer. Gel-purified amplicons (∼2 kb) were subjected to sequencing using a platform from Oxford Nanopore Technologies. Sequencing was performed by Genewiz (NJ, USA). All three nested PCR reactions generated reads containing recombination junctions, although the 4077/4079 primer pair yielded the highest efficiency. Only sequencing reads containing *URA3* sequences and at least 40 bp of flanking *S. cerevisiae* genome sequence beyond the original X-core were analyzed to identify recombination junctions. Sequence analysis was performed using the S288C reference genome.

### Analysis of spontaneous *URA3* recombination products in *Nura-0* cells

Genomic DNA was prepared from 20 independent Ura⁺ clones derived from *Nura-0* cells. Transfer of *Cra3* sequences to the recipient *Nura* chromosome was analyzed by PCR using the primer pair (C7-F/C5-R), and the resulting PCR products were sequenced by Oxford Nanopore or Sanger sequencing. Retention of the *Cra3* cassette was examined separately by PCR using the primer pair (H5-F/U-R).

### Southern blot analysis of telomeres

Genomic DNA was digested with XhoI, separated by agarose gel electrophoresis, and transferred to a nylon membrane (Millipore). The membrane was hybridized with a DNA probe containing Y′ element and telomeric sequences (Ogi et al. 2015). The probe was labeled with digoxigenin-dUTP (Roche), and hybridization signals were detected using a horseradish peroxidase (HRP)-conjugated anti-DIG antibody (Roche) (Ogi et al. 2015).

## Results

### Spontaneous homologous recombination occurs at elevated rates near chromosome ends

To examine how genomic location relative to chromosome ends affects spontaneous homologous recombination, we developed a genetic assay in *S. cerevisiae* using a split *URA3* reporter. An N-terminal *URA3* fragment (*Nura*) was positioned either immediately adjacent to a *de novo* telomere (*Nura-0*) or 15 kb from the chromosome VII-L end (*Nura-15*) (Fig. 1a). A C-terminal *URA3* fragment (*Cra3*), sharing 394 bp of sequence overlap with *Nura*, was integrated 15 kb from the chromosome V-R end (Goto et al. 2015) (Fig. 1a and 1b). Recombination between the two fragments restores a functional *URA3* gene (Goto et al. 2015), allowing spontaneous homologous recombination outcomes to be quantified by the appearance of Ura⁺ colonies (Fig. 1b). Because either the *Nura* or *Cra3* fragment can serve as the recipient during recombination, the assay detects events that restore a functional *URA3* gene, irrespective of which fragment sustains a DNA end that is processed for recombination. Ura⁺ colonies were detected in both strains, with a rate approximately 40-fold higher in *Nura-0* cells than in *Nura-15* cells (Fig. 1c). Formation of Ura⁺ colonies required *RAD52,* confirming that reporter restoration results from homologous recombination (Krogh and Symington 2004). These results indicate that spontaneous homologous recombination occurs at elevated rates when one reporter fragment is positioned adjacent to a chromosome end. We therefore used this assay to investigate the underlying mechanisms.

**Figure 1.**
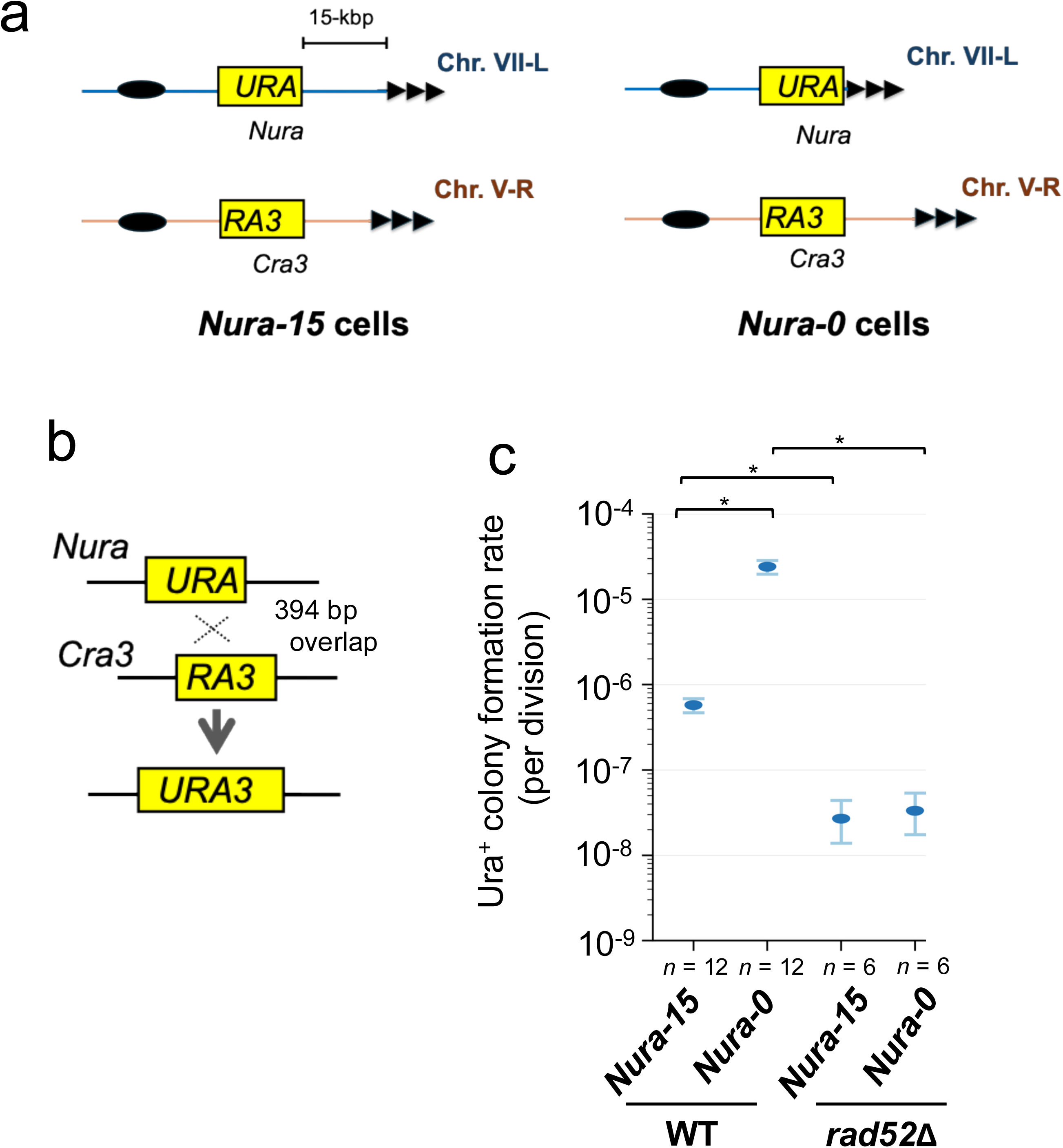
Spontaneous homologous recombination increases near chromosome ends. **a.** Schematic of the *URA3* recombination reporter system. The N-terminal fragment of *URA3* (*Nura*) was inserted at the *ADH4* locus on chromosome VII-L, 15 kb from the telomere, to generate *Nura-15* cells (left). A telomere was generated adjacent to *Nura* to generate *Nura-0* cells (right). Both *Nura-0* and *Nura-15* cells also carry the C-terminal fragment of *URA3* (*Cra3*), inserted at the *YER186* locus on chromosome V-R. No essential genes are located between the insertion sites and chromosome ends. Ovals indicate centromeres. **b. Restoration of functional *URA3* through spontaneous homologous recombination.** Recombination between the *Nura* and *Cra3* fragments, which share 394 bp of overlapping sequence, restores a functional *URA3* gene. **c. Ura**⁺ **colony formation rates in *Nura-0* and *Nura-15* cells in the presence or absence of the *rad52***Δ **mutation.** Data are presented as rates with 95% confidence intervals (CIs). Statistical significance (*, *p* < 0.05) was determined based on non-overlapping 95% CIs. *n* indicates the number of independent cultures.

### Alterations in telomere maintenance affect recombination near chromosome ends

Because spontaneous homologous recombination occurred at elevated rates near chromosome ends, we next investigated whether perturbations in telomere maintenance influence recombination at these sites.

We first examined *rif1*Δ *rif2*Δ cells, which exhibit elongated telomeres (Wotton and Shore 1997; Teixeira et al. 2004; Wellinger and Zakian 2012). Ura⁺ recombination in *Nura-0 rif1*Δ *rif2*Δ cells was reduced relative to that in *Nura-0* cells (Fig. 2a). We further examined *tel1*Δ cells, which exhibit shortened telomeres (Greenwell et al. 1995; Wellinger and Zakian 2012). In contrast, Ura⁺ recombination in *Nura-0 tel1*Δ cells was increased compared with that in *Nura-0* cells (Fig. 2b). Neither mutation significantly affected recombination in *Nura-15* cells (Fig. 2a and 2b). These results are consistent with the idea that alterations in telomere maintenance preferentially affect recombination near chromosome ends.

**Figure 2.**
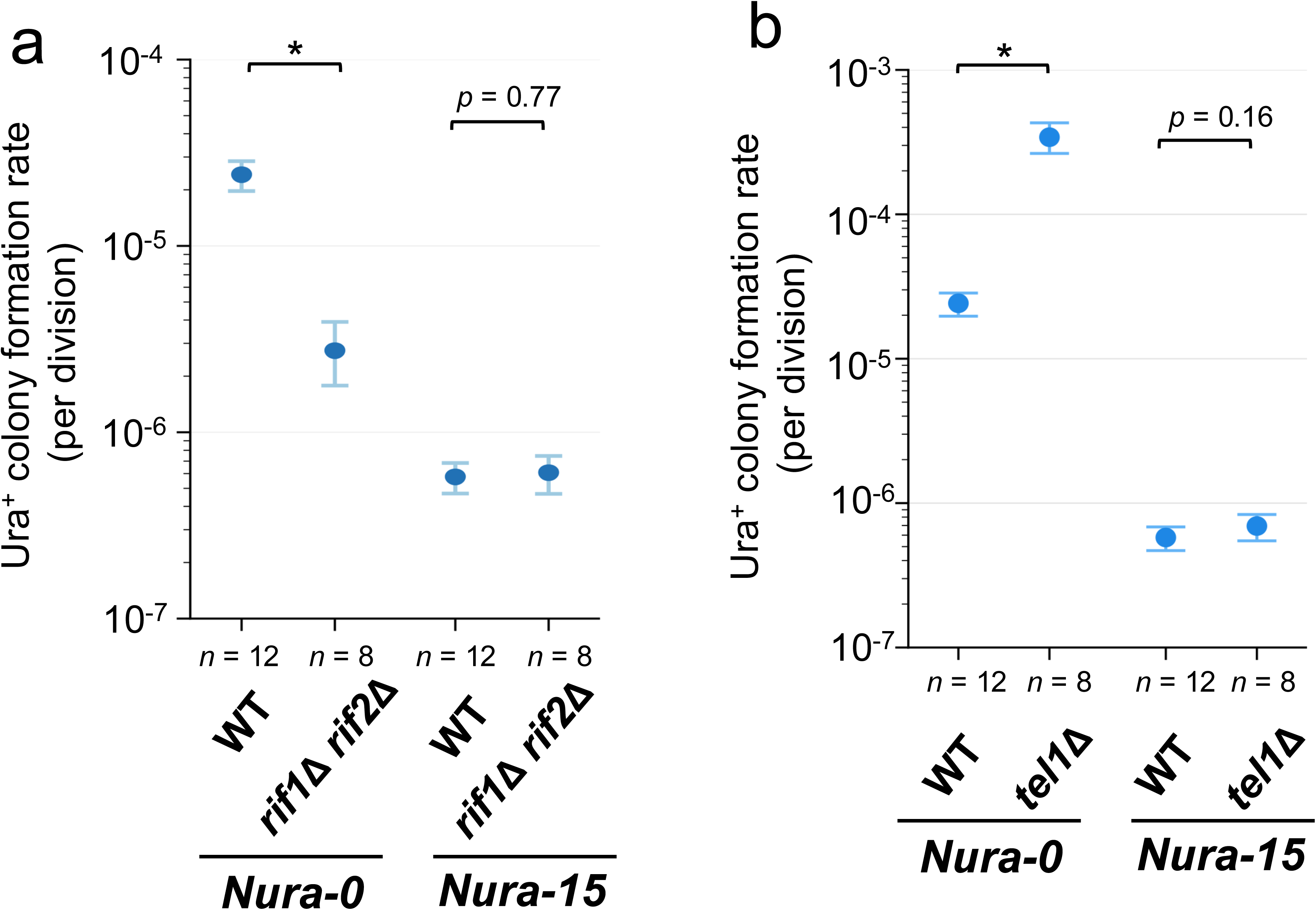
Impaired telomere maintenance alters spontaneous recombination near chromosome ends. **a**. Effects of the *rif1*Δ *rif2*Δ mutations on Ura⁺ colony formation rates in *Nura-0* and *Nura-15* cells. Ura⁺ colony formation rates and 95% confidence intervals (CIs) are shown. Statistical significance (*, *p* < 0.05) was established by non-overlapping 95% CIs; exact *p*-values from the likelihood ratio test (LRT) are shown for comparisons with overlapping 95% CIs. *n* denotes the number of parallel cultures. The difference between *Nura-15* and *Nura-15 rif1*Δ *rif2*Δ cells was not statistically significant (*p* = 0.77). **b.** Effects of the *tel1*Δ mutation on Ura⁺ colony formation rates in *Nura-0* and *Nura-15* cells. Ura⁺ colony formation rates and 95% confidence intervals (CIs) were determined as described in A. The difference between *Nura-15* and *Nura-15 tel1*Δ cells was not statistically significant (*p* = 0.16).

### Forced telomerase recruitment reduces recombination near chromosome ends

Rif1 and Rif2 negatively regulate telomerase access to chromosome ends, whereas Tel1 promotes telomerase recruitment. However, these proteins also have functions other than regulating telomerase recruitment. Specifically, Rif1 regulates the replication timing of telomeres (Shubin and Greider 2020; Theulot et al. 2025; Roy et al. 2026), Rif2 protects DNA ends from the DNA repair machinery (Khayat et al. 2021; Marsella et al. 2021; Roisné-Hamelin et al. 2021; Rosas Bringas et al. 2022), and Tel1 mediates DNA damage checkpoint responses (Morrow et al. 1995; Sanchez et al. 1996). Thus, the effects of *rif1*Δ *rif2*Δ and *tel1*Δ mutations on recombination may not be attributable solely to alterations in telomere maintenance. To directly assess the contribution of telomerase-mediated telomere maintenance to recombination near chromosome ends, we used complementary genetic strategies to manipulate telomerase recruitment.

In *S. cerevisiae*, the telomerase core complex consists of the catalytic subunit Est2 and the regulatory subunits Est1 and Est3 (Wellinger and Zakian 2012; Hu et al. 2026). Recruitment of telomerase to chromosome ends largely depends on the interaction between the telomere-binding protein Cdc13 and Est1, whereas Est2 provides the catalytic activity (Evans and Lundblad 1999; Wellinger and Zakian 2012; Hu et al. 2026). Consistent with these roles, fusion of *CDC13* to *EST1* or *EST2* promotes constitutive telomerase recruitment to chromosome ends and stimulates telomere elongation (Fig. 3a and Supplementary Figs. 2 and 3) (Evans and Lundblad 1999).

**Figure 3.**
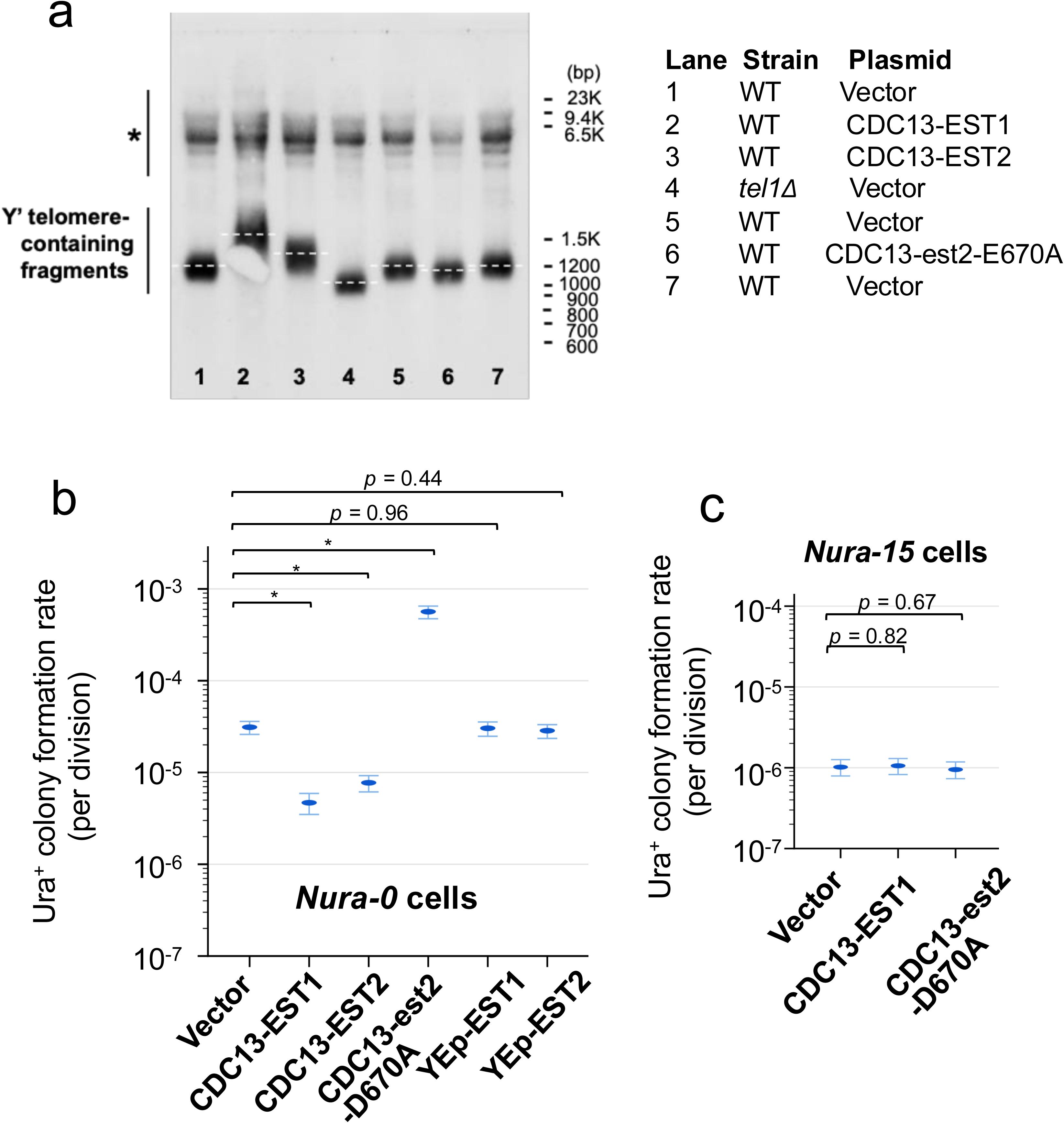
Enhanced telomerase recruitment suppresses homologous recombination near chromosome ends. **a.** Effect of forced telomerase recruitment on telomere length. Genomic DNA was prepared from cells carrying the YCp vector, YCp-CDC13-EST1, YCp-CDC13-EST2, or YCp-CDC13-est2-D670A, as well as from *tel1*Δ mutant cells carrying the YCp vector. DNA was digested with XhoI, separated by gel electrophoresis, transferred to a membrane, and hybridized with a Y’ telomere-specific probe. Dotted lines indicate the approximate average size of Y’ terminal restriction fragments in each strain. The asterisk indicates terminal restriction fragments from other telomeres. **b.** Effect of forced telomerase recruitment on Ura⁺ colony formation rates in *Nura-0* cells. Cells were transformed with the YCp vector, YCp-CDC13-EST1, YCp-CDC13-EST2, YCp-CDC13-est2-D670A, YEp-EST1, or YEp-EST2. YCp plasmids contain a centromere sequence and are maintained at single copy, whereas YEp plasmids are maintained at high copy number. All plasmids carry the *LEU2* marker. YCp-CDC13-est2-D670A expresses a catalytically inactive form of Est2. Transformed cells were grown in selective medium, and Ura⁺ colony formation rates were determined from eight independent cultures *(n* = 8). Statistical significance was assessed as described in Fig. 2. **c.** Effect of forced telomerase recruitment on Ura⁺ colony formation in *Nura-15* cells. Cells were transformed with the YCp vector, YCp-CDC13-EST1, or YCp-CDC13-est2-D670A. Ura⁺ colony formation rates were determined from eight independent cultures (*n* = 8), and statistical significance was assessed as described in Fig. 2.

To examine whether enhanced telomerase recruitment affects recombination near chromosome ends, we tested the *CDC13-EST1* and *CDC13-EST2* fusion constructs in *Nura-0* cells. Both *CDC13* fusion constructs reduced Ura⁺ recombination, with *CDC13-EST1* showing a stronger effect (Fig. 3b). In contrast, expression of *EST1* or *EST2* from high-copy vectors had little effect (Fig. 3b).

We next examined the effect of impairing telomerase catalytic activity while maintaining its association with chromosome ends. Expression of the catalytically inactive CDC13-est2-D670A fusion, which is recruited to telomeres but cannot elongate them (Evans and Lundblad 1999), increased Ura⁺ colony formation in *Nura-0* cells (Fig. 3b). Thus, recruitment of a telomerase complex lacking catalytic activity does not suppress recombination near chromosome ends but instead increases it. Previously, this fusion was shown to maintain telomere length at wild-type levels in a *cdc13*Δ *EST2* strain (Evans and Lundblad 1999). Consistent with this finding, telomeres in cells expressing CDC13-est2-D670A were not markedly shortened relative to those in *tel1*Δ cells, which served as a reference for short telomeres (Fig. 3a and Supplementary Figs. 2 and 3). Nevertheless, telomeres in cells expressing CDC13-est2-D670A were slightly shorter than those in vector-control cells (Fig. 3a). One possible explanation for the modest telomere shortening is that the catalytically inactive Cdc13-est2-D670A fusion, potentially in association with Est1 and Est3, competes with endogenous functional telomerase for access to chromosome ends.

Neither *CDC13-EST1* nor *CDC13-est2-D670A* significantly affected recombination in *Nura-15* cells (Fig. 3c), suggesting that the effects of manipulating telomerase activity are more pronounced for spontaneous recombination near chromosome ends. Together, these results indicate that telomere maintenance influences spontaneous recombination near chromosome ends. However, our experiments cannot distinguish whether this effect reflects differences in telomerase activity, telomere length, or both.

### Genetic requirements of spontaneous recombination near chromosome ends

To further characterize recombination events near chromosome ends, we examined the structural features of independent Ura⁺ recombinants from *Nura-0* cells. Because defects in telomere maintenance can generate one-ended DNA breaks repaired by break-induced replication (BIR) (Kockler et al. 2021; Liu and Malkova 2022), we investigated whether the observed recombination events arose through a BIR-like mechanism (Fig. 4a). We analyzed 20 independent Ura⁺ clones by PCR and subsequent DNA sequencing. All 20 clones contained a fusion between *Cra3* on chromosome V and *Nura* on chromosome VII, thereby restoring a functional *URA3* gene (Fig. 4b, Supplementary Fig. 4, and Supplementary File 4). In addition, PCR analysis of all 20 clones yielded DNA fragments of the same size as the intact *Cra3* cassette on chromosome V (Fig. 4c and Supplementary Fig. 5), suggesting that the original cassette was retained. Thus, genetic information was transferred from the donor to the recipient chromosome without detectable reciprocal transfer, supporting a BIR-like mechanism for recombination near chromosome ends.

**Figure 4.**
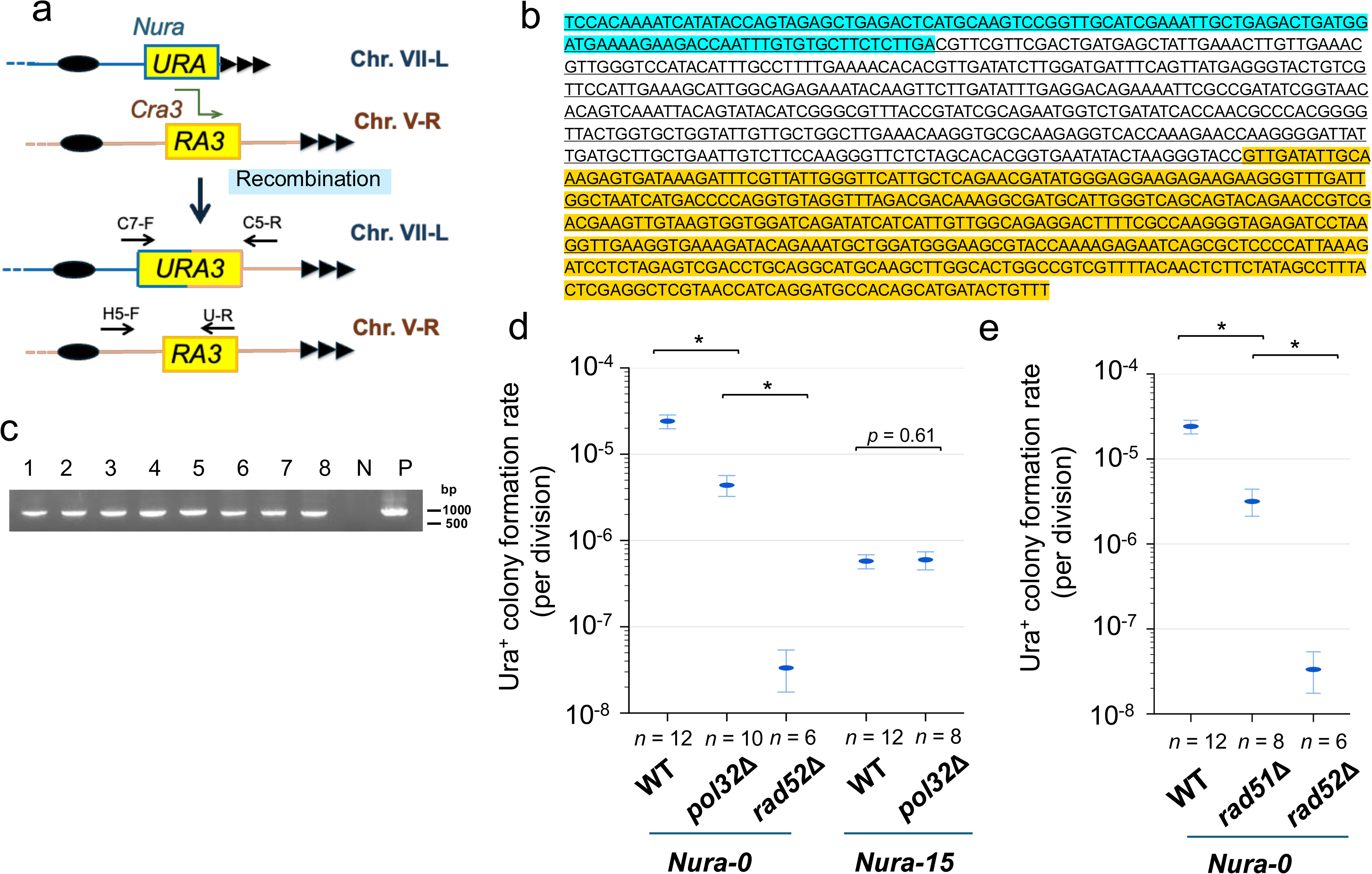
Possible involvement of break-induced replication in *URA3* recombination in *Nura-0* cells. **a.** Recombination between *Nura* and *Cra3* generates a recombination product while retaining the original *Cra3* fragment. Schematic representation of the recombination event between *Nura* on chromosome VII-L (highlighted in light blue) and *Cra3* on chromosome V-R (highlighted in orange). Recombination between *Nura* and *Cra3* was examined by PCR using primer pair (C7-F/C5-R) followed by sequence analysis. Retention of the original *Cra3* fragment was examined by PCR using primer pair (H5-F/U-R). **b.** Representative sequence of a recombination product consistent with a BIR-like outcome. A PCR product amplified using primers C7-F and C5-R was analyzed by Oxford Nanopore sequencing. The sequence contains chromosome VII– and chromosome V-specific sequences (highlighted in light blue and orange, respectively), the *K. lactis URA3* coding sequence (underlined), and an unhighlighted region corresponding to the 394-bp overlapping sequence between *Nura* and *Cra3* that serves as the homologous recombination substrate. Data for all 20 clones are shown in Supplementary File 4. **c.** PCR analysis of *Cra3* retention. Genomic DNA from the 20 clones was analyzed by PCR using primers H5-F and U-R to assess retention of the original *Cra3* construct. Data for eight representative clones are shown (all 20 clones are shown in Supplementary Fig. 5). The expected PCR product was 980 bp. PCR amplification of the *ura3-*Δ*N-Hph* cassette served as a positive control (P), and strain YH1789, which lacks the *Cra3* construct, served as a negative control (N). **d.** Effect of the *pol32*Δ mutation on Ura⁺ colony formation rates in *Nura-0* and *Nura-15* cells. Ura⁺ colony formation rates and statistical significance were determined as described in Fig. 2. **e.** Effect of the *rad51*Δ mutation on Ura⁺ colony formation rates in *Nura-0* cells. Ura⁺ colony formation rates and statistical significance were determined as described in Fig. 2.

We next examined the genetic requirements for spontaneous recombination in *Nura-0* and *Nura-15* cells. *POL32* encodes an accessory subunit of DNA polymerase δ that contributes to BIR but is not strictly required for this process (Lydeard et al. 2007; Liu et al. 2021). Deletion of *POL32* reduced the Ura⁺ recombination rate approximately 6-fold in *Nura-0* cells but had no significant effect in *Nura-15* cells, consistent with a contribution of BIR to recombination near chromosome ends (Fig. 4d).

Because BIR can proceed through both Rad51-dependent and Rad51-independent pathways (Kockler et al. 2021; Liu and Malkova 2022), we also examined the effect of the *rad51*Δ mutation on spontaneous recombination in *Nura-0* cells. Deletion of *RAD51* reduced the recombination rate approximately 10-fold but did not reduce it to the level observed in *rad52*Δ cells (Fig. 4e). Thus, spontaneous recombination in *Nura-0* cells involves both Rad51-dependent and Rad51-independent mechanisms, as observed in BIR.

### Elevated temperature increases spontaneous recombination near chromosome ends

Environmental conditions can influence genome stability and the generation of genetic variation (Galhardo et al. 2007). In *S. cerevisiae*, elevated temperature affects telomere homeostasis, with growth at 36-37°C resulting in telomere shortening, whereas lower temperatures can promote modest telomere elongation (Paschini et al. 2012; Romano et al. 2013; Millet et al. 2015). These observations prompted us to investigate whether temperature influences spontaneous recombination near chromosome ends. We examined spontaneous Ura⁺ recombination in *Nura-0* cells grown at different temperatures (Fig. 5a). Growth at 37°C increased the recombination rate approximately 10-fold relative to growth at 30°C, reaching a high spontaneous rate of 3-4 x 10⁻^4^ events per cell division (non-overlapping 95% CIs). In contrast, growth at 23°C resulted in a small but statistically significant 28% reduction in the recombination rate relative to growth at 30°C (1.75 × 10⁻ vs. 2.42 × 10⁻, *p* = 0.026). By comparison, *Nura-15* cells showed no significant differences in recombination rates among the temperatures tested (Fig. 5a). These results indicate that elevated temperature preferentially enhances spontaneous recombination in *Nura-0* cells, with little effect on recombination rates in *Nura-15* cells.

**Figure 5.**
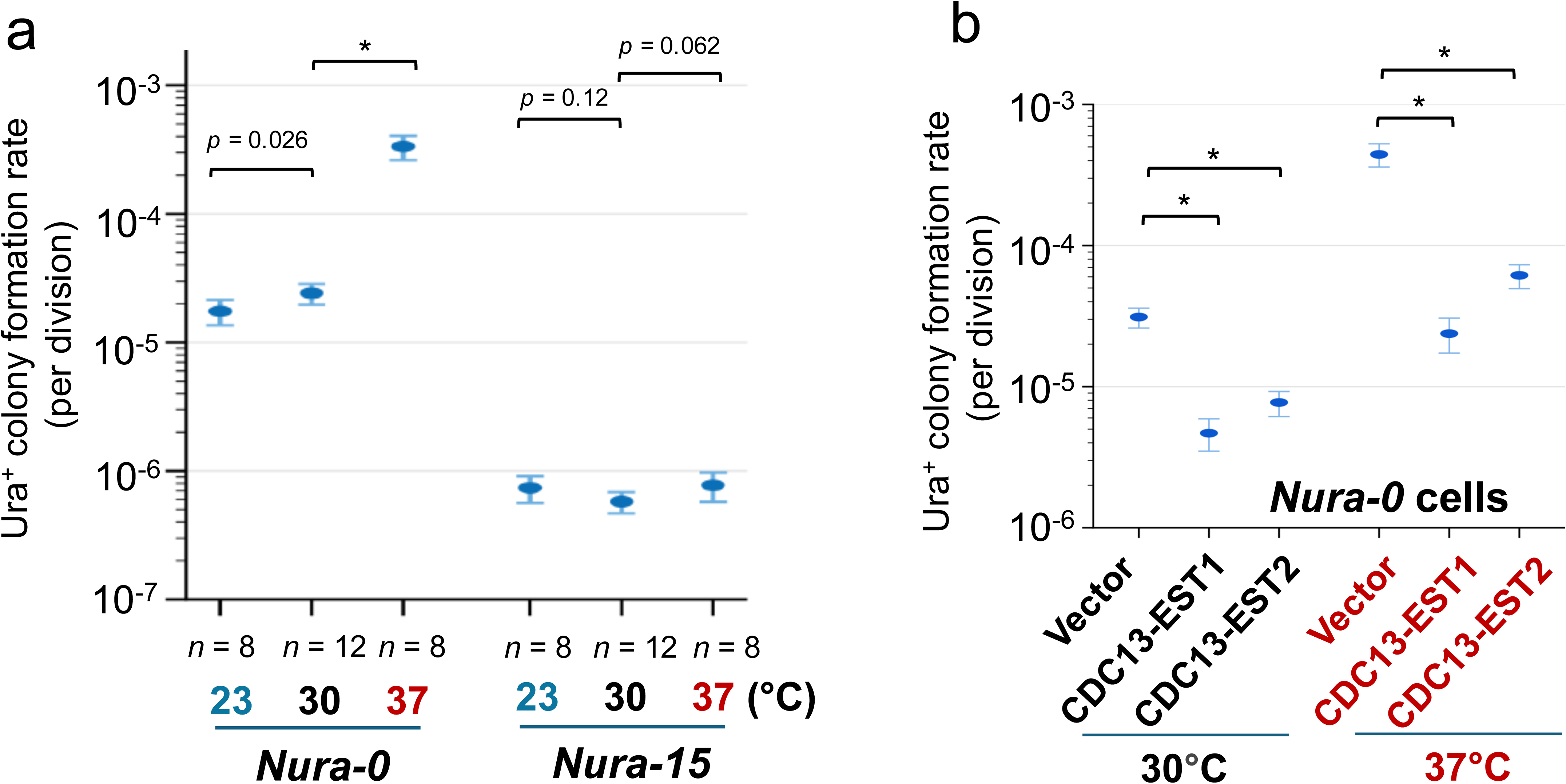
Elevated temperature increases recombination near chromosome ends through a telomerase-regulated mechanism. **a.**Effect of growth temperature on Ura⁺ colony formation rates in *Nura-0* and *Nura-15* cells. Cells were cultured at the indicated temperatures, and Ura⁺ colony formation rates and statistical significance were determined as described in Fig. 2. **b.** Effect of forced telomerase recruitment on Ura⁺ colony formation rates in *Nura-0* cells at elevated temperature. Cells carrying the YCp vector, YCp-CDC13-EST1, or YCp-CDC13-EST2 were cultured at 30°C or 37°C, and Ura⁺ colony formation rates and statistical significance were determined from eight independent cultures (*n* = 8) as described in Fig. 2.

To test whether impaired telomere maintenance underlies this temperature-dependent increase in recombination, we expressed either *CDC13-EST1* or *CDC13-EST2* to force telomerase recruitment to chromosome ends. Both fusion constructs suppressed the elevated recombination rate in *Nura-0* cells at 37°C (Fig. 5b).

Together, these results suggest that limitations in telomere maintenance at elevated temperatures may contribute to increased spontaneous recombination near chromosome ends, and that enhancing telomerase recruitment can suppress this increase.

### Subtelomeric X-core elements serve as templates for homologous recombination

The above findings indicate that chromosome ends are susceptible to recombination even in telomerase-proficient cells. Such events could generate rearrangements involving more internal chromosomal regions. Alternatively, subtelomeric sequences may serve as templates for recombination between different chromosome ends.

Subtelomeric regions in budding yeast contain two classes of repetitive DNA elements: X-elements and Y′ elements. Nearly all subtelomeres contain X-elements located adjacent to telomeres, whereas Y′ elements are present at only a subset of chromosome ends (Louis et al. 1994; Yue et al. 2017) (Fig. 6a). Y′ elements can undergo mitotic recombination with homologous Y′ elements at other chromosome ends (Louis and Haber 1990a; Louis and Haber 1990b), demonstrating that subtelomeric repeats can serve as substrates for recombination between chromosome ends.

**Figure 6.**
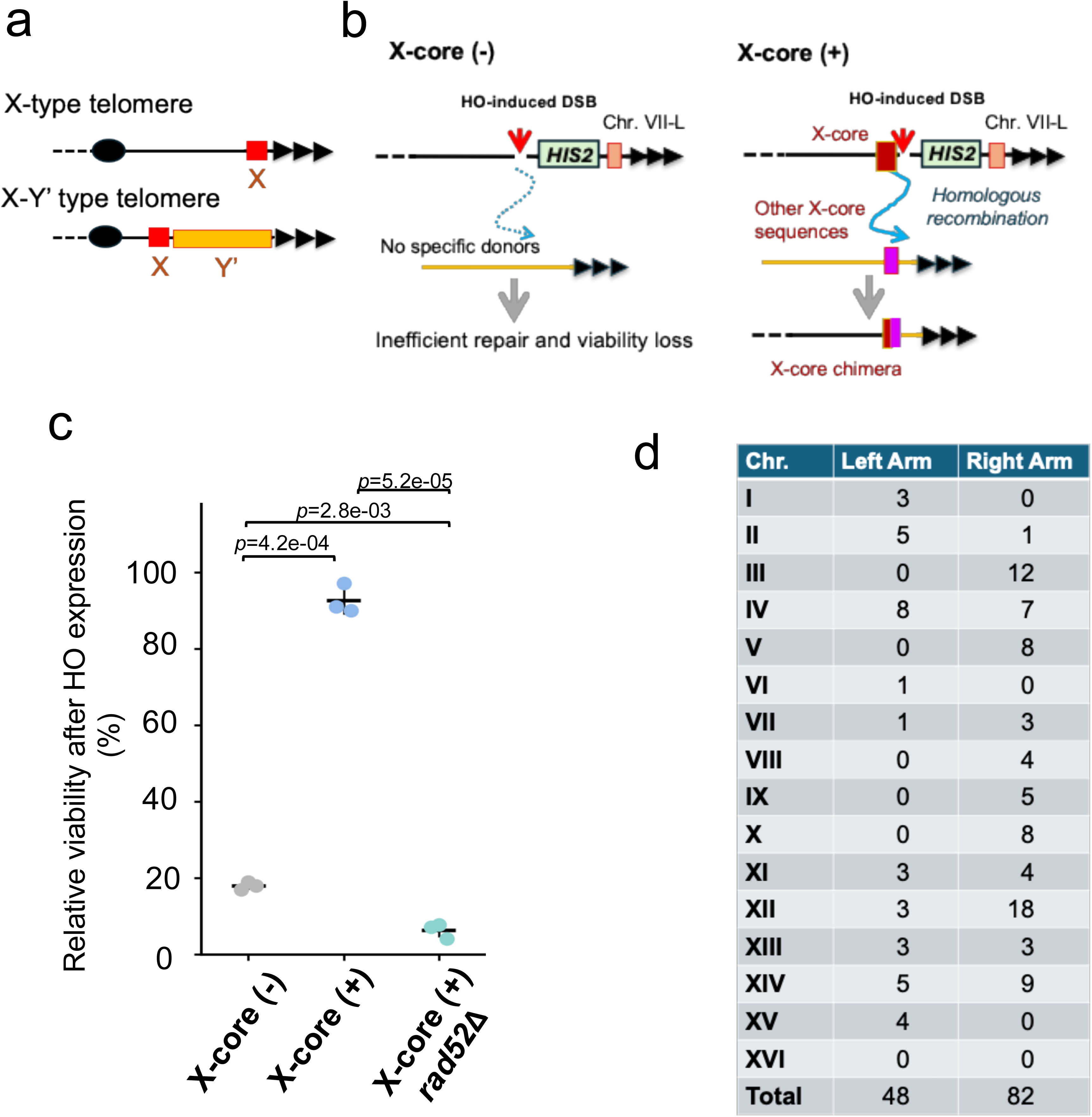
X-core sequences serve as donor templates for homologous recombination. **a.** Schematic of *S. cerevisiae* subtelomeric architectures. Top: X-type telomeres containing the X-element (X in figure) with the conserved X-core sequence (∼450 bp, red square) near the terminal telomeric repeats (black arrowheads). Bottom: X-Y′-type telomeres containing a Y′-element (Y′ in figure; ∼5.2-6.7 kb, yellow rectangle) positioned distal to the X-element. Black ovals denote centromeres. Schematics are not drawn to scale. **b.** Schematic of the experimental procedure using the X-core (+) and X-core (−) cassettes at chromosome VII-L. A 400-bp X-core sequence (X) derived from chromosome XII-R was inserted adjacent to an HO endonuclease cleavage site at the *ADH4* locus, while the native X-core sequence in the subtelomeric region of chromosome VII-L was retained. In X-core (+) cells, HO induction generates a DSB that can be repaired through recombination between the inserted and native X-core sequences, potentially generating chimeric X-core sequences and preserving cell viability. In contrast, X-core (−) cells lack the inserted X-core sequence and exhibit reduced viability following HO induction. **c.** Effect of the X-core sequence on cell survival following HO-induced DSB formation. Cell viability was assessed by microscopic examination following galactose-induced HO expression. Data are presented as means ± standard deviations from three independent experiments. X-core (-), 18.0 ± 1.0%; X-core (+), 92.7 ± 3.8%; X-core (+) *rad52*Δ, 6.4 ± 2.0%. Statistical significance was determined using two-tailed paired Student’s *t*-tests. **d.** Usage of X-core sequences as donor templates following DSB induction at the X-core-HO cassette. Recombination products were analyzed by Nanopore sequencing and compared with the *S. cerevisiae* S288C reference genome to identify donor template usage. The numbers of sequences matching X-core elements on the left and right chromosome arms are shown.

X-elements contain a conserved X-core sequence, which exhibits varying degrees of sequence homology among chromosome ends (Louis et al. 1994; Louis 1995) (Fig. 6a). Given their widespread distribution and sequence conservation, X-core sequences could also provide substrates for recombination between chromosome ends. However, the extent to which they contribute to such recombination remains unclear (Marvin et al. 2009; Hu et al. 2024).

To determine whether subtelomeric X-core elements can serve as templates for homologous recombination, we used an HO endonuclease-based system to generate a site-specific double-strand break adjacent to an inserted X-core sequence, without providing an additional donor template (Fig. 6b). Survival following HO-induced cleavage was low in the absence of the X-core insertion but increased markedly upon its insertion, in a *RAD52*-dependent manner (Fig. 6c). These results are consistent with repair through homologous recombination involving X-core sequences. Oxford Nanopore sequencing of the repair products identified recombination events involving subtelomeric X-core sequences, with all validated junctions corresponding to X-core-mediated fusions (Fig. 6d and Supplementary File 5). Although the X-core sequence identical to that used in the construct was the predominant donor, other X-core sequences were also frequently utilized (Fig. 6d). These findings show that X-core elements can serve as homologous templates for recombination despite their sequence divergence.

### X-core elements suppress spontaneous recombination near chromosome ends

Because X-core elements can serve as recombination templates, their presence near chromosome ends could influence spontaneous recombination in *Nura-0* cells. To test this possibility, we compared recombination rates between strains containing or lacking an X-core element adjacent to the telomere. Specifically, we inserted an X-core sequence derived from chromosome XII-R next to the telomere in the *Nura-0* strain, generating *Nura-X-0*. As a control, we inserted a length-matched DNA fragment from the *MNT2* locus, which is absent from the *Nura-0* background, generating *Nura-M-0* (Fig. 7a).

**Figure 7.**
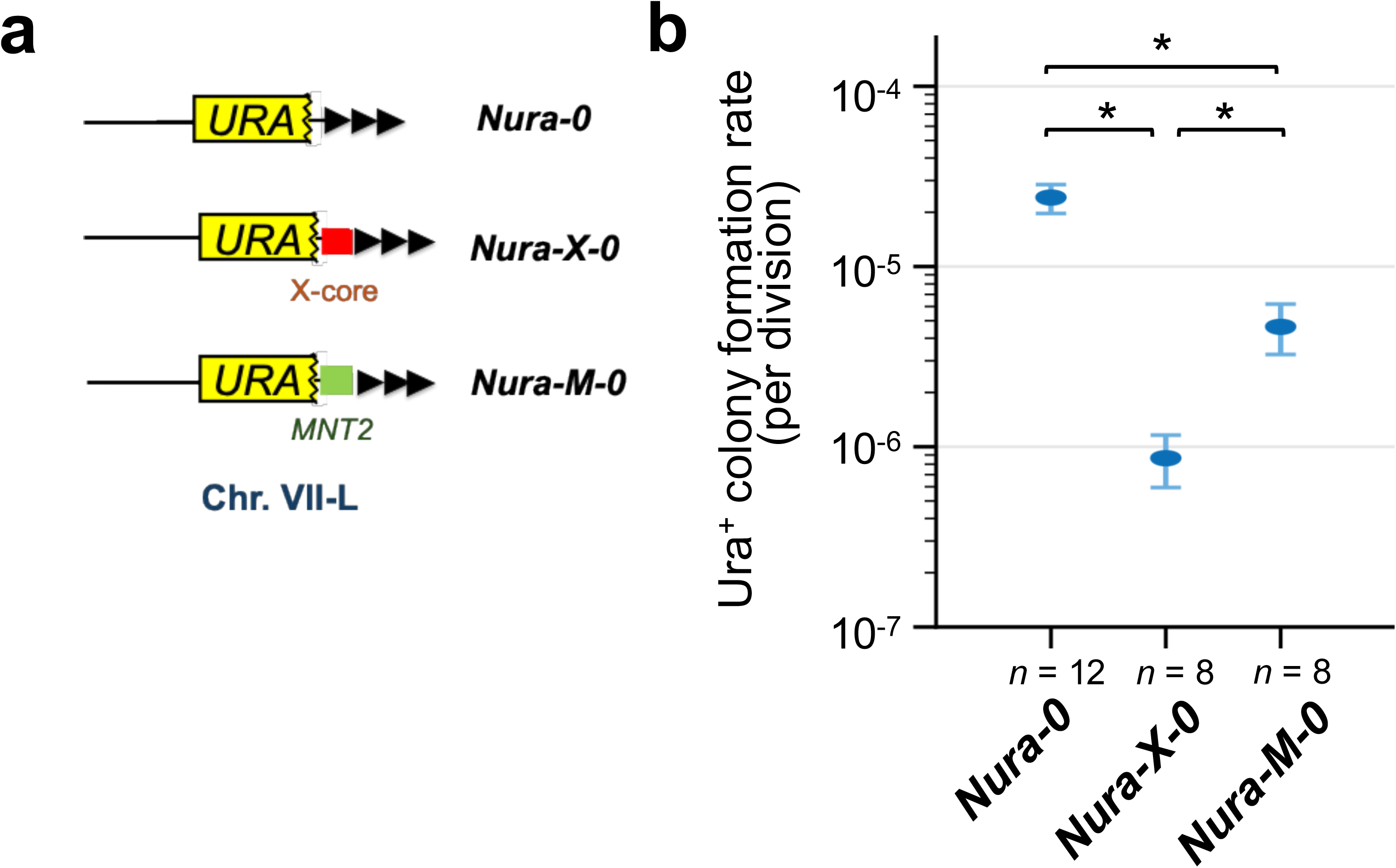
Effect of X-core insertion on recombination near chromosome ends. **a.** Schematic representation of *Nura* cassettes containing an X-core or control insertion on chromosome VII-L. A 400-bp X-core sequence (X) or a 400-bp *MNT2* fragment (M) was inserted between the *Nura* cassette and the telomere in *Nura-0* cells to generate *Nura-X-0* and *Nura-M-0*, respectively. **b.** Ura⁺ colony formation rates in *Nura-0*, *Nura-X-0*, and *Nura-M-0* cells. Ura⁺ colony formation rates and statistical significance were determined as described in Fig. 2.

Compared with *Nura-0* cells without an insertion (Ura⁺ colony formation rate, 2.42 ×10^-5^), insertion of the X-core sequence in *Nura-X-0* cells (8.66 ×10^-7^) reduced recombination approximately 28-fold. Insertion of the unrelated, length-matched *MNT2* control fragment in *Nura-M-0* cells (4.64 × 10^-6^) also reduced recombination, but by only approximately 5-fold. Because the 95% confidence intervals did not overlap among the three groups, recombination in *Nura-X-0* cells was significantly lower, by approximately 5-fold, than in *Nura-M-0* cells (Fig. 7b). These findings suggest that although increasing the distance from the telomere via a DNA insertion can reduce *URA3* recombination, the X-core sequence has a substantially stronger inhibitory effect. This observation is consistent with previous reports that X-core sequences suppress homologous recombination between telomeric and internal chromosomal sequences (Marvin et al. 2009). Together with our finding that X-core elements can serve as donor templates for recombination involving other X-core sequences (Fig. 6), these results suggest that X-core elements modulate recombination near chromosome ends.

## Discussion

In this study, we established a system to examine spontaneous homologous recombination near chromosome ends in *S. cerevisiae*. We found that recombination occurs at elevated rates near chromosome ends, even in telomerase-proficient cells, and is influenced by telomere maintenance. PCR and sequence analyses of independent recombination products identified features consistent with break-induced replication (BIR). Supporting this mechanism, genetic analyses further showed that recombination involves both Rad51-dependent and Rad51-independent pathways and is partially dependent on Pol32. Recombination also increased at elevated temperature, an effect suppressed by forced telomerase recruitment, further supporting a link between telomere maintenance and recombination near chromosome ends. Finally, we showed that subtelomeric X-core sequences suppress spontaneous recombination with internal loci while serving as alternative templates for recombination. Together, these findings suggest that intrinsic limitations in telomere maintenance make chromosome ends prone to homologous recombination, including BIR, while repetitive subtelomeric sequences shape the resulting recombination outcomes.

### Telomerase-mediated telomere maintenance is intrinsically limited even in wild-type cells

We found that spontaneous recombination occurs at higher rates near chromosome ends than at internal chromosomal loci and is governed by the efficiency of telomere maintenance. Evidence for this relationship comes from experiments using Cdc13-Est1 and Cdc13-Est2 fusion proteins. These fusion proteins bypass the normal telomerase recruitment mechanism by directly tethering Est1 or Est2 to the telomere-binding protein Cdc13. Notably, expression of either fusion reduced spontaneous recombination near chromosome ends, suggesting that even in telomerase-proficient cells, telomere maintenance does not completely protect chromosome ends from recombination.

Previous studies have shown that mild or transient telomere dysfunction, induced by mutations in telomere-binding proteins or telomerase components, increases rearrangements near chromosome ends (Mason and McEachern 2018; Berardi et al. 2026; Dudragne et al. 2026). Our findings complement and extend these observations by demonstrating that recombination near chromosome ends also arises under unperturbed growth conditions in telomerase-proficient cells.

Telomerase recruitment and activity at chromosome ends are essential for maintaining telomere length homeostasis (Wellinger and Zakian 2012). Consistent with this role, forced recruitment of Est1 or Est2 through the Cdc13 fusion proteins increases telomere length (Evans and Lundblad 1999) while concurrently suppressing spontaneous recombination. Because telomerase recruitment and telomere extension are tightly coupled, our experiments do not distinguish whether changes in recombination rates result from altered telomerase action at chromosome ends, changes in steady-state telomere length, or both.

In addition, changes in telomere length can modulate the telomere position effect (Ottaviani et al. 2008; Wellinger and Zakian 2012), potentially affecting genome stability through changes in heterochromatin organization and the transcriptional environment at chromosome ends. Further studies will be needed to dissect the individual and combined contributions of these interrelated factors to spontaneous recombination near chromosome ends.

### Break-induced replication contributes to spontaneous recombination near chromosome ends

Our molecular and genetic analyses suggest that spontaneous recombination near chromosome ends involves mechanisms with features characteristic of break-induced replication (BIR). These findings support a model in which chromosome ends become susceptible to recombination through one-ended DNA lesions arising under normal growth conditions, even in telomerase-proficient cells. *POL32* encodes a subunit of DNA polymerase δ that facilitates DNA synthesis during BIR (Lydeard et al. 2007; Liu et al. 2021). Deletion of *POL32* partially reduced recombination, consistent with a role of BIR-associated DNA synthesis in these events. However, the extent of Pol32 dependence may vary among individual recombination events, and its precise contribution to BIR remains incompletely understood (Liu et al. 2021).

Similarly, deletion of *RAD51* substantially reduced recombination but did not eliminate it, indicating contributions from both Rad51-dependent and Rad51-independent mechanisms. Both pathways can operate during BIR, although the molecular determinants governing their engagement remain poorly understood (Liu and Malkova 2022). Together, Rad51-dependent and Rad51-independent BIR have been implicated in telomerase-independent telomere maintenance (Wellinger and Zakian 2012; Dilley and Greenberg 2015; Sobinoff and Pickett 2017). The unique structural and molecular features of chromosome ends might create a permissive environment for both Rad51-dependent and Rad51-independent modes of BIR.

### Elevated temperatures may compromise telomere maintenance and promote recombination near chromosome ends

We found that elevated temperature increases recombination near chromosome ends, whereas forced recruitment of telomerase suppresses this increase. Given that elevated temperature has been associated with telomere shortening in *S. cerevisiae* (Paschini et al. 2012; Romano et al. 2013; Millet et al. 2015), these findings suggest that temperature-dependent changes in telomere maintenance may increase the susceptibility of chromosome ends to recombination.

A similar temperature-associated reduction in telomere length has been reported in the fission yeast *S. pombe* (Millet et al. 2015). Whether elevated temperature likewise promotes recombination near chromosome ends in fission yeast remains unknown. Determining whether these effects are conserved across species may provide insight into how environmental temperature influences telomere maintenance and genome stability.

The molecular basis of temperature-associated changes in telomere maintenance remains unclear. Previous studies have suggested that elevated temperature may affect telomerase function through the thermolability of telomerase components or improper engagement of the telomerase RNA template (Paschini et al. 2012; Romano et al. 2013; Millet et al. 2015). Although our experiments do not directly address this mechanism, our finding that forced recruitment of telomerase suppresses recombination at elevated temperature suggests that telomerase recruitment to chromosome ends may be sensitive to temperature.

### Chromosome-end-specific recombination and subtelomeric diversification

Spontaneous recombination occurs at higher rates near chromosome ends than at internal chromosomal loci, potentially reflecting the availability of homologous subtelomeric sequences as recombination templates. The *tel1*Δ mutation, which shortens telomeres, further increases recombination near chromosome ends without detectably affecting more internal loci, and expression of the *CDC13-est2-D670A* construct produces a similar effect. These observations align with previous findings that *tel1*Δ alone does not increase gross chromosomal rearrangements (Pennaneach and Kolodner 2004). Together, these findings suggest that intrinsic limitations in telomere maintenance render telomere-proximal regions especially prone to recombination.

The abundance of repetitive sequences in subtelomeric regions may promote recombination near chromosome ends by providing ectopic homologous templates. X-core elements are present at nearly all chromosome ends and are located directly adjacent to telomeric repeats at X-type telomeres (Louis 1995; Wellinger and Zakian 2012), raising the possibility that divergent X-core elements can serve as donor templates despite sequence differences among them. Consistent with this idea, our experiments with HO-mediated DSB induction demonstrate that endogenous X-core elements act as homologous donors when a break occurs adjacent to an X-core sequence. Together with our fluctuation assay results, these findings support a model in which X-core elements channel recombination toward other X-core sequences while suppressing spontaneous exchanges with more centromere-proximal regions. This inhibitory effect aligns with previous reports of recombination suppression by X-element sequences (Marvin et al. 2009). Thus, our results on X-core elements provide additional support for the model that recombination among subtelomeric repeats provides an alternative mechanism for chromosome-end maintenance while driving subtelomeric diversification (Mefford and Trask 2002).

In addition to facilitating recombination and diversification, subtelomeric sequences may participate in telomere length regulation. Telomere length varies among individual chromosome ends (Sholes et al. 2022; Garrido et al. 2026), and this variation correlates with specific subtelomeric features, including retrotransposons and Y′ elements (Garrido et al. 2026). The contribution of X-elements to this chromosome-specific regulation remains unclear (Garrido et al. 2026; Teplitz et al. 2026). Our recombination assay cannot determine whether X-core sequences also suppress recombination through mechanisms beyond serving as donor templates; this possibility merits further investigation.

In summary, intrinsic constraints on telomere maintenance appear to increase the susceptibility of chromosome ends to spontaneous recombination, even in telomerase-proficient cells. Subtelomeric recombination may promote sequence and structural diversification of chromosome ends while shaping where recombination events occur within subtelomeres. Together, these dynamics may remodel local subtelomeric sequences and organization yet preserve conserved features of overall chromosome-end architecture.

## Data and material availability

All data necessary to support the conclusions of this article, except for the raw sequencing data for X-core fusions, are presented in the article, figures, tables, and supplementary materials. Raw Oxford Nanopore sequencing data for X-core fusions have been deposited in the Sequence Read Archive (SRA) under accession number PRJNA1555137. Yeast strains and plasmids are available upon request.

## Acknowledgements

We thank Katherine Friedman, Victoria Lundblad, Raymond Wellinger for providing materials; Hiroyuki Araki and Neal Lue for stimulating discussions; and Michelle Cerqueira and Yukinori Hirano for technical assistance. Rita Hanry was supported by a Pathway to Scientist Undergraduate Research program supported by an NIH R25AI195289 grant and funds from the Rutgers New Jersey Medical School and Rutgers School of Arts and Sciences-Newark. This work was supported in part by NIH R01 CA148939 (KS) and an RBHS Bridge Grant (KS).

