## Supplemental tables 1 and 2 for "Intrinsic limitations of telomere maintenance promote subtelomeric recombination and diversification in *Saccharomyces cerevisiae*"

### Suppl. Table 1. List of oligonucleotides

| | |
|---:|:---|
| X001 (M13 reverse) | AGCGGATAACAATTTCACACAGGA |
| X002 (M13 forward) | CGCCAGGGTTTTCCCAGTCACGAC |
| 2182 | AAAGAATTCCAATTGGAGCAATGAACCCAATAACGAAATC |
| 2188 | CACACCCACACACCCACACCCACACCCACACACGTTGTAAAACGACGGCCAG |
| 3612 | ACAGAATTCTGATCGTAAACAATACACATATAC |
| 3863 | CCGTTGATATTGCAAAGAGTG |
| 3865 | TATCACCAACGCCCACGG |
| 3893 | AGAGAATTCAGTTAAATATGAAGGTA |
| 3894 | CAGTGCCTAGCAAACTCG |
| 3927 | CCCTCTAGAGTCAATATGTTTTTGTATTATTGTTG |
| 4047 | CAGTCTACACATATTCTCTGTTTTTTTTTTTTTTTTTTTTTTTTTTTTTTTTTTT |
| 4052 | CAGTCTACACATATTCTCTG |
| 4077 | GATAAAGATTTCGTTATTGG |
| 4078 | CAGTCTACACATATTCTC |
| 4079 | GTCTACACATATTCTCTGTT |
| U-R (4039) | CACGAATTCAATGGAACGACAGTACC |
| C7-F (2130) | AAAGGATCCATGTCCACAAAATCATATACCAGTAG |
| C5-R (2190) | CAGAGCATCTAACCAGTGTC |
| H5-F (X066) | ATTCCTTGCGGTC |

### Suppl. Table 2. List of strains

#### KSC3501 and derivatives

| | | |
|---|---|---|
| KSC3501 | *MATainc* | *ADH4::KanMX-ura3-ΔC (Nura-15) YER186::HphMX-ura3-ΔN (Cra3)* |
| KSC5095 | *MATainc* | *Nura-15 Cra3 rad52Δ::ura3* |
| KSC5247 | *MATainc* | *Nura-15 Cra3 tel1Δ::TRP1* |
| KSC5329 | *MATainc* | *Nura-15 Cra3 pol32Δ::LEU2* |
| KSC5331 | *MATainc* | *Nura-15 Cra3 rif1Δ::LEU2 rif2Δ::TRP1* |
| YH1789 | *MATainc* | *Nura-15* |

#### KSC4801 and derivatives

| | | |
|---|---|---|
| KSC4801 | *MATainc* | *ADH4::KanMX-ura3-ΔC-telomere (Nura-0) YER186::HphMX-ura3-ΔN (Cra3)* |
| KSC5002 | *MATainc* | *Nura-0 Cra3 rad52Δ::ura3* |
| KSC5122 | *MATainc* | *Nura-0 Cra3 rif1Δ::LEU2 rif2Δ::TRP1* |
| KSC5137 | *MATainc* | *Nura-0 Cra3 tel1Δ::TRP1* |
| KSC5246 | *MATainc* | *Nura-0 Cra3 pol32Δ::LEU2* |

#### Strains for X-core recombination

| | | |
|---|---|---|
| KSC4627 | *MATainc* | *ADH4::KanMX-ura3-ΔC-HOcs-HIS2* |
| KSC4902 | *MATainc* | *ADH4::KanMX-ura3-ΔC-Xcore-Hocs-HIS2* |
| KSC4973 | *MATainc* | *ADH4::KanMX-ura3-ΔC-Xcore-Hocs-HIS2 rad52Δ::URA3* |

#### Strains carrying insertions between *ura3-ΔC* and the telomere

| | | |
|---|---|---|
| KSC4706 | *MATainc* | *ADH4::KanMX-ura3-ΔC-X-core-telomere (Nura-X-0) Cra3* |
| KSC5233 | *MATainc* | *ADH4::KanMX-ura3-ΔC-MNT2-telomere (Nura-M-0) Cra3* |
