## supplemental figures for "Intrinsic limitations of telomere maintenance promote subtelomeric recombination and diversification in *Saccharomyces cerevisiae*"

**Supp. Fig. 1. Sequence of the X-core element inserted between the *K. lactis URA3* and telomeric sequences.** XbaI and EcoRI restriction sites are underlined.

TctagAGTCaatatgtttttgttattgttgAAGAATAGAATATTTTTATGTTTAGGTGATTTTAGTGGTGATT
TTTCTGTAATATTGGCATAAGTGTATTTAAATTGAGTGGTTAGTATATGGTGCAAAAGTAATATAA
CGTATGTATTAAGAGCATTTTTACAATATTCGAGGCCACTGAATGAGATATAGATATTAAAATG
TGGATAATCATGGGATTTATGGGTAAATGGCACAGAGTATAGACCGCTGAGGCAAGTGCC
GTGCATAATGATGTGAGTGCATTTGGCACTGATTTAGaGAGAGATGGGCCATGGAGTGGAG
TGGAATATGAGAGTAGGGTAAGTTGAGATGGTATATACTGTAGTATCCGTGTGCGTATGACAT
ATCAGTATACAAGTGAAGGTGAGTGTGGCAAGTGGTGGTGATGGTATAGAGTGATAGGGTAA
GTATATGTGTATTGTTTACGATCAgaattc

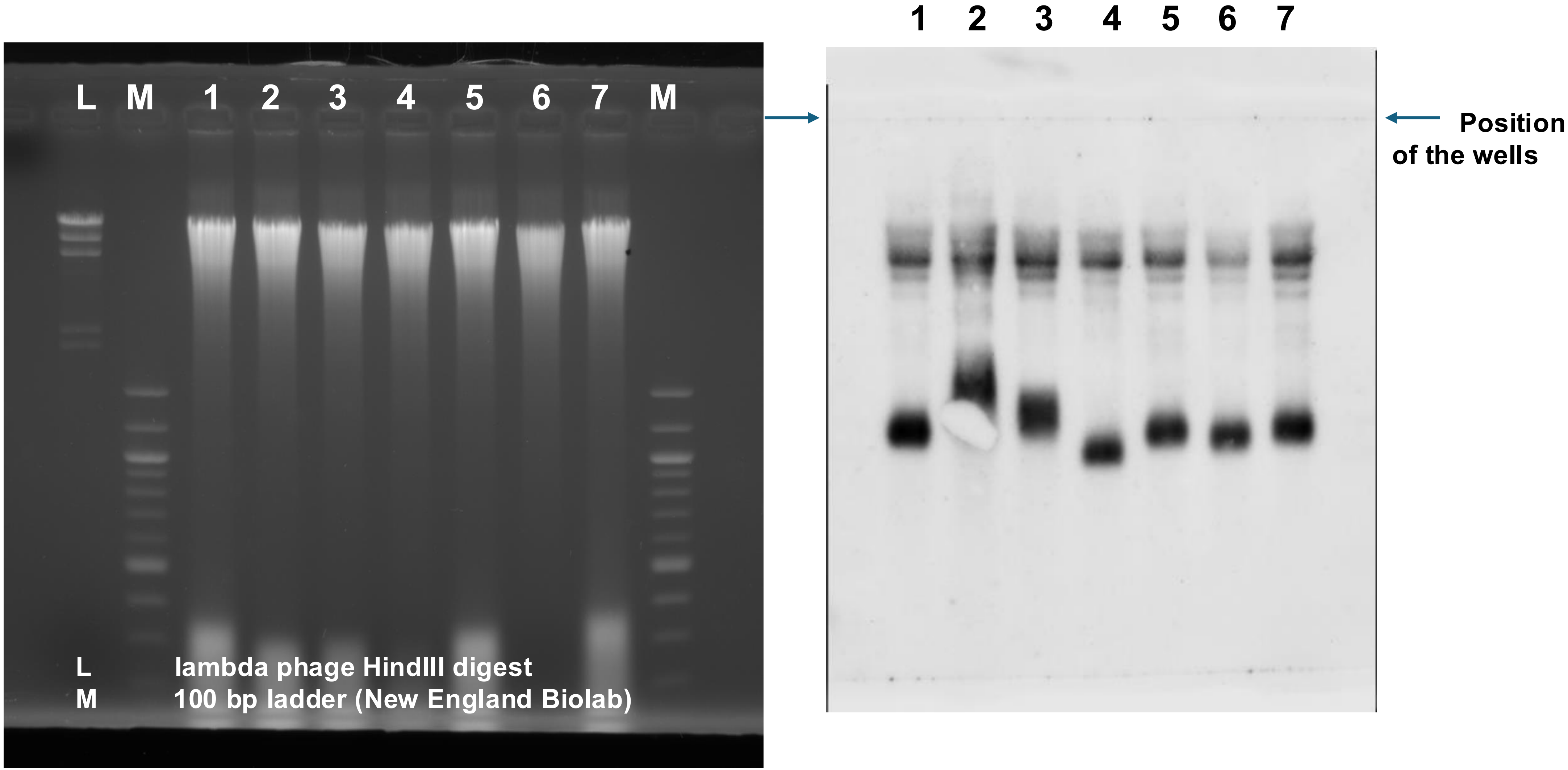


**Supplementary Figure 2. Gel electrophoresis (right) and Southern blot (left) images corresponding to the representative data shown in Fig. 3A.**

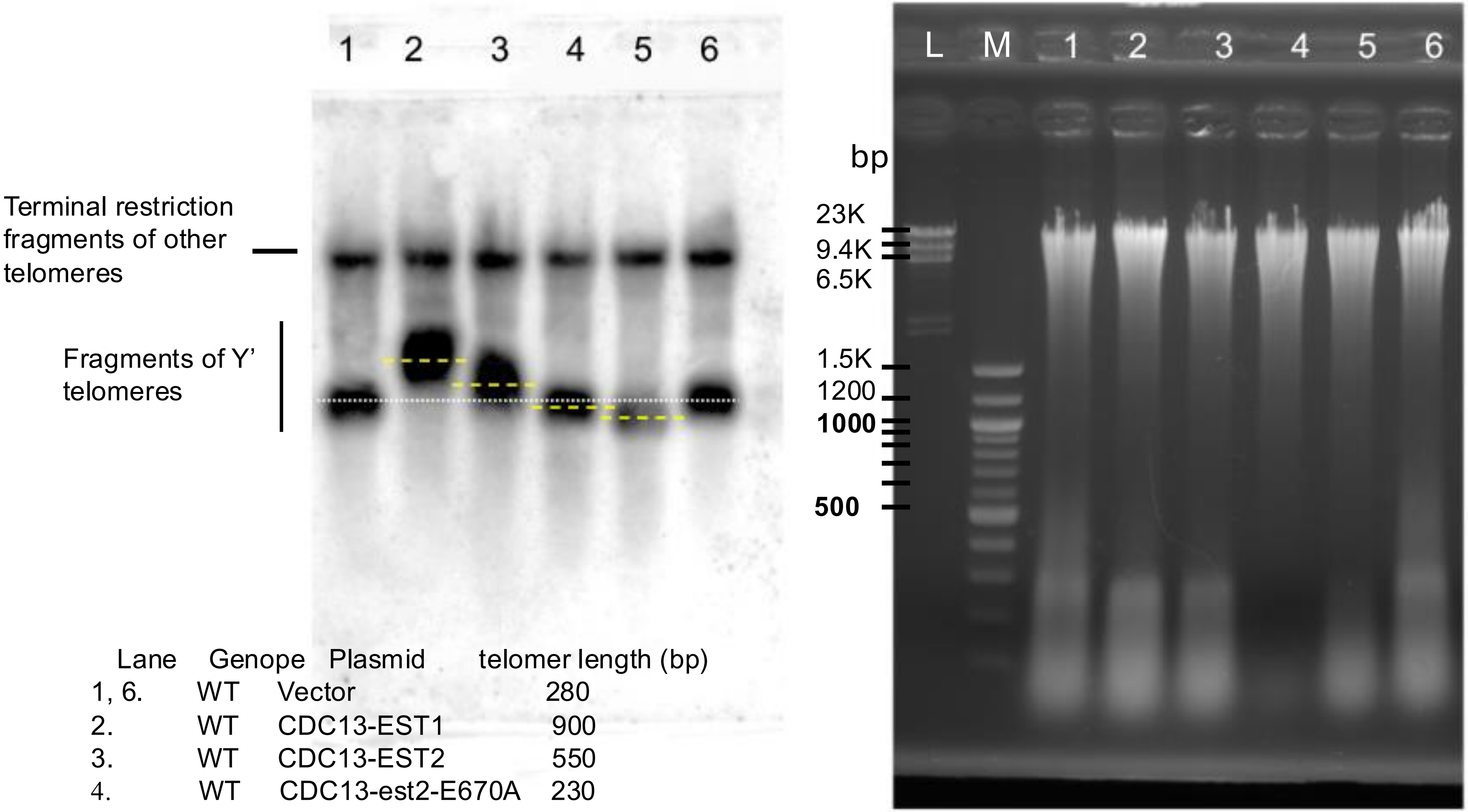



| Lane | Genope | Plasmid | telomer length (bp) |
|---|---|---|---|
| 1, 6. | WT | Vector | 280 |
| 2. | WT | CDC13-EST1 | 900 |
| 3. | WT | CDC13-EST2 | 550 |
| 4. | WT | CDC13-est2-E670A | 230 |
| 5. | *tel1* | Vector | 130 |
| L | lambda phage HindIII digest | | |
| M | 100 bp ladder (New England Biolab) | | |

**Supplementary Figure 3. Additional independent gel electrophoresis (right) and Southern blot (left) images corresponding to Fig. 3A.**

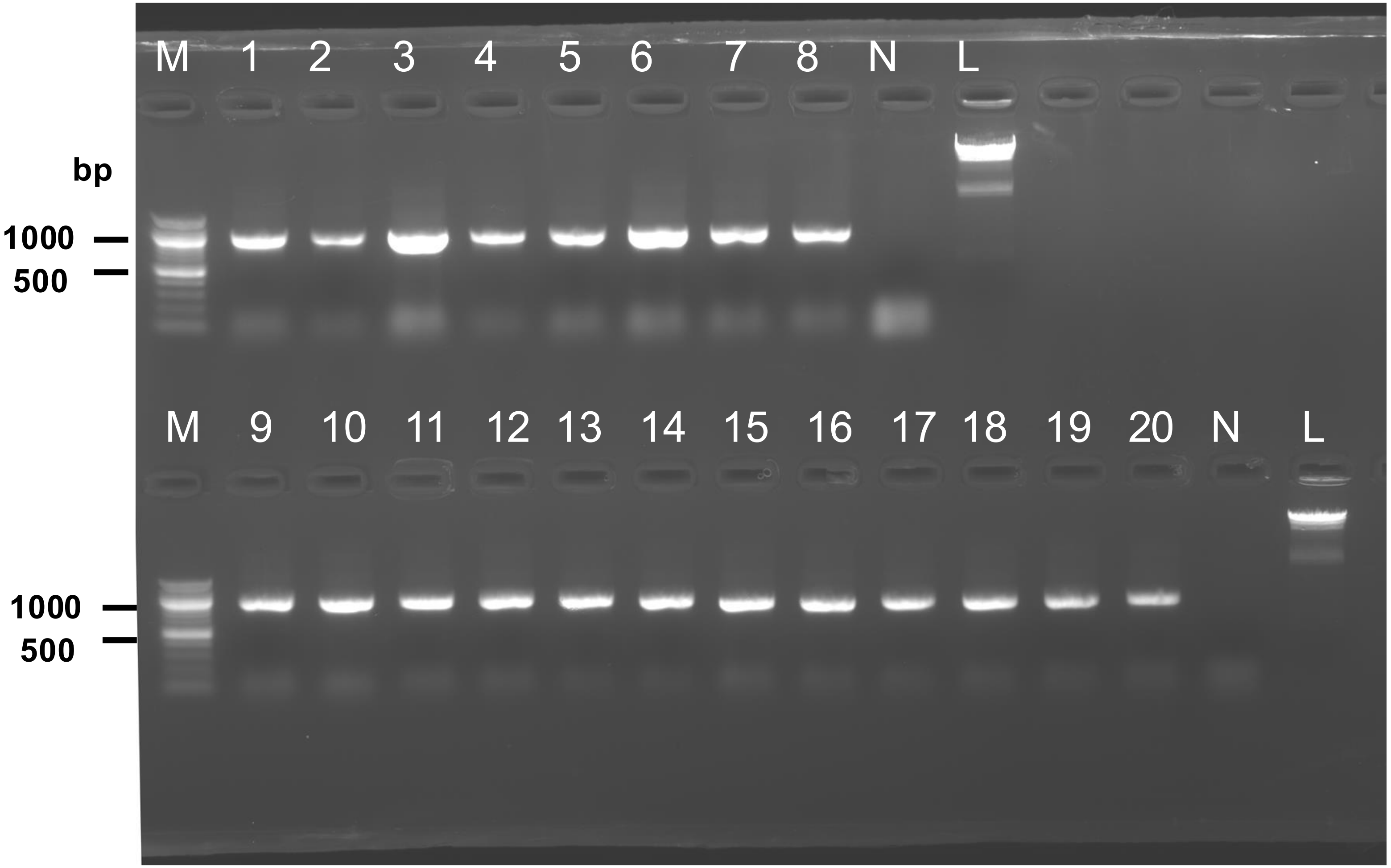


**Supplementary Fig. 4. PCR analysis of *URA3* recombination products in colonies #1–20.** Genomic DNA prepared from individual colonies was analyzed by PCR using the primer pair C7-F/C5-R. The expected PCR product size was 940 bp. PCR products were subjected to DNA sequencing (See Sup. Fig. 5).

**Lane assignments:** Lane M, 100-bp DNA ladder (New England Biolabs); lanes 1–20, individual colonies (colony numbers indicated); lane N, $Ura^-$ negative control (*Nura-0rad52Δ*); lane L, λ phage DNA digested with HindIII.

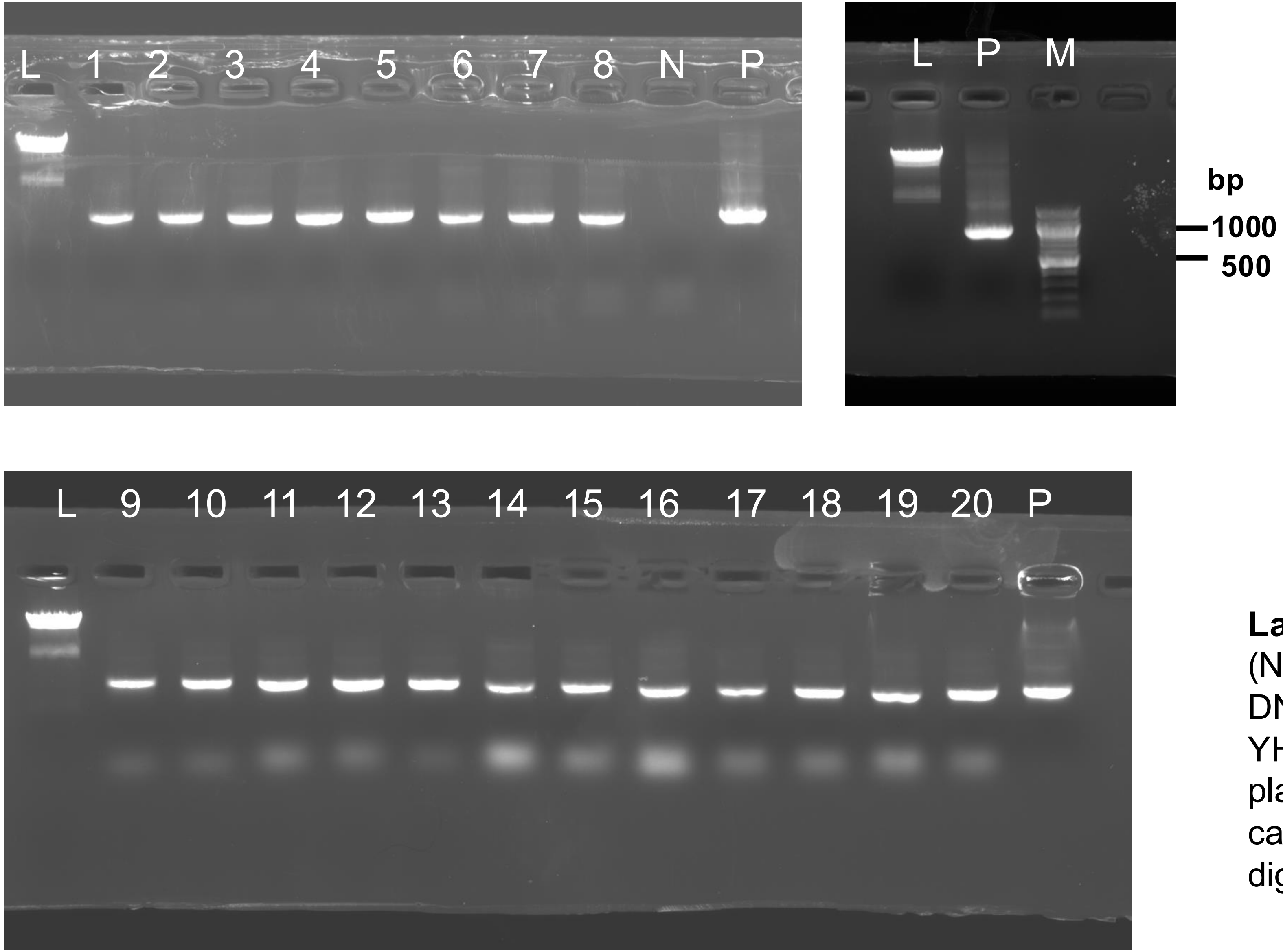


**Supplementary Fig. 5. PCR analysis of *Cra3* retention in colonies #1–20.** Genomic DNA prepared from individual colonies was analyzed by PCR using the primer pair H5-F/U-R. The PCR product amplified from the *ura3-ΔN-Hph* cassette served as a positive control. The expected PCR product size was 980 bp. YH1789, which lacks the *Cra3* construct, served as a negative control.

**Lane assignments:** M, 100-bp DNA ladder (New England Biolabs); lanes 1–20, genomic DNA from individual colonies (#1–20); N, YH1789 (negative control; lacks *Cra3* ); P, plasmid containing the *Cra3* (*ura3-ΔN-Hph*) cassette (positive control); L, λ phage DNA digested with HindIII.
