## supplemental file 4 for "Intrinsic limitations of telomere maintenance promote subtelomeric recombination and diversification in *Saccharomyces cerevisiae*"

**Supplementary File 4.** PCR products amplified using primers U7-F and U5-R were sequenced by nanopore sequencing. Products not fully covered by nanopore sequencing were additionally validated by Sanger sequencing using primer U-3. Sequences are presented in either Watson or Crick strand orientation. All 20 products contained chromosome VII- and chromosome V-specific sequences (highlighted in light blue and red, respectively) and the *K. lactis URA3* coding sequence (underlined), consistent with BIR-like recombination outcome.

### Clone 1

TAAACAGTATCATGCTGTGGCATCCTGATGGTTACGAGCCTCGAGTAAAGGCTATAGAAGAG
TTGTAAAACGACGGCCAGTGCCAAGCTTGCATGCCTGCAGGTCGACTCTAGAGGATCTTTA
ATGGGGAGCGCTGATTCTCTTTTGGTACGCTTCCCATCCAGCATTTCTGTATCTTTCACCTTC
AACCTTAGGATCTCTACCCTTGGCGAAAAGTCCTCTGCCAACAATGATGATATCTGATCCAC
CACTTACAACTTCGTCGACGGTTCTGTACTGCTGACCCAATGCATCGCCTTTGTCGTCTAAA
CCTACACCTGGGGTCATGATTAGCCAATCAAACCCTTCTTCTCTTCCTCCCATATCGTTCTGA
GCAATGAACCCAATAACGAAATCTTTATCACTCTTTGCAATATCAACGGTACCCTTAGTATATT
CACCGTGTGCTAGAGAACCCTTGGAAGACAATTCAGCAAGCATCAATAATCCCCTTGGTTCT
TTGGTGACCTCTTGCGCACCTTGTTTCAAGCCAGCAACAATACCAGCACCAGTAACCCCGT
GGGCGTTGGTGATATCAGACCATTCTGCGATACGGTAAACGCCCGATGTATACTGTAATTTG
ACTGTGTTACCGATATCGGCGAATTTTCTGTCCTCAAATATCAAGAACTTGTATTTCTCTGCC
AATGCTTTCAATGGAACGACAGTACCCTCATAACTGAAATCATCCAAGATATCAACGTGTGTT
TTCAAAAGGCAAATGTATGGACCCAACGTTTCAACAAGTTTCAATAGCTCATCAGTCGAACG
AACGTCAAGAGAAGCACACAAATTGGTCTTCTTTTCATCCATCAGTCTCAGCAATTTCGATG
CAACCGGACTTGCATGAGTCTCAGCTCTACTGGTATATGATTTTGTGG

### Clone 2

TAGAGCTGAGACTCATGCAAGTCCGGTTGCATCGAAATTGCTGAGACTGATGGATGAAAAG
AAGACCAATTTGTGTGCTTCTCTTGACGTTCGTTCGACTGATGAGCTATTGAAACTTGTTGA
AACGTTGGGTCCATACATTTGCCTTTTGAAAACACACGTTGATATCTTGGATGATTTCAGTTAT
GAGGGTACTGTCGTTCCATTGAAAGCATTGGCAGAGAAATACAAGTTCTTGATATTTGAGGA
CAGAAAATTCGCCGATATCGGTAACACAGTCAAATTACAGTATACATCGGGCGTTTACCGTAT
CGCAGAATGGTCTGATATCACCAACGCCCACGGGGTTACTGGTGCTGGTATTGTTGCTGGC
TTGAAACAAGGTGCGCAAGAGGTCACCAAAGAACCAAGGGGATTATTGATGCTTGCTGAAT
TGTCTTCCAAGGGTTCTCTAGCACACGGTGAATATACTAAGGGTACCGTTGATATTGCAAAG
AGTGATAAAGATTTCGTTATTGGGTTCATTGCTCAGAACGATATGGGAGGAAGAGAAGAAGG
GTTTGATTGGCTAATCATGACCCCAGGTGTAGGTTTAGACGACAAAGGCGATGCATTGGGTC
AGCAGTACAGAACCGTCGACGAAGTTGTAAGTGGTGGATCAGATATCATCATTGTTGGCAGA
GGACTTTTCGCCAAGGGTAGAGATCCTAAGGTTGAAGGTGAAAGATACAGAAATGCTGGAT
GGGAAGCGTACCAAAAGAGAATCAGCGCTCCCCATTAAAGATCCTCTAGAGTCGACCTGCA
GGCATGCAAGCTTGGCACTGGCCGTCGTTTTACAACTCTTCTATAGCCTTTACTCGAGGCTC
GTAACCATCAGGATGCCACAGCATGATA

**Clone 3**

TCCACAAAATCATATACCAGTAGAGCTGAGACTCATGCAAGTCCGGTTGCATCGAAATTGCT
GAGACTGATGGATGAAAAGAAGACCAATTTGTGTGCTTCTCTTGACGTTCGTTCGACTGATG
AGCTATTGAAACTTGTTGAAACGTTGGGTCCATACATTTGCCTTTTGAAAACACACGTTGATA
TCTTGGATGATTTCAGTTATGAGGGTACTGTCGTTCCATTGAAAGCATTGGCAGAGAAATACA
AGTTCTTGATATTTGAGGACAGAAAATTCGCCGATATCGGTAACACAGTCAAATTACAGTATA
CATCGGGCGTTTACCGTATCGCAGAATGGTCTGATATCACCAACGCCCACGGGGTTACTGG
TGCTGGTATTGTTGCTGGCTTGAAACAAGGTGCGCAAGAGGTCACCAAAGAACCAAGGGG
ATTATTGATGCTTGCTGAATTGTCTTCCAAGGGTTCTCTAGCACACGGTGAATATACTAAGGG
TACCGTTGATATTGCAAAGAGTGATAAAGATTTCGTTATTGGGTTCATTGCTCAGAACGATAT
GGGAGGAAGAGAAGAAGGGTTTGATTGGCTAATCATGACCCCAGGTGTAGGTTTAGACGAC
AAAGGCGATGCATTGGGTCAGCAGTACAGAACCGTCGACGAAGTTGTAAGTGGTGGATCAG
ATATCATCATTGTTGGCAGAGGACTTTTCGCCAAGGGTAGAGATCCTAAGGTTGAAGGTGAA
AGATACAGAAATGCTGGATGGGAAGCGTACCAAAAGAGAATCAGCGCTCCCCATTAAAGATC
CTCTAGAGTCGACCTGCAGGCATGCAAGCTTGGCACTGGCCGTCGTTTTACAACTCTTCTAT
AGCCTTTACTCGAGGCTCGTAACCATCAGGATGCCACAGCATGATACTGTTT

**Clone 4**

TCCACAAAATCATATACCAGTAGAGCTGAGACTCATGCAAGTCCGGTTGCATCGAAATTGCT
GAGACTGATGGATGAAAAGAAGACCAATTTGTGTGCTTCTCTTGACGTTCGTTCGACTGATG
AGCTATTGAAACTTGTTGAAACGTTGGGTCCATACATTTGCCTTTTGAAAACACACGTTGGTT
GATATCTTGGATGATTTCAGTTATGAGGGTACTGTCGTTCCATTGAAAGCATTGGCAGAGAAA
TACAAGTTCTTGATATTTGAGGACAGAAAATTCGCCGATATCGGTAACACAGTCAAATTACAG
TATACATCGGGCGTTTACCGTATCGCAGAATGGTCTGATATCACCAACGCCCACGGGGTTAC
TGGTGCTGGTATTGTTGCTGGCTTGAAACAAGGTGCGCAAGAGGTCACCAAAGAACCAAG
GGGATTATTGATGCTTGCTGAATTGTCTTCCAAGGGTTCTCTAGCACACGGTGAATATACTAA
GGGTACCGTTGATATTGCAAAGAGTGATAAAGATTTCGTTATTGGGTTCATTGCTCAGAACGA
TATGGGAGGAAGAGAAGAAGGGTTTGATTGGCTAATCATGACCCCAGGTGTAGGTTTAGAC
GACAAAGGCGATGCATTGGGTCAGCAGTACAGAACCGTCGACGAAGTTGTAAGTGGTGGAT
CAGATATCATCATTGTTGGCAGAGGACTTTTCGCCAAGGGTAGAGATCCTAAGGTTGAAGGT
GAAAGATACAGAAATGCTGGATGGGAAGCGTACCAAAAGAGAATCAGCGCTCCCCATTAAA
GATCCTCTAGAGTCGACCTGCAGGCATGCAAGCTTGGCACTGGCCGTCGTTTTACAACTCT
TCTATAGCCTTTACTCGAGGCTCGTAACCATCAGGATGCCACAGCAT

**Clone 5**

TAAACAGTATCATGCTGTGGCATCCTGATGGTTACGAGCCTCGAGTAAAGGCTATAGAAGAG
TTGTAAAACGACGGCCAGTGCCAAGCTTGCATGCCTGCAGGTCGACTCTAGAGGATCTTTA
ATGGGGAGCGCTGATTCTCTTTTGGTACGCTTCCCATCCAGCATTTCTGTATCTTTCACCTTC
AACCTTAGGATCTCTACCCTTGGCGAAAAGTCCTCTGCCAACAATGATGATATCTGATCCAC
CACTTACAACTTCGTCGACGGTTCTGTACTGCTGACCCAATGCATCGCCTTTGTCGTCTAAA
CCTACACCTGGGGTCATGATTAGCCAATCAAACCCTTCTTCTCTTCCTCCCATATCGTTCTGA

GCAATGAACCCAATAACGAAATCTTTATCACTCTTTGCAATATCAACGGTACCCTTAGTATATT
CACCGTGTGCTAGAGAACCCTTGGAAGACAATTCAGCAAGCATCAATAATCCCCTTGGTTCT
TTGGTGACCTCTTGCGCACCTTGTTTCAAGCCAGCAACAATACCAGCACCAGTAACCCCGT
GGGCGTTGGTGATATCAGACCATTCTGCGATACGGTAAACGCCCGATGTATACTGTAATTTG
ACTGTGTTACCGATATCGGCGAATTTTCTGTCCTCAAATATCAAGAACTTGTATTTCTCTGCC
AATGCTTTCAATGGAACGACAGTACCCTCATAACTGAAATCATCCAAGATATCAACGTGTGTT
TTCAAAAGGCAAATGTATGGACCCAACGTTTCAACAAGTTTCAATAGCTCATCAGTCGAACG
AACGTCAAGAGAAGCACACAAATTGGTCTTCTTTTCATCCATCAGTCTCAGCAATTTCGATG
CAACCGGACTTGCATGAGTCTCAGCTCTACTGGTATATGATTTTGTGG

**Clone 6**
TAAACAGTATCATGCTGTGGCATCCTGATGGTTACGAGCCTCGAGTAAAGGCTATAGAAGAG
TTGTAAAACGACGGCCAGTGCCAAGCTTGCATGCCTGCAGGTCGACTCTAGAGGATCTTTA
ATGGGGAGCGCTGATTCTCTTTTGGTACGCTTCCCATCCAGCATTTCTGTATCTTTCACCTTC
AACCTTAGGATCTCTACCCTTGGCGAAAAGTCCTCTGCCAACAATGATGATATCTGATCCAC
CACTTACAACTTCGTCGACGGTTCTGTACTGCTGACCCAATGCATCGCCTTTGTCGTCTAAA
CCTACACCTGGGGTCATGATTAGCCAATCAAACCCTTCTTCTCTTCCTCCCATATCGTTCTGA
GCAATGAACCCAATAACGAAATCTTTATCACTCTTTGCAATATCAACGGTACCCTTAGTATATT
CACCGTGTGCTAGAGAACCCTTGGAAGACAATTCAGCAAGCATCAATAATCCCCTTGGTTCT
TTGGTGACCTCTTGCGCACCTTGTTTCAAGCCAGCAACAATACCAGCACCAGTAACCCCGT
GGGCGTTGGTGATATCAGACCATTCTGCGATACGGTAAACGCCCGATGTATACTGTAATTTG
ACTGTGTTACCGATATCGGCGAATTTTCTGTCCTCAAATATCAAGAACTTGTATTTCTCTGCC
AATGCTTTCAATGGAACGACAGTACCCTCATAACTGAAATCATCCAAGATATCAACGTGTGTT
TTCAAAAGGCAAATGTATGGACCCAACGTTTCAACAAGTTTCAATAGCTCATCAGTCGAACG
AACGTCAAGAGAAGCACACAAATTGGTCTTCTTTTCATCCATCAGTCTCAGCAATTTCGATG
CAACCGGACTTGCATGAGTCTCAGCTCTACTGGTATATGATTTTGTGG

**Clone 7**
TCCACAAAATCATATACCAGTAGAGCTGAGACTCATGCAAGTCCGGTTGCATCGAAATTGCT
GAGACTGATGGATGAAAAGAAGACCAATTTGTGTGCTTCTCTTGACGTTCGTTCGACTGATG
AGCTATTGAAACTTGTTGAAACGTTGGGTCCATACATTTGCCTTTTGAAAACACACGTTGATA
TCTTGGATGATTTCAGTTATGAGGGTACTGTCGTTCCATTGAAAGCATTGGCAGAGAAATACA
AGTTCTTGATATTTGAGGACAGAAAATTCGCCGATATCGGTAACACAGTCAAATTACAGTATA
CATCGGGCGTTTACCGTATCGCAGAATGGTCTGATATCACCAACGCCCACGGGGTTACTGG
TGCTGGTATTGTTGCTGGCTTGAAACAAGGTGCGCAAGAGGTCACCAAAGAACCAAGGGG
ATTATTGATGCTTGCTGAATTGTCTTCCAAGGGTTCTCTAGCACACGGTGAATATACTAAGGG
TACCGTTGATATTGCAAAGAGTGATAAAGATTTCGTTATTGGGTTCATTGCTCAGAACGATAT
GGGAGGAAGAGAAGAAGGGTTTGATTGGCTAATCATGACCCCAGGTGTAGGTTTAGACGAC
AAAGGCGATGCATTGGGTCAGCAGTACAGAACCGTCGACGAAGTTGTAAGTGGTGGATCAG
ATATCATCATTGTTGGCAGAGGACTTTTCGCCAAGGGTAGAGATCCTAAGGTTGAAGGTGAA
AGATACAGAAATGCTGGATGGGAAGCGTACCAAAAGAGAATCAGCGCTCCCCATTAAAGATC
CTCTAGAGTCGACCTGCAGGCATGCAAGCTTGGCACTGGCCGTCGTTTTACAACTCTTCTAT
AGCCTTTACTCGAGGCTCGTAACCATCAGGATGCCACAGCATGATACTGTTT

**Clone 8**

TCCACAAAATCATATACCAGTAGAGCTGAGACTCATGCAAGTCCGGTTGCATCGAAATTGCT
GAGACTGATGGATGAAAAGAAGACCAATTTGTGTGCTTCTCTTGACGTTCGTTCGACTGATG
AGCTATTGAAACTTGTTGAAACGTTGGGTCCATACATTTGCCTTTTGAAAACACACGTTGATA
TCTTGGATGATTTCAGTTATGAGGGTACTGTCGTTCCATTGAAAGCATTGGCAGAGAAATACA
AGTTCTTGATATTTGAGGACAGAAAATTCGCCGATATCGGTAACACAGTCAAATTACAGTATA
CATCGGGCGTTTACCGTATCGCAGAATGGTCTGATATCACCAACGCCCACGGGGTTACTGG
TGCTGGTATTGTTGCTGGCTTGAAACAAGGTGCGCAAGAGGTCACCAAAGAACCAAGGGG
ATTATTGATGCTTGCTGAATTGTCTTCCAAGGGTTCTCTAGCACACGGTGAATATACTAAGGG
TACCGTTGATATTGCAAAGAGTGATAAAGATTTCGTTATTGGGTTCATTGCTCAGAACGATAT
GGGAGGAAGAGAAGAAGGGTTTGATTGGCTAATCATGACCCCAGGTGTAGGTTTAGACGAC
AAAGGCGATGCATTGGGTCAGCAGTACAGAACCGTCGACGAAGTTGTAAGTGGTGGATCAG
ATATCATCATTGTTGGCAGAGGACTTTTCGCCAAGGGTAGAGATCCTAAGGTTGAAGGTGAA
AGATACAGAAATGCTGGATGGGAAGCGTACCAAAAGAGAATCAGCGCTCCCCATTAAAGATC
CTCTAGAGTCGACCTGCAGGCATGCAAGCTTGGCACTGGCCGTCGTTTTACAACTCTTCTAT
AGCCTTTACTCGAGGCTCGTAACCATCAGGATGCCACAGCATGATACTGTTTA

**Clone 9**

TAAACAGTATCATGCTGTGGCATCCTGATGGTTACGAGCCTCGAGTAAAGGCTATAGAAGAG
TTGTAAAACGACGGCCAGTGCCAAGCTTGCATGCCTGCAGGTCGACTCTAGAGGATCTTTA
ATGGGGAGCGCTGATTCTCTTTTGGTACGCTTCCCATCCAGCATTTCTGTATCTTTCACCTTC
AACCTTAGGATCTCTACCCTTGGCGAAAAGTCCTCTGCCAACAATGATGATATCTGATCCAC
CACTTACAACTTCGTCGACGGTTCTGTACTGCTGACCCAATGCATCGCCTTTGTCGTCTAAA
CCTACACCTGGGGTCATGATTAGCCAATCAAACCCTTCTTCTCTTCCTCCCATATCGTTCTGA
GCAATGAACCCAATAACGAAATCTTTATCACTCTTTGCAATATCAACGGTACCCTTAGTATATT
CACCGTGTGCTAGAGAACCCTTGGAAGACAATTCAGCAAGCATCAATAATCCCCTTGGTTCT
TTGGTGACCTCTTGCGCACCTTGTTTCAAGCCAGCAACAATACCAGCACCAGTAACCCCGT
GGGCGTTGGTGATATCAGACCATTCTGCGATACGGTAAACGCCCGATGTATACTGTAATTTG
ACTGTGTTACCGATATCGGCGAATTTTCTGTCCTCAAATATCAAGAACTTGTATTTCTCTGCC
AATGCTTTCAATGGAACGACAGTACCCTCATAACTGAAATCATCCAAGATATCAACGTGTGTT
TTCAAAAGGCAAATGTATGGACCCAACGTTTCAACAAGTTTCAATAGCTCATCAGTCGAACG
AACGTCAAGAGAAGCACACAAATTGGTCTTCTTTTCATCCATCAGTCTCAGCAATTTCGATG
CAACCGGACTTGCATGAGTCTCAGCTCTACTGGTATATGATTTTGTGG

**Clone 10**

TAAACAGTATCATGCTGTGGCATCCTGATGGTTACGAGCCTCGAGTAAAGGCTATAGAAGAG
TTGTAAAACGACGGCCAGTGCCAAGCTTGCATGCCTGCAGGTCGACTCTAGAGGATCTTTA
ATGGGGAGCGCTGATTCTCTTTTGGTACGCTTCCCATCCAGCATTTCTGTATCTTTCACCTTC
AACCTTAGGATCTCTACCCTTGGCGAAAAGTCCTCTGCCAACAATGATGATATCTGATCCAC
CACTTACAACTTCGTCGACGGTTCTGTACTGCTGACCCAATGCATCGCCTTTGTCGTCTAAA
CCTACACCTGGGGTCATGATTAGCCAATCAAACCCTTCTTCTCTTCCTCCCATATCGTTCTGA
GCAATGAACCCAATAACGAAATCTTTATCACTCTTTGCAATATCAACGGTACCCTTAGTATATT
CACCGTGTGCTAGAGAACCCTTGGAAGACAATTCAGCAAGCATCAATAATCCCCTTGGTTCT
TTGGTGACCTCTTGCGCACCTTGTTTCAAGCCAGCAACAATACCAGCACCAGTAACCCCGT

GGGCGTTGGTGATATCAGACCATTCTGCGATACGGTAAACGCCCGATGTATACTGTAATTTG
ACTGTGTTACCGATATCGGCGAATTTTCTGTCCTCAAATATCAAGAACTTGTATTTCTCTGCC
AATGCTTTCAATGGAACGACAGTACCCTCATAACTGAAATCATCCAAGATATCAACGTGTGTT
TTCAAAAGGCAAATGTATGGACCCAACGTTTCAACAAGTTTCAATAGCTCATCAGTCGAACG
AACGTCAAGAGAAGCACACAAATTGGTCTTCTTTTCATCCATCAGTCTCAGCAATTTCGATG
CAACCGGACTTGCATGAGTCTCAGCTCTACTGGTATATGATTTTGTGG

**Clone 11**
AAACAGTATCATGCTGTGGCATCCTGATGGTTACGAGCCTCGAGTAAAGGCTATAGAAGAGT
TGTAAAACGACGGCCAGTGCCAAGCTTGCATGCCTGCAGGTCGACTCTAGAGGATCTTTAA
TGGGGAGCGCTGATTCTCTTTTGGTACGCTTCCCATCCAGCATTTCTGTATCTTTCACCTTC
AACCTTAGGATCTCTACCCTTGGCGAAAAGTCCTCTGCCAACAATGATGATATCTGATCCAC
CACTTACAACTTCGTCGACGGTTCTGTACTGCTGACCCAATGCATCGCCTTTGTCGTCTAAA
CCTACACCTGGGGTCATGATTAGCCAATCAAACCCTTCTTCTCTTCCTCCCATATCGTTCTGA
GCAATGAACCCAATAACGAAATCTTTATCACTCTTTGCAATATCAACGGTACCCTTAGTATATT
CACCGTGTGCTAGAGAACCCTTGGAAGACAATTCAGCAAGCATCAATAATCCCCTTGGTTCT
TTGGTGACCTCTTGCGCACCTTGTTTCAAGCCAGCAACAATACCAGCACCAGTAACCCCGT
GGGCGTTGGTGATATCAGACCATTCTGCGATACGGTAAACGCCCGATGTATACTGTAATTTG
ACTGTGTTACCGATATCGGCGAATTTTCTGTCCTCAAATATCAAGAACTTGTATTTCTCTGCC
AATGCTTTCAATGGAACGACAGTACCCTCATAACTGAAATCATCCAAGATATCAACGTGTGTT
TTCAAAAGGCAAATGTATGGACCCAACGTTTCAACAAGTTTCAATAGCTCATCAGTCGAACG
AACGTCAAGAGAAGCACACAAATTGGTCTTCTTTTCATCCATCAGTCTCAGCAATTTCGATG
CAACCGGACTTGCATGAGTCTCAGCTCTACTGGTATATGATTTTGTGG

**Clone 12**
TCCACAAAATCATATACCAGTAGAGCTGAGACTCATGCAAGTCCGGTTGCATCGAAATTGCT
GAGACTGATGGATGAAAAGAAGACCAATTTGTGTGCTTCTCTTGACGTTCGTTCGACTGATG
AGCTATTGAAACTTGTTGAAACGTTGGGTCCATACATTTGCCTTTTGAAAACACACGTTGATA
TCTTGGATGATTTCAGTTATGAGGGTACTGTCGTTCCATTGAAAGCATTGGCAGAGAAATACA
AGTTCTTGATATTTGAGGACAGAAAATTCGCCGATATCGGTAACACAGTCAAATTACAGTATA
CATCGGGCGTTTACCGTATCGCAGAATGGTCTGATATCACCAACGCCCACGGGGTTACTGG
TGCTGGTATTGTTGCTGGCTTGAAACAAGGTGCGCAAGAGGTCACCAAAGAACCAAGGGG
ATTATTGATGCTTGCTGAATTGTCTTCCAAGGGTTCTCTAGCACACGGTGAATATACTAAGGG
TACCGTTGATATTGCAAAGAGTGATAAAGATTTCGTTATTGGGTTCATTGCTCAGAACGATAT
GGGAGGAAGAGAAGAAGGGTTTGATTGGCTAATCATGACCCCAGGTGTAGGTTTAGACGAC
AAAGGCGATGCATTGGGTCAGCAGTACAGAACCGTCGACGAAGTTGTAAGTGGTGGATCAG
ATATCATCATTGTTGGCAGAGGACTTTTCGCCAAGGGTAGAGATCCTAAGGTTGAAGGTGAA
AGATACAGAAATGCTGGATGGGAAGCGTACCAAAAGAGAATCAGCGCTCCCCATTAAAGATC
CTCTAGAGTCGACCTGCAGGCATGCAAGCTTGGCACTGGCCGTCGTTTTACAACTCTTCTAT
AGCCTTTACTCGAGGCTCGTAACCATCAGGATGCCACAGCATGATACTGTTTA

**Clone 13**
GTCCACAAAATCATATACCAGTAGAGCTGAGACTCATGCAAGTCCGGTTGCATCGAAATTGC
TGAGACTGATGGATGAAAAGAAGACCAATTTGTGTGCTTCTCTTGACGTTCGTTCGACTGAT

GAGCTATTGAAACTTGTTGAAACGTTGGGTCCATACATTTGCCTTTTGAAAACACACGTTGAT
ATCTTGGATGATTTCAGTTATGAGGGTACTGTCGTTCCATTGAAAGCATTGGCAGAGAAATAC
AAGTTCTTGATATTTGAGGACAGAAAATTCGCCGATATCGGTAACACAGTCAAATTACAGTAT
ACATCGGGCGTTTACCGTATCGCAGAATGGTCTGATATCACCAACGCCCACGGGGTTACTG
GTGCTGGTATTGTTGCTGGCTTGAAACAAGGTGCGCAAGAGGTCACCAAAGAACCAAGGG
GATTATTGATGCTTGCTGAATTGTCTTCCAAGGGTTCTCTAGCACACGGTGAATATACTAAGG
GTACCGTTGATATTGCAAAGAGTGATAAAGATTTCGTTATTGGGTTCATTGCTCAGAACGATA
TGGGAGGAAGAGAAGAAGGGTTTGATTGGCTAATCATGACCCCAGGTGTAGGTTTAGACGA
CAAAGGCGATGCATTGGGTCAGCAGTACAGAACCGTCGACGAAGTTGTAAGTGGTGGATCA
GATATCATCATTGTTGGCAGAGGACTTTTCGCCAAGGGTAGAGATCCTAAGGTTGAAGGTGA
AAGATACAGAAATGCTGGATGGGAAGCGTACCAAAAGAGAATCAGCGCTCCCCATTAAAGAT
CCTCTAGAGTCGACCTGCAGGCATGCAAGCTTGGCACTGGCCGTCGTTTTACAACTCTTCT
ATAGCCTTTACTCGAGGCTCGTAACCATCAGGATGCCACAGCATGATACTGTTTA

**Clone 14**

ATGCAAGTCCGGTTGCATCGAAATTGCTGAGACTGATGGATGAAAAGAAGACCAATTTGTGT
GCTTCTCTTGACGTTCGTTCGACTGATGAGCTATTGAAACTTGTTGAAACGTTGGGTCCATA
CATTTGCCTTTTGAAAACACACGTTGATATCTTGGATGATTTCAGTTATGAGGGTACTGTCGT
TCCATTGAAAGCATTGGCAGAGAAATACAAGTTCTTGATATTTGAGGACAGAAAATTCGCCG
ATATCGGTAACACAGTCAAATTACAGTATACATCGGGCGTTTACCGTATCGCAGAATGGTCTG
ATATCACCAACGCCCACGGGGTTACTGGTGCTGGTATTGTTGCTGGCTTGAAACAAGGTGC
GCAAGAGGTCACCAAAGAACCAAGGGGATTATTGATGCTTGCTGAATTGTCTTCCAAGGGT
TCTCTAGCACACGGTGAATATACTAAGGGTACCGTTGATATTGCAAAGAGTGATAAAGATTTC
GTTATTGGGTTCATTGCTCAGAACGATATGGGAGGAAGAGAAGAAGGGTTTGATTGGCTAAT
CATGACCCCAGGTGTAGGTTTAGACGACAAAGGCGATGCATTGGGTCAGCAGTACAGAACC
GTCGACGAAGTTGTAAGTGGTGGATCAGATATCATCATTGTTGGCAGAGGACTTTTCGCCAA
GGGTAGAGATCCTAAGGTTGAAGGTGAAAGATACAGAAATGCTGGATGGGAAGCGTACCAA
AAGAGAATCAGCGCTCCCCATTAAAGATCCTCTAGAGTCGACCTGCAGGCATGCAAGCTTG
GCACTGGCCGTCGTTTTACAACTCTTCTATAGCCTTTACTCGAGGCTCGTAACCATCAGGAT
GCCACAGCATGATACTGTTTA

**Clone 15**

GTAAACAGTATCATGCTGTGGCATCCTGATGGTTACGAGCCTCGAGTAAAGGCTATAGAAGA
GTTGTAAAACGACGGCCAGTGCCAAGCTTGCATGCCTGCAGGTCGACTCTAGAGGATCTTT
AATGGGGAGCGCTGATTCTCTTTTGGTACGCTTCCCATCCAGCATTTCTGTATCTTTCACCTT
CAACCTTAGGATCTCTACCCTTGGCGAAAAGTCCTCTGCCAACAATGATGATATCTGATCCA
CCACTTACAACTTCGTCGACGGTTCTGTACTGCTGACCCAATGCATCGCCTTTGTCGTCTAA
ACCTACACCTGGGGTCATGATTAGCCAATCAAACCCTTCTTCTCTTCCTCCCATATCGTTCTG
AGCAATGAACCCAATAACGAAATCTTTATCACTCTTTGCAATATCAACGGTACCCTTAGTATAT
TCACCGTGTGCTAGAGAACCCTTGGAAGACAATTCAGCAAGCATCAATAATCCCCTTGGTTC
TTTGGTGACCTCTTGCGCACCTTGTTTCAAGCCAGCAACAATACCAGCACCAGTAACCCCG
TGGGCGTTGGTGATATCAGACCATTCTGCGATACGGTAAACGCCCGATGTATACTGTAATTTG
ACTGTGTTACCGATATCGGCGAATTTTCTGTCCTCAAATATCAAGAACTTGTATTTCTCTGCC
AATGCTTTCAATGGAACGACAGTACCCTCATAACTGAAATCATCCAAGATATCAACGTGTGTT

TTCAAAAGGCAAATGTATGGACCCAACGTTTCAACAAGTTTCAATAGCTCATCAGTCGAACG
AACGTCAAGAGAAGCACACAAATTGGTCTTCTTTTCATCCATCAGTCTCAGCAATTTCGATG
CAACCGGACTTGCATGAGTCTCAGCTCTACTGGTATATGATTTTGTGGA

**Clone 16**

AACAGTATCATGCTGTGGCATCCTGATGGTTACGAGCCTCGAGTAAAGGCTATAGAAGAGTT
GTAAAACGACGGCCAGTGCCAAGCTTGCATGCCTGCAGGTCGACTCTAGAGGATCTTTAAT
GGGGAGCGCTGATTCTCTTTTGGTACGCTTCCCATCCAGCATTTCTGTATCTTTCACCTTCA
ACCTTAGGATCTCTACCCTTGGCGAAAAGTCCTCTGCCAACAATGATGATATCTGATCCACC
ACTTACAACTTCGTCGACGGTTCTGTACTGCTGACCCAATGCATCGCCTTTGTCGTCTAAAC
CTACACCTGGGGTCATGATTAGCCAATCAAACCCTTCTTCTCTTCCTCCCATATCGTTCTGAG
CAATGAACCCAATAACGAAATCTTTATCACTCTTTGCAATATCAACGGTACCCTTAGTATATTC
ACCGTGTGCTAGAGAACCCTTGGAAGACAATTCAGCAAGCATCAATAATCCCCTTGGTTCTT
TGGTGACCTCTTGCGCACCTTGTTTCAAGCCAGCAACAATACCAGCACCAGTAACCCCGTG
GGCGTTGGTGATATCAGACCATTCTGCGATACGGTAAACGCCCGATGTATACTGTAATTTGAC
TGTGTTACCGATATCGGCGAATTTTCTGTCCTCAAATATCAAGAACTTGTATTTCTCTGCCAAT
GCTTTCAATGGAACGACAGTACCCTCATAACTGAAATCATCCAAGATATCAACGTGTGTTTTC
AAAAGGCAAATGTATGGACCCAACGTTTCAACAAGTTTCAATAGCTCATCAGTCGAACGAAC
GTCAAGAGAAGCACACAAATTGGTCTTCTTTTCATCCATCAGTCTCAGCAATTTCGATGCAA
CCGGACTTGCATGAGTCTCAGCTCTACTGGTATATGATTTTGTGG

**Clone 17**

TCCACAAAATCATATACCAGTAGAGCTGAGACTCATGCAAGTCCGGTTGCATCGAAATTGCT
GAGACTGATGGATGAAAAGAAGACCAATTTGTGTGCTTCTCTTGACGTTCGTTCGACTGATG
AGCTATTGAAACTTGTTGAAACGTTGGGTCCATACATTTGCCTTTTGAAAACACACGTTGATA
TCTTGGATGATTTCAGTTATGAGGGTACTGTCGTTCCATTGAAAGCATTGGCAGAGAAATACA
AGTTCTTGATATTTGAGGACAGAAAATTCGCCGATATCGGTAACACAGTCAAATTACAGTATA
CATCGGGCGTTTACCGTATCGCAGAATGGTCTGATATCACCAACGCCCACGGGGTTACTGG
TGCTGGTATTGTTGCTGGCTTGAAACAAGGTGCGCAAGAGGTCACCAAAGAACCAAGGGG
ATTATTGATGCTTGCTGAATTGTCTTCCAAGGGTTCTCTAGCACACGGTGAATATACTAAGGG
TACCGTTGATATTGCAAAGAGTGATAAAGATTTCGTTATTGGGTTCATTGCTCAGAACGATAT
GGGAGGAAGAGAAGAAGGGTTTGATTGGCTAATCATGACCCCAGGTGTAGGTTTAGACGAC
AAAGGCGATGCATTGGGTCAGCAGTACAGAACCGTCGACGAAGTTGTAAGTGGTGGATCAG
ATATCATCATTGTTGGCAGAGGACTTTTCGCCAAGGGTAGAGATCCTAAGGTTGAAGGTGAA
AGATACAGAAATGCTGGATGGGAAGCGTACCAAAAGAGAATCAGCGCTCCCCATTAAAGATC
CTCTAGAGTCGACCTGCAGGCATGCAAGCTTGGCACTGGCCGTCGTTTTACAACTCTTCTAT
AGCCTTTACTCGAGGCTCGTAACCATCAGGATGCCACAGCATGATACTGTTTA

**Clone 18**

TCCACAAAATCATATACCAGTAGAGCTGAGACTCATGCAAGTCCGGTTGCATCGAAATTGCT
GAGACTGATGGATGAAAAGAAGACCAATTTGTGTGCTTCTCTTGACGTTCGTTCGACTGATG
AGCTATTGAAACTTGTTGAAACGTTGGGTCCATACATTTGCCTTTTGAAAACACACGTTGATA
TCTTGGATGATTTCAGTTATGAGGGTACTGTCGTTCCATTGAAAGCATTGGCAGAGAAATACA
AGTTCTTGATATTTGAGGACAGAAAATTCGCCGATATCGGTAACACAGTCAAATTACAGTATA

CATCGGGCGTTTACCGTATCGCAGAATGGTCTGATATCACCAACGCCCACGGGGTTACTGG
TGCTGGTATTGTTGCTGGCTTGAAACAAGGTGCGCAAGAGGTCACCAAAGAACCAAGGGG
ATTATTGATGCTTGCTGAATTGTCTTCCAAGGGTTCTCTAGCACACGGTGAATATACTAAGGG
TACCGTTGATATTGCAAAGAGTGATAAAGATTTCGTTATTGGGTTCATTGCTCAGAACGATAT
GGGAGGAAGAGAAGAAGGGTTTGATTGGCTAATCATGACCCCAGGTGTAGGTTTAGACGAC
AAAGGCGATGCATTGGGTCAGCAGTACAGAACCGTCGACGAAGTTGTAAGTGGTGGATCAG
ATATCATCATTGTTGGCAGAGGACTTTTCGCCAAGGGTAGAGATCCTAAGGTTGAAGGTGAA
AGATACAGAAATGCTGGATGGGAAGCGTACCAAAAGAGAATCAGCGCTCCCCATTAAAGATC
CTCTAGAGTCGACCTGCAGGCATGCAAGCTTGGCACTGGCCGTCGTTTTACAACTCTTCTAT
AGCCTTTACTCGAGGCTCGTAACCATCAGGATGCCACAGCATGATACTGTTTA

**Clone 19**
TCCACAAAATCATATACCAGTAGAGCTGAGACTCATGCAAGTCCGGTTGCATCGAAATTGCT
GAGACTGATGGATGAAAAGAAGACCAATTTGTGTGCTTCTCTTGACGTTCGTTCGACTGATG
AGCTATTGAAACTTGTTGAAACGTTGGGTCCATACATTTGCCTTTTGAAAACACACGTTGATA
TCTTGGATGATTTCAGTTATGAGGGTACTGTCGTTCCATTGAAAGCATTGGCAGAGAAATACA
AGTTCTTGATATTTGAGGACAGAAAATTCGCCGATATCGGTAACACAGTCAAATTACAGTATA
CATCGGGCGTTTACCGTATCGCAGAATGGTCTGATATCACCAACGCCCACGGGGTTACTGG
TGCTGGTATTGTTGCTGGCTTGAAACAAGGTGCGCAAGAGGTCACCAAAGAACCAAGGGG
ATTATTGATGCTTGCTGAATTGTCTTCCAAGGGTTCTCTAGCACACGGTGAATATACTAAGGG
TACCGTTGATATTGCAAAGAGTGATAAAGATTTCGTTATTGGGTTCATTGCTCAGAACGATAT
GGGAGGAAGAGAAGAAGGGTTTGATTGGCTAATCATGACCCCAGGTGTAGGTTTAGACGAC
AAAGGCGATGCATTGGGTCAGCAGTACAGAACCGTCGACGAAGTTGTAAGTGGTGGATCAG
ATATCATCATTGTTGGCAGAGGACTTTTCGCCAAGGGTAGAGATCCTAAGGTTGAAGGTGAA
AGATACAGAAATGCTGGATGGGAAGCGTACCAAAAGAGAATCAGCGCTCCCCATTAAAGATC
CTCTAGAGTCGACCTGCAGGCATGCAAGCTTGGCACTGGCCGTCGTTTTACAACTCTTCTAT
AGCCTTTACTCGAGGCTCGTAACCATCAGGATGCCACAGCATGATACTGTTT

**Clone 20**
TCCACAAAATCATATACCAGTAGAGCTGAGACTCATGCAAGTCCGGTTGCATCGAAATTGCT
GAGACTGATGGATGAAAAGAAGACCAATTTGTGTGCTTCTCTTGACGTTCGTTCGACTGATG
AGCTATTGAAACTTGTTGAAACGTTGGGTCCATACATTTGCCTTTTGAAAACACACGTTGATA
TCTTGGATGATTTCAGTTATGAGGGTACTGTCGTTCCATTGAAAGCATTGGCAGAGAAATACA
AGTTCTTGATATTTGAGGACAGAAAATTCGCCGATATCGGTAACACAGTCAAATTACAGTATA
CATCGGGCGTTTACCGTATCGCAGAATGGTCTGATATCACCAACGCCCACGGGGTTACTGG
TGCTGGTATTGTTGCTGGCTTGAAACAAGGTGCGCAAGAGGTCACCAAAGAACCAAGGGG
ATTATTGATGCTTGCTGAATTGTCTTCCAAGGGTTCTCTAGCACACGGTGAATATACTAAGGG
TACCGTTGATATTGCAAAGAGTGATAAAGATTTCGTTATTGGGTTCATTGCTCAGAACGATAT
GGGAGGAAGAGAAGAAGGGTTTGATTGGCTAATCATGACCCCAGGTGTAGGTTTAGACGAC
AAAGGCGATGCATTGGGTCAGCAGTACAGAACCGTCGACGAAGTTGTAAGTGGTGGATCAG
ATATCATCATTGTTGGCAGAGGACTTTTCGCCAAGGGTAGAGATCCTAAGGTTGAAGGTGAA
AGATACAGAAATGCTGGATGGGAAGCGTACCAAAAGAGAATCAGCGCTCCCCATTAAAGATC
CTCTAGAGTCGACCTGCAGGCATGCAAGCTTGGCACTGGCCGTCGTTTTACAACTCTTCTAT
AGCCTTTACTCGAGGCTCGTAACCATCAGGATGCCACAGCATGATACTG
