## supplemental file 5 for "Intrinsic limitations of telomere maintenance promote subtelomeric recombination and diversification in *Saccharomyces cerevisiae*"

### Chromosomal location of X-core sequences recombined products following HO induction.

*K. lactis URA3* is shown in green, the X-core sequence present in the construct is indicated in yellow, and the fused sequence generated by recombination is highlighted in blue. Chromosomal locations of the fused sequences are based on the *S. cerevisiae* S288C reference genome. Chromosome numbers are indicated in Roman numerals.

#### Chr 3-R

CATTGCAAAGAGTGATAAAGATTTCGTTATTGGGTTCATTGCTCTAGAGTCAATATGTTTTT
GTTATTGTTGAAGAATAGAATATTTTTATGTTTAGGTGATTTTAGTGGTGATTTTTCTGTAGT
ATTGGCATAAGTGTATTTAAATTGAGTGGTTAGTATATGGTGCAAAAGTAATATAACGTATG
TATTAAGAGCATTTTTACAATATTCGAGGCCACTGAATGAGATATAGATATTAAAATGTGGAT
AATCATGGGATTTAATGGGTAAATGGCACAAAGTATAGACCGCTGAGGCAAGTGCCGTGCA
TAATGATGTGGGGTGATTTTGGGTCTGATTTAGTGAGAATGGGCCATGGATTGGAGCGTGA
ATAAGTAGTACTCTTAGAGTGGTATATACTGTAGCATCCGTGTGCGTATGCCCCATCAATAT
AAGTGAAGGTGAGTATGGCATGTGGTGGTGGGTAAATAGTGGTAGGGTAAGTATGTATGTA
TTATTTACGATCATTTGTTAACGTTTCAATATGGTGGGTGAACAACAGTACAGTGAGTAGGA
CATGGTGGATGGTAGGGTAATAGTAG

#### Chr 10-R

AAGAGTGATAAAGATTTCGTTATTGGGTTCATTGCTCTAGAGTCAATATGTTTTTGTTATTGTT
GAAGAATAGAATATTTTTATGTTTAGGTGATTTTAGTGGTGATTTTTCTGTAATATTGGCATAAG
TGTATTTAAATTGAGTGGTTAGTATATGGTGCAAAAGTAATATAACGTATGTATTAAGAGCATTT
TTGACAATATTCGAGGCCACTGAATGAGATATAGATATTAAAATGTGGATAATCATGGGATTTA
TGGGTAAATGGCACAGAGTATAGACCGCTGAGGCAAGTGCCGTGCATAATGATGTGAGTGC
ATTTGGCACTGATTTAGAGAGAGATGGGCCATGGAGTGGAGTGGAATATGAGAGTAGGGTA
AGTTGAGATGGTATATACTGTAGTATCCGTGTGCGTATGACATATCAGTATACAAGTGAAGGT
GAGTGTGGCAAGTGGTGGTGATGGTATAGAGTGATAGGGTAAGTATATGTGTATTATTTACGA
TTATTTGTTAACGTTTCAATATGGAGGGTAGAACAACAGTGCAGTGAGTAGGACATGGTGGA
TGGTAGGGTAATAGTAGGGTAATGGTAGTGGAGTTGGATATGGGTAATTGGAGGGTAACGGT
TATGGTGGGCGGTGGATGGTAGTAGTAAGTAGAGAGGTGGATGGTGGTTGGAGTTGTAGAA
TGGAATGGAACAGGGTAACGAGTGGGGAGGTAGGGTAATGGAGGGTACGTTAAGAGACAG
GTTTATCAGGGTTGGATTAGAATAGGGTTAGGGTAGTGTTAGGGTAGTGTTAGGGTAGTGTG
TGGGTGTGGTGTGTGTGGGTGTGTGGGTGTGGTGTGTGGGTGTGGGTGTGGTGTGTGTG
TGGGTGTGGTGTGTGGTGTGTGTGT

#### Chr 9-R

AGCAAAGAGTGATAAAGATTTCGTTATTGGGTTCATTGCTCTAGAGTCAATATGTTTTTGTTA
TTGTCGAAGAATAGAATATTTTTATGTTTAGGTGATTTTAGTGGTGATTTTTCTGTAATATTG
GCATAAGTGTATTTAAATTGAGTGGTTAGTATATGGTGCAAGTAATATAACGTATGTATTAA
GAGCATTTTTACAATATTCGAGGCCACTGAATGAGATATAGATATTAAAATGTGGATAATCA
TGGGATTTATGGGTAAATGGCACAGAGTATAGACCGCTGAGGCAAGTGCCGTGCATAATG
ATGTGAGTGCATTTGGCACTGATTTAGAGAGAGATGGGCCATGGAGTGGAGTGGAATATG
AGAGTAGGGTAAGTTGAGATGGTATATACTGTAGTATCCGTGTGCGTATGACATATCAGTA
TACAAGTGAAGGTGAGTGTGGCAAGTGGTGGTGATGGTATAGAGTGATAGGGTAAGTATAT
GTGTATTGTTTACGATCATTTGTTAACGTTTCAATATGGTGGGTATAATAGAGTATAGTGAG
TAACAGATGGTGGATGGTAGGGTAATGGTAGGGTAAGTGGCAGTGGGGTTGGATATGGGT

AATTGGAGGGTAACGGTTATGGTGGACGGTGGGTTGGTGGTAGTACGTAGAGAGATGGAT
TGT

Chr 4-R

GCAAAGAGTGATAAAGATTTCGTTATTGGGTTCATTGCTCTAGAGTCAATATGTTTTTGTTAT
TGTTGAGATATATATTTTTATGTTTAGGTGATTTTAGTGGTGATTTTTCTGTAATATTGGCATA
AGTGTATTTAAATTGAGTGGTTAGTATATGGTGCAAAAGTAATATAACGTATGTATTAAGAG
CATTTTTACAATATTCGAGGCCACTGAATGAGATATAGATATTAAAATGTGGATAATCATGG
GATTTATGGGTAAATGGCACAGAGTATAGACCGCTGAGGCAAGTGCCGTGCATAATGATGT
GAGTGCATTTGGCACTGATTTAGAGAGAGATGGGCCATGGAGTGGAGTGGAATGTGAGAG
TAGGGTAAGTTTGAGATGGTATATACTGTAGCATCCGTGTGCGTATGGCATATCAGTATAC
AAGTGAAGGTGAGTATGGCATGTGGTGGTGGGATTAGAGTGGTAGAGTAAGTATGTGTGT
ATTATTTACGATCATTTGTTAGCGTTTCAATAGTGGTGGGTAGAACAATAGTATGGTGAGTA
GTAGATGGGAGATGGTAGGGTAAGTGGTAGTGGAGTTGGATATGGGTAATTGGAGGGTAA
CGGTTATGGTGGACGGTCGGGAGGTGGTAGTACACAGGGAGATGGATGGTGGTTGGGGT
GGTATAGTTGAATGAGTCAGGGTAACGAGTGGGAGGTAGGGTAATGGAGGGTAAGTTGAG
AGACAGGTTGGTCAGGGTTGGATTGTGTTAGTGTTAGGGTTAGGGTTGTGTGTGGTGTGG
TGTGTGGGTGTGGTGTGTGGTGTGGTGTG

Chr 12-R

CAAAGAGTGATAAAGATTTCGTTATTGGGTTCATTGCTCTAGAGTCAATATGTTTTTGTTATT
GTTGAAGAATAGAATATTTTTATGTTTAGGTGATTTTAGTGGTGATTTTTCTGTAATATTGGC
ATAAGTGTATTTAAATTGAGTGGTTAGTATATGGTGCAAAAGTAATATAACGTATGTATTAAG
AGCATTTTTACAATATTCGAGGCCACTGAATGAGATATAGATATTAAAATGTGGATAATCAT
GGGATTTATGGGTAAATGGCACAGAGTATAGACCGCTGAGGCAAGTGCCGTGCATAATGA
TGTGAGTGCATTTGGCACTGATTTAGAGAGAGATGGGCCATGGAGTGGAGTGGAATATGA
GAGTAGGGTAAGTTGAGATGGTATATACTGTAGTATCCGTGTGCGTATGACATATCAGTAT
ACAAGTGAAGGTGAGTGTGGCAAGTGGTGGTGATGGTATAGAGTGATAGGGTAAGTATAT
GTGTATTGTTTACGATTATTTGTTAACGTTTCAATATGGAGGGTAGAACAACAGTACAGTGA
GTAGGACATGGTGGATGGTAGGGTAATAGTAGGGTAATGGTAGTGGAGTTGGATATGGGT
AATTGGAGGGTAACGGTTATGATGGGCGGTGGATGGTAGTAGTAAGTAGAGAGATGGATG
GTGGTTGGAGTTGTAGAATGGAATGGAACAGGGTAACGAGTGGGGAGGTAGGGTAATGGA
GGGTAAGTTGTGAGAAGGTTGATTGGT

Chr 15-L

TAGCAAAGAGTGATAAAGATTTCGTTATTGGGTTCATTGCTCTAGAGTCAATATGTTTTTGTT
ATTGTTGAAGAATAGAATATTTTTATGTTTAGGTGATTTTAGTGGTGATTTTTCTGTAATATTG
GCATAAGTGTATTTAAATTGAGTGGTTAGTATATGGTGCAAAAGTAATATAACGTATGTATTA
AGAGCATTTTTACAATATTCGAGGCCACTGAATGAGATATAGATATTAAAATGTGGATAATC
ATGGGATTTATGGGTAAATGGCACAGAGTATAGACCGCTGAGGCAAGTGCCGTGCATAAT
GATGTGAGGTGCATTTGGCACTGATTTAGAGAGAGATGGGCCATGGAGTGGAGTGGAATA
TGAGAGTAGGGTAAGTTGAGATGGTATATACTGTAGTATCCGTGTGCGTATGACATATCAG
TATACAAGTGAAGGTGAGTGTGGCAAGTGGTGGTGATGGTATAGAGTGATAGGGTAAGTAT
ATGTGTATTGTTTACGATCATTTGTTAGCGTTTCAATATGGTGGGTAGAACAACAGTATAGT
GAGTACCAGATGATGGATGGTAGAGGAATGGCAGGGTAAGTGGCAGTGGAGTAGGATATG
GGTAGTTGGAGGGTAACGGTTATGGTGGACGGTGGGTTGGTGGTAGGAAGTAGAGATGT
GGATCGTGGTTCGCTGTGGTATGGTTAAATGGGGCAGGGTAACGAGTGGGGGAGGTAAG
GTAATGGAGGGTAAGTTTGGA

Chr 12-R

AAGAGTGATAAAGATTTCGTTATTGGGTTCATTGCTCTAGAGTCAATATGTTTTTGTTATTGT
TGAAGAATAGAATATTTTTATGTTTAGGTGATTTTAGTGGTGATTTTTCTGTAATATTGGCAT
AAGTGTATTTAAATTGAGTGGTTAGTATATGGTGCAAAAGTAATATAACGTATGTATTAAGA
GCATTTTTACAATATTCGAGGCCACTGAATGAGATATAGATATTAAAATGTGGATAATCATG
GGATTTATGGGTAAATGGCACAGAGTATAGACCGCTGAGGCAAGTGCCGTGCATAATGAT
GTGAGTGCATTTGGCACTGATTTAGAGAGAGATGGGCCATGGAGTGGAGTGGAATATGAG
AGTAGGGTAAGTTGAGATGGTATATACTGTAGTATCCGTGTGCGTATGACATATCAGTATAC
AAGTGAAGGTGAGTGTGGCAAGTGGTGGTGATGGTATAGAGTGATAGGGTAAGTATATGT
GTATTGTTTACGATCATTTGTTAACGTTTCAATATGGTGGGTAGAACAACAGTATGGTGAGT
AGTAGATGGGAGATGGTAGAGGAATGGCAGGGTAAGTGGTGGCGGAGTTGGATATGGGT
AATTGGAGGGTAACGGTTATGGTGGACGGTGGGTTGGTGGTAGGAAGTAGAGAGGTGGAT
GGTAGTTGGGAGTGGTATAGTTGAATGAGACAGGGTAACGAGTGGGGAGTAGGGCAATTG
GAGGGTAAGTTGAGAGACAGGTTGATCAGGGTTAGAGAGGGAGTGTTAGGGTTAGGTGTG
TGTGTGTGTGTGTGGGTGTGGTGTGTGGGTGTGTGGGTGTGGGTGGTGGGTGTGGGTGT
GGGTGTGTGGGTG

Chr 14-R

GCAAAGAGTGATAAAGATTTCGTTATTGGGTTCATTGCTCTAGAGTCAATATGTTTTTGTTAT
TGTTGAAGAATAAGCGTATTTTTGTCTTCTCTCTTTAGGTGATTTTAGTGGTGATTTTTCTGT
AATATTGGCATAAGTGTATTTAAATTGAGTGGTTAGTATATGGTGCAAAAGTAATATAACGTA
TGTATTAAGAGCATTTTTACAATATTCGAGGCCACTGAATGAGATATAGATATTAAAATGTG
GATAATCATGGGATTTATGGGTAAATGGCACAGAGTATAGACCGCTGAGGCAAGTGCCGT
GCATAATGATGTGAGTGCATTTGGCACTGATTTAGAGAGAGATGGGCCATGGAGTGGAGT
GGAGATGAGAGTAAGGGGAATGATATGGTATATACTGTAGCATCCGTGTGCGTATGGCATA
TCAGTATACAAGTGAAGGTGAGTATGGCATGTGATGTGTGGTGGTATAAAGTGGTAGGGTA
AGTATATGTGTATTATTTACGATCATTTGTTAACGTTTCAATATGGAGGGTATAAATAGTACA
GTGAAGTAGACATGGTGGATGGTAGGGTAGTAGGGTACTGGTGAGGTGGAGTTGGAGATG
GGTAATTGGAGGGTAACGGTTATGGTGGACGGTGGATGGTAGTAGTAAGTAGAAGAATGG
ATGGTGGTTGGGAGTGGTATAATGAAATGGGACAGGTAACGAGTGGGGAGGTAGGGTAAT
GGAGGGTACGTTAAGAGACAGGTTTATCAGGGTTGGATTAGAATAGGGTTAGGGTAGTGTT
AGGGTAGTGTTAGGGTAGTGTGGTGTGGTGTGTGGGTGTGGGTGTGGGTGTGTGTGTGG
GTGTGGTGTGTGGGTGTGGGGTGTGTGTGGGGTGTGGTGTGTGTGTGGGTGTGGTGTGT
GGGGTGTGGGTGTGGTGTGGTGTGGGGTGTGGGTGTGGTGTGGGTGTGGGTGTGGGTG
TGTGGGTGTGGGTGTGGTGTGTGGGTGTGTGTGGGCGTGGTGTGGGTGTGGTGTGGTGT
GGGTGTGGTGTGGGTGTGGTGTGGGTGTGTGGGTGTGGTGTGTGGGGGTGTGGTGTGG
GTGTGGGTGTGGG

Chr 5-R

GGGAGTGATAAAGATTTCGTTATTGGGTTCATTGCTCTAGAGTCAATATGTTTTTGTTATTGT
TGAAGAATAGAATATTTTTATGTTTAGGTGATTTTAGTGGTGATTTTTCTGTAATATTGGCAT
AAGTGTATTTAAATTGAGTGGTTAGTATATGGTGCAAAAGTAATATAACGTATGTATTAAGA
GCATTTTTACAATATTCGAGGCCACTGAATGAGATATAGATATTAAAATGTGGATAATCATG
GGATTTATGGGTAAATGGCACAGAGTATAGACCGCTGAGGCAAGTGCCGTGCATAATGAT
GTGAGTGCATTTGGCACTGATTTAGAGAGAGATGGGCCATGGAGTGGAGTGGAATATGAG
AGTAGGGTAAGTTGAGATGGTATATACTGTAGTATCCGTGTGCGTATGACATATCAGTATAC
AAGTGAAGGTGAGTGTGGCAAGTGGTGGTGATGGTATAGAGTGATAGGGTAAGTATATGT
GTATTGTTTACGATCATTTGTTAACGTTTCAATATGGTGGTAGAACAACAGTATAGTGAGTA
GGACATGGTGGATGGTAGGGTAATGGTAGGGTAAGTGGTGGTGGAGTTGGATGAGTGGG

Chr 3-R

GGAGTGATAAAGATTTCGTTATTGGGTTCATTGCTCTAGAGTCAATATGTTTTTGTTATTGTT
AGAATAGAATATTTTTATGTTTAGGTGATTTTAGTGGTGATTTTTCGTAATATTGGCATAAGT
GTATTTAAATTGAGTGGTTAGTATATGGTGCAAAAGTAATATAACGTATGTATTAAGAGCATT
TTTAACATATTTTGAGGCCACTGAATGAGATATAGATATTAAAATGTGGATAATCATGGGATT
TATGGGTAAATGGCACAGAGTATAGACCGCTGAGGCAAGTGCCGTGCATAATGATGTGAG
TGCATTTGGCACTGATTTAGAGAGAGATGGGCCATGGAGTGGAGTGAAATATGAGAGAGG
GGTAGTTTATATGGTATATACTGTAGTATCCGTGTGCGTATGACATATCAGTATACAAGTGA
AGGTGAGTGTGGCAAGTGGTGGTGATGGTATAGAGTGATAGGGTAAGTATGTATGTATTAT
TTACGATCATTTGTTAACGTTTCAATATGGTGGGTGAACAACAGTACAGTGAGTAGGACATG
GTGGATGGTAGGGTAATAGTAGGGTAAGTGGTGGTGGAGTTGGATATGGGTAATTGGAGG
GAACGGTTATGATGGGCGGTGGATGTAGAGAGAAGAGGATGGATGGTGGTTGGAGT

Chr 12-R

CATGGCAAAGAGTGATAAAGATTTCGTTATTGGGTTCATTGCTCTAGAGTCAATATGTTTTT
GTTATTGTTGAAGAATAGAATATTTTTATGTTTAGGTGATTTTAGTGGTGATTTTTCTGTAATA
TTGGCATAAGTGTATTTAAATTGAGTGGTTAGTATATGGTGCAAAAGTAATATAACGTATGT
ATTAAGAGCATTTTTACAAGTAACGTGAGGCCACTGAATGAGATATAGATATTAAAATGTGG
ATAATCATGGGATTTATGGGTAAATGGCACAGAGTATAGACCGCTGAGGCAAGTGCCGTG
CATAATGATGTGAGTGCATTTGGCACTGATTTAGAGAGAGATGGGCCATGGAGTGGAGTG
GAATATGAGAGTAGGGTAAGTTGAGATGGTATATACTGTAGTATCCGTGTGCGTATGACAT
ATCAGTATACAAGTACAAGGTGAGTGTGGCAAGTGGTGGTGATGGTATAGAGTGATAGGG
TAAGTATATGTGTATTGTTTACGATCATTTGTTAACGTTTCAATATGGTGGGTAGAACAACA
GTATGGTGAGTAGTAGATGGGAGATGGTAGAGGAATGGCAGGGTAAGTGGTGGCGGAGT
TGGATATGGGTAATTGGAGGGTAACGGTTATGGTGGACGGTGGGTTGGTGGT

Chr 7-L

AAAGAGTGATAAAGATTTCGTTATTGGGTTCATTGCTCTAGAGTCAATATGTTTTTGTTATTG
TTGAAGAATAGAATATTTTTATGTTTAGGTGATTTTAGTGGTGATTTTTCTGTAATATTGGCA
TAAGTGTATTTAAATTGAGTGGTTAGTATATGGTGCAAAAGTAATATAACGTATGTATTAAGA
GCATTTTTACAATATTCGAGGCCACTGAATGAGATATAGATATTAAAATGTGGATAATCATG
GGATTTATGGGTAAATGGCACAGAGTATAGACCGCTGAGGCAAGTGCCGTGCATAATGAT
GTGAGTGCATTTGGCACTGATTTAGAGAGAGATGGGCCATGGAGTGGAGTGGAATATGAG
AGTAGGGTAAGTTGAGATGGTATATACTGTAGTATCCGTGTGCGTATGACATATCAGTATAC
AAGTGAAGGTGAGTGTGGCAAGTGGTGGTGATGGTATAGAGTGATAGGGTAAGTATATGT
GTATTGTTTACGATTATTTGTTAACGTTTCAATATGGAGGGTAGAACAACAGTACAGTGAGT
AGGACATGGTGGATGGTAGGGTAATAGTAGGGTAATGGTAGTGGAGTTGGATATGGGTAA
TTGGAACGGGAACGGTTATGATGGGCGGTGGATGGTAGTAGTAAGTAGAGAGAGTACGAT
GGTGGTTGGAGTTGTAGAATGGAATGGAACAGGGTAACGAGTGGGAGGTAGGGTAATGGA
GGGTAAGTTGTGAGAAGGTTGATCTGGGTTAGAATAGGGTTAGGGTAGTGTTAGGGTAGT
GTGTGGGTGTGGGTGTGGTGTGTGGTGTGGGTGTGGTGTGTGTGGGTGTGGTGTGTGTG
TGTGGGTGTGGTGTGG

Chr 15-L

GTGCAAAGAGTGATAAAGATTTCGTTATTGGGTTCATTGCTCTAGAGTCAATATGTTTTTGT
TATTGTTGAAGAATAGAATATTTTTATGTTTAGGTGATTTTAGTGGTGATTTTTCTGTAATATT
GGCATAAGTGTATTTAAATTGAGTGGTTAGTATATGGTGCAAAAGTAATATAACGTATGTAT
TAAGAGCATTTTTACAATATTCGAGGCCACTGAATGAGATATAGATATTAAAATGTGGATAA
TCATGGGATTTATGGGTAAATGGCACAGAGTATAGACCGCTGAGGCAAGTGCCGTGCATA
ATGATGTGAGTGCATTTGGCACTGATTTAGAGAGAAGATGGGCCATGGAGTGGAGTGGAA
TATGAGAGTAGGGTAAGTTGAGATGGTATATACTGTAGTATCCATGTGCGTATGACATATCA

GTATACAAGTGAAGGTGAGTGTGGCAAGTGGTGGTGATGGTATAGAGTGATAGGGTAAGT
ATATGTGTATTGTTTACGATCATTTGTTAGCGTTTCAATATGGTGGGTAGAACAACAGTATA
GTGAGTACCAGATGGTGGATGGTGGATGAA

Chr 14-R

CATCTATGCTTGCTGAATTGTCTTCCAAGGGTTCTCTAGCACACGGTGAATATACTAAGGGT
ACCGTTGATATTGCAAAGAGTGATAAAGATTTCGTTATTGGGTTCATTGCTCTAGAGTCAAT
ATGTTTTTGTTATTGTTGAAGAATAGAATATTTTTATGTTTAGGTGATTTTAGTGGTGATTTTT
CTGTAATATTGGCATAAGTGTATTTAAATTGAGTGGTTAGTATATGGTGCAAAAGTAATATAA
CGTATGTATTAAGAGCATTTTTACAATATTCGAGGCCACTGAATGAGATATAGATATTAAAAT
GTGGATAATCATGGGATTTATGGGTAAATGGCACAGAGTATAGACCGCTGAGGCAAGTGC
CGTGCATAATGATGTGAGTGCATTTGGCACTGATTTAGAGAGAGATGGGCCATGGAGTGG
AGTGGAATATGTGAGAGTAGGGTAAGTTGAGATGGTATATACTGTAGTATCCGTGTGCGTA
TGACATATCAGTATACAAGTGAAGGTGAGTGTGGCAAGTGGTGGTGATGGTATAGAGTGAT
AGGGTAAGTATATGTGTATTGTTTACGATCATTTGTTAACGTTTCAATATGGTGGGTGCAAC
AGTATAGTGAGTAGCAGATGGGGGATGGTAGGGTAATGGCAGGGTAAGTGGTAGTGGGG
TTGGATATGGGTAATTGGAGGGTAACGGTTATGGTGGGCGGTGGTTAGTGGTAAGTAGAG
AGATGGATGGTGGTTGGAGTTGTAGAATGGAATGGAACAGGGTAACGAGTGGGGAGGTAG
GGTAATGGAGGGTACGTTAAGAGACAGGTTTATCAGGGTTGGATTAGAATAGGGTTAGGG
TAGTGTTAGGGTAGTGTTAGGGTAGTGTGTGGGTGTGGTGTGTGTGGGTGTGTG

Chr 3-R

TTGCAAAGAGTGATAAAGATTTCGTTATTGGGTTCATTGCTCTAGAGTCAATATGTTTTTGTT
ATTGTTGAAGAATAGAATATTTTTATGTTTAGGTGATTTTAGTGGTGATTTTTCTGTAATATTG
GCATAAGTGTATTTAAATTGAGTGGTTAGTATATGGTGCAAAAATAACGTATGTATTAAGAG
CATTTTTACAATATTCGAGGCCACTGAATGAGATATAGATATTAAAATGTGGATAATCATGG
GATTTATGGGTAAATGGCACAGAGTATAGACCGCTGAGGCAAGTGCCGTACATAATGATGT
GAGTGCATTTGGCACTGATTTAGAGAGAGATGGGCCATGGAGTGGAGTGGAATATGAGAG
TAGGGTAAGTTGAGATGGCATATACTGTAGTATCCGTGTGCGTATGACATATCAGTATACAA
GTGAAGGTGAGTGTGGCAAGTGGTGGTGATGGTATAGAGTGATAGGGTAAGTATATGTGT
ATTGTTTACGATTATTTGTTAACGTTTCAACATGGAGGGTAGAACAACAGTACAGTGAGTAG
GACATGGTGGATGGTAGGGTAATGGCAGGGTAATGGTAGTAGAGTTGGATTTGGGTAATT
GGAGGGTAACGGTTATGATGGGCGGTGGATGGTAGTAGTAAGTAGAGAGATGGATGGTG
GTTGGGTGTGGATGGTTGAGTGGGGCAGGGTAACGAGTGGAGAGGTAGGGTAATGGAGG
GTAAGTTTGGAGACAGGTTGGACAGGGTTAGATTAGGGTAGTGTTGTGTGTGTGTGGGTG
GTGTGTGGGTGTGGTGTGGTGTGTGGGTGTGTGTGGGTGTGGTGTGTGTGGGTGTGTGG
GTGTGGTGTGGTGTGTGTG

Chr 7-L

GCAAAGAGTGATAAAGATTTCGTTATTGGGTTCATTGCTCTAGAGTCAATATGTTTTTGTTAT
TGTTGAAGAATAGAATATTTTTATGTTTAGGTGATTTTAGTGGTGATTTTTCTGTAATATTGG
CATAAGTGTATTTAAATTGAGTGGTTAGTATATGGTGCAAAAGTAATATAACGTATGTATTAA
GAGCATTTTTACAATATTCGAGGCCACTGAATGAGATATAGATATTAAAATGTGGATAATCA
TGGGATTTATGGGTAAATGGCACAGAGTATAGACCGCTGAGGCAAGTGCCGTACATAATGA
TGTGAGTGCATTTGGCACTGATTTAGAGAGAGATGGGCCATGGAGTGGAGTGGAATATGA
GAGTAGGGTAAGTTGAGATGGTATATACTGTAGTATCCGTGTGCGTATGACATATCAGTAT
ACAAGTGAAGGTGAGTGTGGCAAGTGGTGGTGATGGTATAGAGTGATAGGGTAAGTATAT
GTGTATTGTTTACGATTATTTGTTAACGTTTCAATATGGAGGGTAGAACAACAGTACAGTGA
GTAGGACATGGTGGATGGTAGGGTAATAGTAGGGTAATGGTAGTGGAGTTGGATATGGGT
AATTGGAGGGTAACGGTTATGATGGGCGGTGGATGGTAGTAAGTAGAGAGATGGATGGTG

GTTGGAGTTGTAGAATGGAATGGAACAGGGTAACGAGTGGGAGGTAGGGTAATGGAGGGT
AAGTTGTGAGAAGGTTGATCTGGGTTAGAATAGGGTTAGGGTAGTGTTAGGGTAGTGTT

Chr 1-L

ATTGAAGAGTGATAAAGATTTCGTTATTGGGTTCATTGCTCTAGAGTCAATATGTTTTTGTTA
TTGTTGAAGAATAGAATATTTTTATGTTTAGGTGATTTTAGTGGTGATTTTTCTGTAATATTG
GCATAAGTGTATTTAAATTGAGTGGTTAGTATATGGTGCAAAAGTAATATAACGTATGTATTA
AGAGCATTTTTACAATATTCGAGGCCACTGAATGAGATATAGATATTAAAATGTGGATAATC
ATGGGATTTATGGGTAAATGGCACAGAGTATAGACCGCTGAGGAAGTGCCGTGCATAATG
ATGTGAGTGCATTTGGCACTGATTTAGAGAGAGATGGGCCATGGAGTGGAGTGGAATATG
AGAGTAGGGTAAGTTGAGATGGTATATACTGTAGTATCCGTGTGCGTATGACATATCAGTA
TACAAGTGAAGGTGAGTGTGGCAAGTGGTGGTGATGGTATAGAGTGATAGGGTAAGTATAT
GTGTATTGTTTACGATCATTTGTTAGCGTTTCAATATGGTGGGTAGAAGAACAGTATGGTGA
GTAGGTCATGGTGGATGGTAGGGTAATGGTAGGGTAAGTGGCAGTGGGTTGGATATGGGT
AATTGGAGGGTAACGGTGGGTGAGTGGTAGTAAGTAGAGGGATGGATGGTGGTTCGGT

Chr 11-R

TTGCAAAGAGTGATAAAGATTTCGTTATTGGGTTCATTGCTCTAGAGTCAATATGTTTTTGTT
ATTGTTGAAGAATAGAATATTTTTATGTTTAGGTGATTTTAGTGGTGATTTTTCTGTAATATTG
GCATAAGTGTATTTAAATTGAGTGGTTAGTATATGGTGCAAAAGTAATATAACGTATGTATTA
AGAGCATTTTTACAAATATTCGAGCCCACTGAATGAGATATAGATATTAAAATGTGGATAAT
CATGGGATTTATGGGTAAATGGCACAGAGTATAGACCGCTGAGGCAAGTGCCGTGCATAA
TGATGTGTGTGAGTGCATTTGGCACTGATTTAGGGAGAGATGGGCCATGGAGTGGAGTGG
AATATGAGAGTAGGGTAAGTTGAGATGGTATATACTGTAGTATCCGTGTGCGTATGACATAT
CAGTATACAAGTGAAGGTGAGTGTGGCAAGTGGTGGTGATGGTATAGAGTGATAGGGTAA
GTATATGTGTATTGTTTACGATCATTTGTTAACGTTTCATATGGTGGGTAGAACAACAGTAT
GGTGAGTAACAG

Chr 9-R

TAGCAAAGAGTGATAAAGATTTCGTTATTGGGTTCATTGCTCTAGAGTCAATATGTTTTTGTT
ATTGTTGAAGAATAGAATATTTTTATGTTTAGGTGATTTTAGTGGTGATTTTTCTGAATATTG
GCATAAGTGTATTTAAATTGAGTGGTTAGTATATGGTGCAAAAGTAATATAACGTATGTATTA
AGAGCATTTTTACAATATTCGAGGCCACTGAAGAGCATATAGATATTAAAGTTGCCGACAAT
CGTGGGCTTTATGGGTAAATGGCACAGGGTATAGACCGCTGAGGCAAGTGCCGTGCATAA
TGATGTGAGTGCATCTAGTACTGATAAAGTGAGAGATGGGCCATGGAGTGGAACGTGAAG
AGGGTAAGTTTGAGAGTGGTATACTGTAGCATCTGTGTGCGTATGTCATCTCAATATACAA
GTGATGGTGAGTATGGCATGTGGTGGTGGGATTAAGAGCGGTAGGGTAAGTATGTGTGTG

Chr 15-L

AGCAAAGAGTGATAAAGATTTCGTTATTGGGTTCATTGCTCTAGAGTCAATATGTTTTTGTTA
TTGTTGAAGAATAGAATATTTTTATGTTTAGGTGATTTTAGTGGTGATTTTTCTGTAATATTG
GCATAAGTGTATTTAAATTGAGTGGTTAGTATATGGTGCAAAAGTAATATAACGTATGTATTA
AGAGCATTTTTACAATATTCGAGGCCACTGAATGAGATATAGATATTAAAATGTGGATAATC
ATGGGATTTATGGGTAAATGGCACAGAGTATAGACCGCTGAGGCAAGTGCCGTGCATAAT
GATGTGAGTGCATTTGGCACTGATTTAGAGAGAGATGGGCCATGGAGTGGAGTGGAATAT
GAGAGTAGGGTAAGTTGAAGATGGTATATACTGTAGTATCCGTGTGCGTATGACATATCAG
TATACAAGTGAAGGTGAGTGTGGCAAGTGGTGGTGATGGTATAGAGTGATAGGGTAAGTAT
ATGTGTATTGTTTACGATCATTTGTTAGCGTTTCAATATGGTGGGTAGAACAACAGTATAGT

GAGTACCAGATGATGGATGGTAGAGGAATGGCAGGGTAAGTGGCAGTGGAGTAGGATATG
GGTAGTTGGTAGTTATGGTGGACGGTGGGTTGGTGGTAGGAAGTAGAGATGTGGATCGTT

Chr 3-R

CCAAGAGTGATAAAGATTTCGTTATTGGGTTCATTGCTCTAGAGTCAATATGTTTTTGTTATT
GTTGAAGAATAGAATATTTTTATGTTTAGGTGATTTTAGTGGTGATTTTTGGTAATATTGCAT
AAGTGTATTTAAATTGTTGTTAGTATATGGTGCAAAAGTAATATAACGTATGTATTAGTAGTA
TTTTGGATAGATTCGAGGCCACTGAATGAGATATAGATATTAAAATGTGGATAATCATGGGA
TTTATGGGTAAATGGCACAGAGTATAGACCGCTGAGGCAAGCGCCGTGCATAATGATGTG
AGTGCATTTGGCACTGATTTAGAGAGAGAGATGGGCCATGGAGTGGAGTGGAATATGAGA
GTAGGGTAAGTTGAGATGGTATATACTGTAGTATCCGTGTGCGTACTACATATCGTATAGTA
TACAAGTGAAGGTGAGTGTGGCAAGTGGTGGTGATGGTATAGAGTGATAGAGGTAAGTAT
ATGTGTATTATTTACGATCATTTGTTAACGTTTCAATATGGTGGGTGAGAATACAGTGAGTA
GGACATGGTGGATGGGCAGGGAATAGTAGGGTAAGTGGTGGTGGAGTTGGATATGGGTA
ATTGGAGGGTAACGGTTATGATGGGCGGTGGATGGTGGTAGTAAGTAGAGAGATGGATGG
TGGTTGGGAGTGGTATGGTTGAGTGGGGCAGGGTAACGAGTGGGAGGTAGGGTAATGTG
AGGGTAGGTTTGGAGACAGGTAAAATCAGGGTTAGAATAGGTAGTGTTAGTGAGTGTGT

Chr 8-R

ACAAAGAGTGATAAAGATTTCGTTATTGGGTTCATTGCTCTAGAGTCAATATGTTTTTGTTAT
TGTTGAAGAATAGAATATTTTTATGTTTAGGTGATTTTAGTGGTGATTTTTCTGTAATATTGG
CATAAGTGTATTTAAATTGAGTGGTTAGTATATGGTGCAAAAGTAATATAACGTATGTATTAA
GAGCATTTTTACAATATTCGAGGCCACTGAATGAGATATAGATATTAAAATGTGGATAATCA
TGGGATTTATGGTATGGGCACGGAGTATAGACCGCTGAGGCAAGTGCCGTGCATAATGAT
GTGAGTGCATTTGGCACTGATTTAGAGAGAGATGGGCCATGGAGTGGAGTGGAATATGAG
AGTAGGGTAAGTTGAGATGGTATATACTGTAGTATCCGTGTGCGTATGACATATCAGTATAC
AAGTGAAGGTGAGTGTGGCAAGTGGTGGTGATGGTATAGAGTGATAGGGTAAGTATATGT
GTATTATTTACGATTATTTGTTAACGTTTCAACATGGAGGGTAGAACAACAGTACAGTGAGT
AGGACATT

Chr 13-R

AGCAAAGAGTGATAAAGATTTCGTTATTGGGTTCATTGCTCTAGAGTCAATATGTTTTTGTTA
TTGTTGAAGAATAGAATATTTTTATGTTTAGGTGATTTTAGTGGTGATTTTTCTGTAATATTG
GCATAAGTGTATTTAAATTGAGTGGTTAGTATATGGTGCAAAAGTAATATAACGTATGTATTA
AGAGCATTTTTACAATATTCGAGGCCACTGAATGAGATATAGATATTAAAATGTGGATAATC
ATGGGATTTATGGGTAAATGGCACAGAGTATAGACCGCTGAGGCAAGTGCCGTGCATAAT
GATGTGAGTGCATTTGGCACTGATTTAGAGAGAGATGGGCCATGGAGTGGAGTGGAATAT
GAGAGTAGGGTAAGTTGAGATGGTATATACTGTAGTATCCGTGTGCGTATGACATATCAGT
ATACAAGTGAAGGTGAGTGTGGCAAGTGGTGGTGATGGTATAGAGTGATAGGGTAAGTAT
ATGTGTATTGTTTACGATCATTTGTTAACGTTTCAATATGGTAGGTAGAAGAACAGTATGGT
GAGTAGCAGATGGTGGATGGTAGAAGGTATACAGGTAAGTG

Chr 3-R

CAAAGAGTGATAAAGATTTCGTTATTGGGTTCATTGCTCTAGAGTCAATATGTTTTTGTTATT
GTTGAAGAATAGAATATTTTTATGTTTAGGTGATTTTAGTGGTGATTTTTCTGTAAAATATTG
CATAAGTGTATTTAAATTGAGTGGTTAGTATATGGTGCAAAAGTAATATAACGTATGTATTAA
GAGCATTTTTACAATATTCGAGGCCACTGAATGAGATATAGATATTAAAATGTGGATAATCA
TGGGATTTATGGGTAAATGGCACAGAGTATAGACCGCTGAGGCAAGTGCCGTGCATAATG

ATGTGAGTGCATTTGGCACTGATTTAGAGAGAGATGGGCCATGGAGTGGAGTGGAATATG
AGAGTAGGGTAAGTTGAGATGGTATATACTGTAGTATCCGTGTGCGTATGACATATCAGTA
TACAAGTGAAGGTGAGTATGGCATGTGGGGGTGGTATAGAGTGGTAGGGTAAGTATGTAT
GTATTATTTACGATCATTTGTTAACGTTTCGATATGGTGGGTGAACAACAGTACAGTGAGTA
GGACATGGTGGATGGTAGGGTAATAGTAGGGTAAGTGGTGGTGGAGTTGGATATGGGTAA
TTGGAGGGTAACGGTTATGATGGGCGGTGGACGGCGGT

Chr 3-R

GCAAAGAGTGATAAAGATTTCGTTATTGGGTTCATTGCTCTAGAGTCAATATGTTTTTGTTAT
TGTTGAAGAATAGAATATTTTTATGTTTAGGTGATTTTAGTGGTGATTTTTCTGTAATATTGG
CATAAGTGTATTTAAATTGAGTGGTTAGTATATGGTGCAAAAGTAATATAACGTATGTATTAA
GAGCATTTTTACAATATTCGAGGCCACTGAATGAGATATAGATATTAAAATGTGGATAATCA
TGGGATTTATGGGTAAATGGCACAGAGTATAGACCGCTGAGGCAAGTGCCGTGCATAATG
ATGTGAGTGCATTTGGCACTGATTTAGAGAGAGATGGGCCATGGAGTGGAGTGGAATATG
AGAGTAGGGTAAGTTGAGATGGTATATACTGTAGTATCCGTGTGCGTATGACATATCAGTA
TACAAGTGAAGGTGAGTGTGGCAAGTGGTGGTGATGGTATAGAGTGATAGGGTAAGTATTA
TGTGTATTGTTTACGATCATTTGTTAACGTTTCAATATGGTGGTAGAACAACAGTATAGTGA
GTAGGACATGGTGGATGGTAGGGTAATGGTAGGGTAAGTGGTGGTGGAGTTGGATATGGG
TAATTGGAGGGTAACGGTTATGGTGGACGGTAACTTGTGTGGTAGTAAGTAGAGAGATGGT
CTGTGGTTGGGAGTGGTATAGTTGAATGGGACAGGGTAACGACTGGGGAGGTAGGGTAAT
GGAGGGTAAGTTTGGAGACAGGTTGGTCAGGGTTAGAGTAGGGTAGCGTTAGGGTTAGG
GTTGTGTTAAGGGTGTGGGTGTGGTGTGTGGGTGTGGTGTGTGT

Chr 7-L

AAGTGATAAAGATTTCGTTATTGGGTTCATTGCTCTAGAGTCAATATGTTTTTGTTATTGTTG
AAGAATAGAATATTTTTATGTTTAGGTGATTTTAGTGGTGATTTTTCTGTAATATTGCATAAG
TGTATTTAAATTGAGTGGTTAGTATATGGTGCAAAAGTAATATAACGTATGTATTAAGAGCAT
TTTTACAATATTCGAGGCCACTGAATGAGATATAGATATTAAAATGTGGATAATCATGGGAT
TTATGGTATGGTACAGAGTATAGACCGCTGAGGCAAGTGCCGTGCATAATGATGTGAGTGC
ATTTTCCGGCACTGATTAGAACAGGGCCATGGAGTGGAGTGGAATATGAGAGTAGGGTAA
GTTGAGATGGTATATACTGTATCCGTGTGCGTATGACATATCAGTATACAAGTGAAGGTGA
GTGTGGCAAGTGGTGGTGATGGTATAGAGTGATAGGTAAGTATATGTGTATTGTTTACGAT
TATTTGTTAACGTTTCAATATGGAGGGTATAGGTATATAATAGGCGAGTAGGACATGGTGG
ATGGTAGGGTAATAGTAGGGTAATGGTAGTGGAGTTGGATACTGGTAATTGGAGGTAAACG
GTTATGATGGGCGGTGGATGGTAGTAGTAGTAGTAGAGATGGGATGGTGGTTGGAGTTGT
AGAAAATGGATGGTAACAGGGTAACGAGTGGGAGGTAGGGTAATGGAGGTAAGTTGTGAG
AAGGTTGATCTGGGTTAGAATAGGGTTAGGGTAGTGTTAGGGTAGTGTGTGGGTGTGGTG
TGGGTGTGGTGTGGGTGTGGGTGTGGTGTGGGTGTGGTGTGGGTGTGGTGTGGGTGTGT

Chr 5-R

AGCAAAGAGTGATAAAGATTTCGTTATTGGGTTCATTGCTCTAGAGTCAATATGTTTTTGTTA
TTGTTGCAGAATAGAATATTTTTATGTTTAGGTGATTTTAGTGGTGATTTTTCTGTAATATTG
GCATAAGTGTATTTAAATTGAGTGGTTAGTATATGGTGCAAAAGTAATATAACGTATGTATTA
AGAAGCATTTTTACAATATTCGAGGCCACTGAATGAGATATAGATATTAAAATGTGGATAAT
CATGGGATTTATGGGTAAATGGCACAGGGTATAGACCGCTGAGGTAGTGCGGTGCATAAT
GATGTGAGTGCATCTAGTACTGATAAAGTGAGAGATGGGCCATGGAGTGGAATGTGAAAG
TAGGGGAGAGTTTTAATAGTGGTATACTGTAGCATCTGTGTGCGTATGTCATCTCAATATAC
AAGTGATGGTGAGTATGGCATGTGGTGGTGGGATTAGAGTGGTAGGGTAAGTATGTGTGT

ATTATTTACGATCATTTGTTAACGTTTCAATATGGTGGTAGAACAACAGTATAGTGAGTAGG
ACATGGTGGATGGTAGGGTAATGGTAGGGTAAGTGGTGGTGGA

Chr 11-R

GGCAAAGAGTGATAAAGATTTCGTTATTGGGTTCATTGCTCTAGAGTCAATATGTTTTTGTT
ATTGTTGAAGAATAGAATATTTTTATGTTTAGGTGATTTTAGTGGTGATTTTTCTGTAATATTG
GCATAAGTGTATTTAAATTGAGTGGTTAGTATATGGTGCAAAAGTAATATAACGTATGTATTA
AGAGCATTTTTACAATATTCGAGGCCACTGAATGAGATATAGATATTAAAATGTGGATAATC
ATGGGATTTATGGGTAAATGGCACAGAGTATAGACCGCTGAGGCAAGTGCCGTGCATAAT
GATGTGAGTGCATTTGGCACTGATTTAGAGAGAGATGGGCCATGGAGTGGAGTGGAATAT
GAGAGTAGGGTAAGTTGAGATGGTATATACTGTAGTATCCGTGTGCGTATGACATATCAGT
ATACAAGTGAAGGTGAGTGTGGCAAGTGGTGGTGATGGTATAGAGTGATAGGGTAAGTAT
ATGTGTATTGTTTACGATCATTTGTTAACGTTTCATATGGTGGGTAGAACAACAGTATGGTG
AGTAACAGATGGCTGATGGTAGGGGAATGGC

Chr 7-R

ATCATTGCAAAGAGTGATAAAGATTTCGTTATTGGGTTCATTGCTCTAGAGTCAATATGTTTT
TGTTATTGTTGAAGAATAGAATATTTTTATGTTTAGGTGATTTTAGTGGTGATTTTTCTGTAAT
ATTGGCATAAGTGTATTTAAATTGAGTGGTTAGTATATGGTGCAAAAGTAATATAACGTATG
TATTAAGAGCATTTTTACAATATTCGAGGCCACTGAATGAGATATAGATATTAAAATGTGGAT
AATCATGGGATTTATGGGTAAATGGCACAGAGTATAGACCGCTGAGGCAAGTGCCGTGCA
TAATGATGTGAGTGCATTTGGCACTGATTTAGAGAGAGATGGGCCATGGAGTGGAGTGGA
ATATGAGAGTAGGGTAAGTTGAGATGGTATATACTGTAGCATCCGTGTGCGTATGCCGTAT
CAGTATACAAGTGAGGGTGAGTGTGGCATGTGGTGGTGGGATTAGAGTGGCAGGGTAAGT
ATGTGTATTATTTACGATTATTTGTTAACGTTTCAATATGGAGGGTAGAACAACAGTACAGT

Chr 2-L

TGCAAAGAGTGATAAAGATTTCGTTATTGGGTTCATTGCTCTAGAGTCAATATGTTTTTGTTA
TTGTTGAAAAATAGAATATTTTTATGTTTAGGTGATTTTAGTGGTGATTTTTCTGTAATATTGG
CATAAGTGTATTTAAATTGAGTGGTTAGTATATGGTGCAAAAGTAATATAACGTATGTATTAA
GAGCATTTTTACAATATTCGAGGCCACTGAATGAGATATAGATATTAAAATGTGGATAATCA
TGGGATTTATGGGTAAATGGCACAGAGTATAGACCGCTGAGGCAAGTGCCGTGCATAATG
ATGTGAGTGCATTTGGCACTGATTTAGAGAGAGATGGGCCATGGAGTGGAGTGGAATATG
AGAGTAGGGTAAGTTGAGACTGGTATATACTGTAGTATCCGTGTGCGTATGACATATCAGT
ATACAAGTGAAGGTGAGTGTGGCAAGTGGTGGTGATGGTATAGAGTGATAGGGTAAGTAT
ATGTGTATTGTTTACGATCATTTGTTAACGTTTCAATATGGAGGGTAGAACAACAGTATGGT
GAGTAGCAGATGGTGGATGGTAGAGTAATGGCAGGGTAAGTGGTAGTGAAGTTGAATATG
GGTAATTGGAGGGTAACGGTTATGGTGGACGGTGGTTAGTGGTAAGTAGAGAGATGGATG
GTGGCT

Chr 4-L

TTGCAAAGAGTGATAAAGATTTCGTTATTGGGTTCATTGCTTGAGAGTTGATATGTTTTTGTT
ATTGTTGAGTAATATATATTTTTATGTTTAGGTGATTTTAGTGGTGATTTTTCTGTAATATTGG
CATAAGTGTATTTAAATTGAGTGGTTAGAATATGGTGCAAAAGTAATATAACGTATGTATTAA
GTAGTATTTTAGAATATTCCAGGCCACTGAATGAGATATAGAGATCAGAAATGTGGATAATT
ATGGGATTTTATGGGTAAATGGCACAGAGTATAGACCGCTGAGGCAGTGCTGTGCATAATG
ATGTGAGTGCATTTGGCACTGATTTAGAGAGAGATGGGCCATGGAGTGGAGTGGAATATG
AGAGTAGAGTGAAGTTGAAGATGGTATATACTGTAGTATCCGTGTGCGTATGACATATCAG
TATACAAGTGAAGGTGAGTGTGGCAAGTGGTGGTGATGGTATAGAGTGATAGGGTAAGTAT
ATGTGTATTGTTTACGATCATTTGTTAACGTTTCAATATGGAGGGTAGAACAACAGTACAGT

GAGTAGGACATGGTGGATGGTAGGGTAATAGTAGGGTAAGTGGTAGTGGAGTTGGATATG
GGTAATTGGAGGGTAACGGTTATGGTGGACGGTGGTTAGTGGTAAGTAGAGAGATGGATG
GTGGTTGGGAGTGGATGGTTGAGTGGGGCAGGGTAACGAGTCGGGAGGTAGGGTAATGT
GAGGGTAGGTTTGGAGACAGGTAAAATCAGGGTTAGAATAGGGTAGTGTTAGGGGTAGTG
TGTGGTGTGTGGGTGTGGGTGTGGTGTGTGGGTGTGGGTGTGGTGTGGGTGTGGGTGTG
GTGTGGTGTGGTGTGTGGTGTGTGGGTGTGGGTGTGTGGGTGTGTGGGTGTGGGTGTGG
TGTGTGTGGGTGTGGTGTGGGTGTT

#### Chr 12-R

GCAAAGAGTGATAAAGATTTCGTTATTGGGTTCATTGCTCTAGAGTCAATATGTTTTTGTTAT
TGTTGAAGAATAGAATATTTTTATGTTTAGGTGATTTTAGTGGTGATTTTTCTGTAATATTGG
CATAAGTGTATTTAAATTGAGTGGTTAGTATATGGTGCAAAAGTAATATAACGTATGTATTAA
GAGCATTTTTACAATATTCGAGGCCACTGAATGAGATATAGATATTAAAATGTGGATAATCA
TGGGATTTATGGGTAAATGGCACAGAGTATGGACCGCTGAGGCAAGTGCCGTGCATAATG
ATGTGAGTGCATTTGGCACTGATTTAGAGAGAGATGGGCCATGGAGTGGAGTGGAATATG
AGAGTAGGGTAAGTTGAGATGGTATATACTGTAGCATCTGTGTGCGTATGTCATCTCAATAT
ACAAGTGATGGTGAGTATGGCATGTGGTGGTGGGATTAGAGTGGTAGGGTAAGTATGTGT
GTATTATTTACGATCATTTGTTAACGTTTCAATATGGTGGTAGAACAACAGTATAGTGAGTA
GGACATGGTGGATGGTAGGGTAATGGTAGGGTAAGTGGTGGTGGAGTTGGATATGGGTAA
TTGGAGGGAAACGGTTATGGTGGACGGTAACTTGTGTGGTAGTAAGTAGAGAGATGGATG
GTGGTTGGGAGTGGTATAGTTGAATGGGACAGGGTAACGACTGGGGAGGTAGGGTAATG
GAGGGTAAGTTTGGAGACAGGTTGGTCAGGGTTAGAGTAGGGTAGCGTTAGGGTTAGT

#### Chr 14-R

GCAAAGAGTGATAAAGATTTCGTTATTGGGTTCATTGCTCTAGAGTCAATATGTTTTTGTTAT
TGTTGAAGAATAGAATATTTTTTATGTTTAGGTGATTTTAGTGGTGATTTTTCTGTAATATTG
GCATAAGTGTATTTAAATTGAGTGGTTAGTATATGGTGCAAAAGTAATATAACGTATGTATTA
AGAGCATTTTTACAATATTCGAGGCCACTGAATGAGATATAGATATTAAAATGTGGATAATC
ATGGGATTTATGGGTAAATGGCACAGAGTATAGACCGCTGAGGCAAGTGCCGTGCATAAT
GATGTGAGTGCATTTGGCACTGATTTAGAGAGAGATGGGCCATGGAGTGGAGTGGAATAT
GAGAGTAGGGTAAGTTGAGATGGTATATACTGTAGTATCCGTGTGCGTATGACATATCAGT
ATACAAGTGAAGGTGAGTGTGGCAAGTGGTGGTGATGGTATAGAGTGATAGGGTAAGTAT
ATGTGTATTGTTTACGATCATTTGTTAACGTTTCAATATGGTGGGTGAACAACAGTATAGTG
AGTAGCAGATGGGGGATGGTAGGGT

#### Chr 2-L

CAAAGAGTGATAAAGATTTCGTTATTGGGTTCATTGCTCTAGAGTCAATATGTTTTTGTTATT
GTTGAAGAATAGAATATTTTTATGTTTAGGTGATTTTAGTGGTGATTTTTCTGTAATATTGGC
ATAAGTGTATTTAAATTGAGTGGTTAGTATATGGTGCAAAAGTAATATAACGTATGTATTAAG
AGCATTTTTACAATATTCGAGGCCACTGAATGAGATATAGATATTAAAATGTGGATAATCATA
GGATTTATGGGGTTGCACAGAGTATAGACCGCTGAGGCAAGTGCCGTGCATAATGATGTG
AGTGCATTTGGCACTGATTTAGAGAGAGATGGGCCATGGAGTGGAGTGGAATATGAGAGT
AGGGTAAGTTGAGATGGTATATACTGTAGTATCCGTGTGCGTATGACATATCAGTATACAA
GTGAAGGTGAGTATGGCATGTGATGTGTGGTGGGATTAGAGTGGTAGGGTAAGTATATGT
GTATTATTTACGATTATTTGTTAACGTTTCAATATGGGAGGGTAGAACAACAGTACAGTGAG
TAGGACATGGTGGATGGTAGGGTAATGGCAGGGTAAGTGGTAGTGGGGTTAAATATGGCT
AATTTAGGTAACGGTTATGGTGGACGGTTGATTGGTGGTAGTAAGTAGAGGGATGGATGGT

GGTTGGGAGTGGTATGGTTGAATGGGACAGGGTAACAAGTGGAGAGGTAGGGTAATGTGA
GGGTAAGTTGAGAGACAGGTTGGAAGGGTTGAAT

Chr 13-R
AAAGAGTGATAAAGATTTCGTTATTGGGTTCATTGCTCTAGAGTCAATATGTTTTTGTTATTG
TTGAAGAATAGAATATTTTTATGTTTAGGTGATTTTAGTGGTGATTTTTCTGTAATATTGGCA
TAAGTGTATTTAAATTGAGTGGTTAGTATATGGTGCAAAAGTAATATAACGTATGTATTAAGA
GCATTTTTACAATATTCGAGGCCACTGAATGAGATATAGATATTAAAATGTGGATAATCATG
GGATTTATGGGTAAATGGCACAGAGTATAGACCGCTGAGGCAAGTGCCGTGCATAATGAT
GTGAGTGCATTTGGCAATCATCGAGCAAGAGATGGGCCATGGAGTGGAGTGGAATATGAG
AGTAGGGTAAGTTGAGATGGTATATACTGTAGTATCCGTGTGCGTATGACATATCAGTATAC
AAGTGAAGGTGAGTGTGGCAAGTGGTGGTGATGGTATAGAGTGATAGGGTAAGTATATGT
GTATTGTTTACGATTATTTGTTAACGTTTCAATATGGAGGGTAGAACAACAGTACAGTGAGT
AGGACATGGTGACTGTAGGGTAATAGTAGGGTAATGGTAGTGGAGTTGGATATGGGTAATT
GGAGGGTAACGGTTATGGTGCACGATGGGTTGGTGGTAGCAAGTAGAGAGATGGATGGT
GGTTGGAGCGGTATGGTTGAAGGGGAT

Chr 9-R
GCAAAGAGTGATAAAGATTTCGTTATTGGGTTCATTGCTCTAGAGTCAATATGTTTTTGTTAT
TGTTGAAGAATAGAATATTTTTATGGCTTAGGTGATTTTAGTGGTGATTTTTCTGTAATATTG
GCATAAGTGTATTTAAATTGAGTGGTTAGTATATGGTGCAAAAGTAATATAACGTATGTATTA
AGAGCATTTTTACAATATTCGAGGCCACTGAATGAGATATAGATATTAAAATGTGGATAATC
ATGGGATTTATGGGTAAATGGCACAGAGTATAGACCGCTGAGGCAAGTGCCGTGCATAAT
GATGTGAGTGCATTTGGCACTGATTTAGAGAGAGATGGGCCATGGAGTGGAGTGGAATAT
GAGAGTAGGGTAAGTTGAGATGGTATATACTGTAGTATCCGTGTGCGTATGACATATCAGT
ATACAAGTGAAGGTGAGTGTGGCAAGTGGTGGTGATGGTATAGAGTGATAGGAAGTATAT
GTGTATTGTTTACGATCATTTGTTAACGTTTCAATATGGTGGGTAGAACAACAGTATAGTGA
GTAGCAGATGGTGGATGGTAGGGTAATGGTAGGGTAAGTGGCAGTGGGGTTGGATATGG
GTAATTGGAGGGTAACGGTTATGGTGGACGGTGGGTTGGTGGTAGTACGTAGAGAGATGG
ATTGTGGTTCGGAGTGGTAT

Chr 7-L
GTTATTGGGTTCATTGCTCTAGAGTCAATATGTTTTTGTTATTGTTGAAGAATAGAATATTTT
TATGTTTAGGTGATTTTAGTGGTGATTTTTCTGTAATATTGGCATAAGTGTATTTAAATTGAG
TGGTTAGTATATGGTGCAAAAGTAATATAACGTATGTATTAAGAGCATTTTTACAATATTCGA
GGCCACTGAATGAGATATAGATATTAAAATGTGGATAATCATGGGATTTATGGGTAAATGGC
ACAGAGTATAGACCGCTGAGGCAAGTGCCGTGCATAATGATGTGAGTGCATTTGGCACTG
ATTTAGAGAGAGATGGGCCATGGAGTGGAGTGGAATATGAGAGTAGGGTAAGTTGAGATG
GTATATACTGTAGTATCCGTGTGCGTATGACATATCAGTATACAAGTGAAGGTGAGTGTGG
CAAGTGGTGGTGATGGTATAGAGTGATAGGGTAAGTATATGTGTATTGTTTACGATTATTTG
TTAACGTTTCAATATGGAGGGTAGAACAACAGTACAGTGAGTAGGACATGGTGGATGGTAG
GGTAATAGTAGGGTAATGGTAGTGGAGTTGGATATGGGTAATTGGAGGGTAACGGTTATGA
TGGGCGGTGGATGGTAGTAGTAAGTAGAGAGATGGATGGTGGTTGGAGTTGTAGAATGGA
ATGGAACAGGGTAACGAGTGGGGAGGTAGGGTAATGGAGGGTAAGTTGTGAGAAGGTTG
ATCTGGGTTAGAATAGGGTTAGGGTAGTGTTAGGGTAGTGTGTGGGTGTGGGTGTGGTGT
GTGGTGTGGGTGTGG

Chr 12-R

AGCAAAGAGTGATAAAGATTTCGTTATTGGGTTCATTGCTCTAGAGTCAATATGTTTTTGTTAT
TGTTGAAGAATAGAAATATTTTTATGTTTAGGTGATTTTAGTGGTGATTTTTCTGTAATATTGGC
ATAAGTGTATTTAAATTGAGTGGTTAGTATATGGTGCAAAAGTAATATAACGTATGTATTAAGAG
CATTTTTAACAATATCGAGGCCACTGAATGAGATATAGATATTAAAATGTGGATAATCATGGGA
TTTATGGGTAAATGGCACAGAGTATAGACCGCTGAGGAAGTGCCATGCATAATGATGTGAGT
GCATTTGGCACTGATTTAGAGAGAGATGGGCCATGGAGTGGAGTGGAATATGAGAGTAGGG
TAAGTTGAGATGGTATATACTGTAGTATCCGTGTGCGTATGACATATCAGTATACAAGTGAAGG
TGAGTGTGGCAAGTGGTGGTGATGGTATAGAGTGATAGGGTAAGTATATGTGTATTGTTTACG
ATCATTTGTTAACGTTTCAATATGGTGGGTAGAACAACAAGGACGGTGAAGTAGTAGATGGG
AGATGGTAGAGGAATGGCAGGGTAAGTGGTGGCGGAGTTGGATATGGGTAATTGGAGGGTT
CGGTTATGGTGGACGGTGGGTTGGTGGTAGGAAGTAGAGAGGTGGATGGTAGTTGGGAGT
GGTATAGT

Chr 14-R

GCAAAGAGTGATAAAGATTTCGTTATTGGGTTCATTGCTCTAGAGTCAATATGTTTTTGTTAT
TGTTGAAGAATAGAATATTTTTATGTTTAGGTGATTTTAGTGGTGATTTTTCTGTAATATTGG
CATAAGTGTATTTAAATTGAGTGGTTAGTATATGGTGCAAAAGTAATATAACGTATGTATTAA
GAGCATTTTTACAATATTCGAGGCCACTGAATGAGATATAGATATTAAAATGTGGATAATCA
TGGGATTTATGGGTAAATGGCACAGAGTATAGACCGCTGAGGCAGGTGCCGTGCATAATG
ATGTGAGTGCATTTGGCACTGATTTAGAGAGAGATGGGCCATGGAGTGGAGTGGAATATG
AGAGTAGGGTAAGTTGAGATGGTATATACTGTAGTATCCGTGTGCGTATGACATATCAGTA
GGAAGGAAGAGTGTGGCAAGTGGTGGTGATGGTATAGAGTGATAGGGTAAGTATATGTGT
ATTGTTTACGATCATTTGTTAACGTTTCAATATGGAGGGTAGAACAACAGTATGGTGAGTAG
CAGATGGTGGATGGTAGAGTAATGGCAGGGTAAGTGGTAGTGAAGTTGAATATGGCTAATT
GGAGGGTAACGGTTATGGTGGACGGTTGATTGGTGGTAGTAAGTAGAGGGATGGATGGTG
GTTGGGAGTGGTATGGTTGAATGGGACAGGGTAACAAGTGGAGAGGTAGGGTAATGGAG
GGTACGTTAAGAGACAGGTTTATCAGGGTTGGATTAGAATAGGGTTAGGGTAGTGTTAGGG
TAGTGTTAGGGTAGTGTGTGGGTGTGGTGTGTGTGGGTGTGTGGGTGTGGGTGTGTGGGT
GTGGGTGTGGTGTGGGTGTGGGTGTGGGTGTGGTGTGGGTGTGGTGTGGGTGTGGTGTG
GGTGTGGTGTGTGGGTGTGGTGTGTGGTGTGTGGGTGTGGGTGTGGTGTGGGTG

Chr 14-R

AAAGAGTGATAAAGATTTCGTTATTGGGTTCATTGCTCTAGAGTCAATATGTTTTTGTTATTG
TTGAAGAATAGAATATTTTTATGTTTAGGTGATTTTAGTGGTGATTTTTCTGTAATATTGGCA
TATACATTTTAAATTGAGTGGTTAGTATATGGTGCAAAAGTAATATAACGTATGTATTAAGAG
CATTTTTACAATATTCGAGGCCACTGAATGAGATATAGATATTAAAGGGTGGATAATCATGG
GATTTATGGGTAAATGGCACAGAGTATAGACCGCTGAGGCAAGTGCCGTGCATAATGATGT
GAGTGCATTTGGCACTGATTTAGAGAGAGATGGGCCATGGAGTGGAGTGGAATATGAGAG
TAGGGTAAGTTGAGATGGTATATACTGTAGCATCCGTGTGCGTATGACCGATCAGAATACA
AGTGAGGATGGCTATGGCATGTGGTAGTGGGATTAGAGTGGTAGGGTAAGTGTATGTGTA
TTATTTACGATTATTTGTTAACGTTTCAATATGGAGGGTAGAACAACAGTACAGTGAGTAGG
ACATGGTGGATGGTAGGGTAATAGTAGGGTAATGGTAGTGGAGTTGGATATGGGTAATTG
GAGGGTAACGGTTATGATGGGCGGTGGATGGTAGTAGTAAGTAGAGAGATGGATGGTGGT
TGGAGTTGTAGAATGGAATGGAACAGGGTAACGAGTGGGAGGTAGGGTAATGGAGGGTAA
GTTGTGAGAAGGTTGATCTGGGTTAGAATAGGGTTAGGGTAGTGTTAGGGTAGTGTGTGG
GTGTGGGTGTGGTGTGTGGTGTGGGTGTGGTGTGTGTGGGTGTGGTGTGTGTGTGTGGG
TGTGGTGTGGTGTGGGTGTGTGGGTGTGGTGTGTGGGTGTGGTGTGGGGTGTGGTGTGT
GTGGGTGTGGTGTGTGTGGGTGTGTGTGTGTGGGTGTGGTGTGTGGGTGTGGGTGTGGT

GTGGGTGTGGTGTGTGGGTGTGGGTGTGGTGTGGGTGTGGTGGGTGGGTGTGGGTGTG
GTGTGGGTGTGGTGTGTGGGTGTGGTGTGTGGGTGTGGTGTGGGTGTGGTGTGTGGGTG
TGGGTGTGGGT

#### Chr 12-R

ATATTGCAAAGAGTGATAAAGATTTCGTTATTGGGTTCATTGCTCTAGAGTCAATATGTTTTT
GTTATTGTTGAAGAATAGAATATTTTTATGTTTAGGTGATTTTAGTGGTGATTTTTCTGTAATA
TTGGCATAAGTGTATTTAAATTGAGTGGTTAGTATATGGTGCAAAAGTAATATAACGTATGT
ATTAAGAGCATTTTTACATATTTTAGGCCACTGAATGAGATATAGATATTAAAATGTGGATAA
TCATGGGATTTATGGGTAAATGGCACAGAGTATAGACCGCTGAGGCAAGTGCCGTGCATA
ATGATGTGAGTGCATTTGGCACTGATTTAGAGAGAGATGGGCCATGGAGTGGAGTGGAAT
ATGAGAGTAGGGTAAGTTGAGATGGTATATACTGTAGTATCCGTGTGCGTATGACATATCA
GTATACAAGTGAAGGTGAGTGTGGCAAGTGGTGGTGATGGTATAGAGTGATAGGGTAAGT
ATATGTGTATTGTTTACGATCATTTGTTAACGTTTCAATATGGTGGGTAGAACAACAGTATG
GTGAGTAGTAGATGGGAGATGGTAGAGGAATGGCAGGGTAAGTGGTGGCGGAGTTGGAT
ATGGGTAATTGGAGGGTAACGGTTATGGTGGACGGTGGGTTGGTGGTAGGAAGTAGAGAG
GTGGATGGTAGTTGGGAGTGGTATAGTTGAATGAGACAGGGTAACGAGTGGGGAGTAGG
GTAATGGAGGGTAAGTTGAGGGACAGGTTGATCAGGGTTAGAGTAGGGTAGTGTTAGGGT
TAGGTGTGTGTGTGTGTGTGTGGGTGTGGTGTGTGGGTGTGTGGGTGTGGTGTGGTGTGT
GTGTGTGTGGTGTGTGGGTGTGGTGGGTGTGGTGTGGGTGTGG

#### Chr 10-R

AAGAGTGATAAAGATTTCGTTATTGGGTTCATTGCTCTAGAGTCAATATGTTTTTGTTATTGTT
GAAGAATAGAATATTTTTATGTTTAGGTGATTTTAGTGGTGATTTTTCTGTAATATTGGCATAAG
TGTATTTAAATTGAGTGGTTAGTATATGGTGCAAAAGTAATATAACGTATGTATTAAGAGCATTT
TTGACAATATTCGAGGCCACTGAATGAGATATAGATATTAAAATGTGGATAATCATGGGATTTA
TGGGTAAATGGCACAGAGTATAGACCGCTGAGGCAAGTGCCGTGCATAATGATGTGAGTGC
ATTTGGCACTGATTTAGAGAGAGATGGGCCATGGAGTGGAGTGGAATATGAGAGTAGGGTA
AGTTGAGATGGTATATACTGTAGTATCCGTGTGCGTATGACATATCAGTATACAAGTGAAGGT
GAGTGTGGCAAGTGGTGGTGATGGTATAGAGTGATAGGGTAAGTATATGTGTATTATTTACGA
TTATTTGTTAACGTTTCAATATGGAGGGTAGAACAACAGTGCAGTGAGTAGGACATGGTGGA
TGGTAGGGTAATAGTAGGGTAATGGTAGTGGAGTTGGATATGGGTAATTGGAGGGTAACGGT
TATGGTGGGCGGTGGATGGTAGTAGTAAGTAGAGAGGTGGATGGTGGTTGGAGTTGTAGAA
TGGAATGGAACAGGGTAACGAGTGGGGAGGTAGGGTAATGGAGGGTACGTTAAGAGACAG
GTTTATCAGGGTTGGATTAGAATAGGGTTAGGGTAGTGTTAGGGTAGTGTTAGGGTAGTGTG
TGGGTGTGGTGTGTGTGGGTGTGTGGGTGTGGTGTGTGGGTGTGGGTGTGGTGTGTGTG
TGGGTGTGGTGTGTGGTGTGTG

#### Chr 5-R

TAAAGAGTGATAAAGATTTCGTTATTGGGTTCATTGCTCTAGAGTCAATATGTTTTTGTTATT
GTTGAAGAATAGAATATTTTTATGTTTAGGTGATTTTAGTGGTGATTTTTCTGTAATATTGGC
ATAAGTGTATTTAAATTGGCGGTGGTTATATGGTGCAAAAGTAATATAACGTATGTATTAGG
AGCATTTTTACAATATTCGAGGCCACTGAATGAGATATAGATATTAAAATGTGGATAATCAT
GGGATTTATGGGTAAATGGCACAGAGTATAGACCGCTGAGGCAAGTGCCGTGCATAATGA
TGTGAGTGCATTTGGCACTGATTTAGAGAGAGATGGGCCATGGAGTGGAGTGGAATATGA
GAGTAGGGTAAGTTGAGAGTGGTATACTGTAGTAGCATCCGTGTGCGTATGCCATATCAGT
ATACAAGTGAGGGTGAGTATGGCATGTGGTGGTGGGATTGGAGTGGTAGGGTAAGCACGT
GT

Chr 12-R
ATAAAGAGTGATAAAGATTTCGTTATTGGGTTCATTGCTCTAGAGTCAATATGTTTTTGTTAT
TGTTGAAGAATAGAATATTTTTATGTTTAGGTGATTTTAGTGGTGATTTTTCTGTAATATTGG
CATAAGTGTATTTAAATTGAGTGGTTACATATGGTGCAAAAGTAATATAACGTATGTATTAAG
AGCATTTTTACAATATTCGAGGCCACTGAATGAGATATAGATATTAAAATGTGGATAATCAT
GGGATTTATGGGTAAATGGCACAGAGTATAGACCGCTGAGGCAAGTGCCGTGCATAATGA
TGTGAGTGCATTTGGCACTGATTTAGAGAGAAGATGGGCCATGGAGTGGAGTGGAATATG
AGAGAGGGTAGTTTATATGGTATATACTGTAGTATCCGTGTGCGTATGAGCACAATCAGAT
AATAAAGTGAGGTGAGTGTGGCAAGTGGTGGTGATGGTATAGAGTGATAGGGTAAGTATAT
GTGTATTATTT

Chr 14-R
CAAAGAGTGATAAAGATTTCGTTATTGGGTTCATTGCTCTAGAGTCAATATGTTTTTGTTATT
GTTGAAGAATAGAATATTTTTATGTTTAGGTGATTTTAGTGGTGATTTTTCTCTGTAATATTG
GCATAAGTGTATTTAAATTGAGTGGTTAGTATATGGTGCAAAAGTAATATAACGTATGTATTA
AGAGCATTTTTAACAATATTCGAGGCCACTGAATGAGATATAGATATTAAAATGTGGATAAT
CATGGGATTTATGGGTAAATGGCACAGAGTATAGACCGCTGAGGCAAGTGCCGTGCATAA
TGATGCTAGTGCATTTGGCACTGATTTAGAAGAGATGGGCCATGGAGTGGAGTGGCTATG
AGAGGTAGGGTAACTGGTATATACTGTAGTATCCGTGTGCGTATGACATATCAGTATACAA
GTGAAGGTGAGTGTGGCAAGTGGTGGTGATGGTATAGAGTGATAGGGTAAGTATATGTGT
ATTGTTTACGATTATTTGTTAACGTTTCAATATGGAGGGTAGAACAACAGTACAGTGAGTAG
GACATGGTGGATGGTAGGGTAATAGTAGGGTAATGGTAGTGGAGTTGGATATGGGTAATT
GGAGGGTAACGGTTATGATGGGCGGTGGATGGTAGTAGTAAGTAGAGAGATGGATGGTG
GTTGGAGTTGTGAGAATGGAATGGAACAGGGTAACGAGTGGGAGGGTATGGAGGGTAAGT
TGTGAGAAGGTTGATCTGGGTTAGAATAGGGTTAAGGGGAGTGTTAGGTAGTGTGTGGGT
GTGGGTGTGGTGTGTGGTGTGGGGTGTGGTGTGTGTGGGTGTGGTGTGTGTGTGTGGGT
GTGGTGTGGTGTGGGTGTGTGGGTGTGGTGTGTGGGTGTGGTGTGGGTGTGGTGTGTGT
GGGTGTGGTGTGTGTGGGTGTGTGTGTGGGTGTGGTGTGTGGGTGTGGGTGTGGTGTGG
GTGTGGTGTGTGGGTGTGGTGTGTGTGGTGTGGTGTGGGTGTGGTGTGTGGGTGTGTGG
GGTGTGGGTGTGGGTGTGAGTGTG

Chr 10-R
AGAGTGATAAAGATTTCGTTATTGGGTTCATTGCTCTAGAGTCAATATGTTTTTGTTATTGTT
GAAGAATAGAATATTTTTATGTTTAGGTGATTTTAGTGGTGATTTTTCTGTAATATTGGCATA
AGTGTATTTAAATTGAGTGGTTAGTATATGGTGCAAAAGTAATATAACGTATGTATTAAGAG
CATTTTTACAATATTCGAGGCCACTGAATGAGATATAGATATTAAAATGTGGATAATCATGG
GATTTATGGGTAAATGGCACAGAGTATAGACCGCTGAGGCAAGTGCCGTGCATAATGATGT
GAGTGCATTTGGCACTGATTTAGAGAGAGATGGGCCATGGAGTGGAGTGGAATATGAGAG
TAGGGTAAGTTGAGATGGTATATACTGTAGTATCCGTGTGCGTATGACATATCAGTATACAA
GTGAAGGTGAGTGTGGCAAGTGGTGGTGATGGTATAGAGTGATAGGGTAAGTATATGTGT
ATTGTTTACGATTATTTGTTAACGTTTCAATATGGAGGGGTAGTAACAGTACAGTGAGTAGG
ACATGGTGGATGGTAGGGTAATAGTAGGGTAATGGTAGTGGAGTTGGATATGGGTAATTG
GAGGGTAACGGTTATGGTGGACGGTGGATGGTAGTAGTAAGTAGAGAGATGGATGGTGGT
TGGGAGTGGTATAATGAAATGGGACAGGGTAACGAGTGGGGAGGTAGGGTAATGGAGGG
TACGTTAAGAG

Chr 14-L
GCAAAGAGTGATAAAGATTTCGTTATTGGGTTCATTGCTCTAGAGTCAATATGTTTTTGTTAT
TGTTGAAGAATAGAATATTTTTATGTTTAGGTGATTTTAGTGTGGATTTTCTTGTCTTTGTCA
ACGTATTCCCAAGTGAATTGCTCGTTTGGTTGCACTGGAGGTATGTCCATGAACAACGACA

TCAACCTGAAGATTTCTCTTTGCATTTGCTCTCTCAGAGTGACAATTATGGAATCATCGGCA
GAACGCTCTTTCAAAGCTGTTCTTAGAGTCTCGGCAAATTCTCTCAGTTTAGTAGTC

Chr 7-L
GCAAAGAGTGATAAAGATTTCGTTATTGGGTTCATTGCTCTAGAGTCAATATGTTTTTGTTAT
TGTTGAAGAATAGAATATTTTTATGTTTAGGTGATTTTAGTGGTGATTTTTCTGTAATATTGG
CATAAGTGTATTTAAATTGAGTGGTTAGTATATGGTGCAAAAGTAATATAACGTATGTATTAA
GAGCATTTTTAAGATGTCTGAATACTGAATGAGATATAGATATTAAAATGTGGATAATCATG
GGATTTATGGGTAAATGGCACAGAGTATAGACCGCTGAGGCAAGTGCCGTGCATAATGAT
GTGAGTGCATTTGGCACTGATTTAGAGAGAGATGGGCCATGGAGTGGAGTGGAATATGAG
AGTAGGGTAAGTTGAGATGGTATATACTGTAGTATCCGTGTGCGTATGACATATCAGTATAC
AAGTGAAGGTGAGTGTGGCAAGTGGTGGTGATGGTATAGAGTGATAGGGTAAGTGTATGT
GTATTGTTTACGATTATTTGTTCGTTTCAATATGGAGGGTAGAACAACAGTACAGTGAGTAG
GACATGGTGGATGGTAGGGTAATAGTAGGGTAATGGTAGTGGAGTTGGATATGGGTAATT
GGAGGGTAACGGTTATGATGATGGGCGGTGGATGGTAGTAGTAAGTAGAGAGATGGATGG
TGGTTGGAGTTGTAGAATGGAATGGAACAGGGTAACGAGTGGGGAGGTAGGGTAATGGAG
GGTAAGTTGTGAGAAGGTTGATCTGGG

Chr 12-R
GCAAAGAGTGATAAAGATTTCGTTATTGGGTTCATTGCTCTAGAGTCAATATGTTTTTGTTAT
TGTTGAAGAATAGAATATTTTTATGTTTAGGTGATTTTAGTGGTGATTTTTCTGTAATATTGG
CATAAGTGTATTTAAATTGAGTGGTTAGTATATGGTGCAAAAGTAATATAACGTATGTATTAA
GAGCATTTTTACAATATTGATACACTGAATGAGATATAGATATTAAAATGTGGATAATCATGG
GATTTATGGGTAAATGGCACAGAGAACATAGACTGCTGAGGCAAGTGCCGTGCATAATGAT
GTGAGTGCATTTGGCACTGATTTAGAGAGAGATGGGCCATGGAGTGGAGTGGAATATGAG
AGTAGGGTAAGTTCAATATGGTATATACTGTAGTATCCGTGTGCGTATGACATATCAGTATA
CAAGTGAAGGTGAGTGTGGCAAGTGGTGGTGATGGTATAGAGTGATAGGGTAAGTATATG
TGTATTGTTTACGATTATTTGTTAACGTTTCAATATGGTGGGTAGAACAACAGTATGGTGAG
TAGTAGATGGGAGATGGTAGTAGAATTGGCAGGGTAAGTGGTGGCGGAGTTGGATATGGG
TAATTGGAGGGTAACGGTTATGGTGGACGGTGGGTTGGTGGTAGGAAGTAGAGAGGTCAT
GGTTGTGGAGTGGTATAGTTGAATGAGACAGGGTAACGAGTGGGGAGTAGGGTAATGGAG
GGTAAGTTGAGAGACAGGTTGATCAGGGTTAGAGTAGGGTAGTGTTAGGGTTAGGTG

Chr 12-R
CCGTTGATATTGCAAAGAGTGATAAAGATTTCGTTATTGGGTTCATTGCTCTAGAGTCAATA
TGTTTTTGTTATTGTTGAAGAATAGAATATTTTTATGTTTAGGTGATTTTAGTGGTGATTTTTC
TGTAATATTGGCATAAGTGTATTTAAATTGAGTGGTTAGTATATGGTGCAAAAGTAATATAAC
GTATGTATTAAGAGCATTTTTACAATATTCGAGGCCACTGAATGAGATATAGATATTAAAATG
TGGATAATCATGGGATTTATGGGTAAATGGCACAGAGTATAGACCGCTGAGGCAAGTGCC
GTGCATAATGATGTGAGTGCATTTGGCACTGATTTAGAGAGAGATGGGCCATGGAGTGGA
GTGGAATATGAGAGTAGGTAAGTTGAATATGGTATATACTGTAGTATCCGTGTGCGTATGA
CATATCAGTATACAAGTGAAGGTGAGTGTGGCAAGTGGTGGTGATGGTATAGAGTGATAG
GGTAAGTATATGTGTATTGTTTACGATCATTTGTTAACGTTTCAATATGGTGGGTAGAACAA
CAGTATGGTGAGTAGTAGATGGGAGATGGTAGAGGAATGGCAGGGTAAGTGGTGGCGGA
GTTGGATATGGGTAATTGGAGGGTAACGGTTATGGTGGACGGTGGGTTGGTGGTAGGAAG
TAGAGAGGTGGATGGTAGTTGGGAGTGGTATAGTTGAATGAGACAGGGTAACGAGTGGGG
GAGTAGGGTAATGGAGGGTAAGTTGAGAGACAGGTTGATCAGGGTT

Chr 7-L

GGTACCGTTGATATTGCAAAGAGTGATAAAGATTTCGTTATTGGGTTCATTGCTCTAGAGTC
AATATGTTTTTGTTATTGTTGAAGAATAGAATATTTTTATGTTTAGGTGATTTTAGTGGTGATT
TTTCTGTAATATTGGCATAAGTGTATTTAAATTGAGTGGTTAGTATATGGTGCAAAAGTAATA
TAACGTATGTATTAAGAGCATTTTTACAATATTCGAGGCCACTGAATGAGATATAGATATTAA
AATGTGGATAATCATGGGATTTATGGGTAAATGGCACAGAGTATAGACCGCTGAGGCAAGT
GCCGTGCATAATGATGTGAGTGCATTTGGCACTGATTTAGAGTCATTGAGATGGGCGATGG
AGTGGAGTGGAATATGAGAGTAGGGTAAGTTGAGATGGTATATACTGTAGTATCCGTGTGC
GTATGACATATCAGTATACAAGTGAAGGTGAGTGTGGCAAGTGGTGGTGATGGTATAGAGT
GATAGGGTAAGTATATGTGTATTGTTTACGATTATTTGTTAACGTTTCAATATGGAGGGTAG
AACAACAGTACAGTGAGTAGGACATGGTGGATGGTAGGGTAATAGTAGGGTAATGGTAGT
GGAGTTGGATATGGGTAATTGGAGGGTAACGGTTATGATGGGCGGTGGATGGTAGTAGTA
AGTAGAGAGATGGATGGTGGTTGGAGTTGTAGAATGGAATGGAACAGGGTAACGAGTGGG
GAGGTAGGGTAATGGAGGGTAAGTTGTGAGAAGGTTGATCTGGGTTAGAATAGGGTTAGG
GTAGTGTTAGGGTAGTGTGTGGGTGTGGGTGTGGTGTGTGGTGTGGGTGTGGTGTGTGTG
GGTGTGGTGTGTGTGTGTGGGTGTGGTGTGGTGTGGGTGTGTGGG

Chr 12-L
CAAAGAGTGATAAAGATTTCGTTATTGGGTTCATTGCTCTAGAGTCAATATGTTTTTGTAAAT
GGCCTCGTCAAACGGTGGAGAGAGTCGCTAGGTGATCGTCAGATCTGCCTAGTCTCTATA
CAGCGTGTTTAATTGACATGGGTTGATGCGTATTGAGAGATACAATTTGGGAAGAAATTCC
CAGAGTGTGTTTCTTTTGCGTTTAACCTGAACAGTCTCATCGTGGGCATCTTGCGATTCCAT
TGGTGAGCAGCGAAGGATTTGGTGGATTACTAGCTAATAGCAATCTATTTCAAAGAATTCAA
ACTTGGGGGAATGCCTTGTTGAATAGCCGGTCGCAAGACTGTGATTCTTCAAGTGTAACCT
CCTCTCAAATCAGCGAT

Chr 13-L
ATTGGGTTCATTGCTCTAGAGTCAATTGTTTTTGTATTATTGTTGAAGAATAGAATATTTTTAT
GTTTAGGTGATTTTAGTGGTGATTTTTCTGTAATATTGGCATAAGTGTATTTAAATTGAGTGG
TTAGTATATGGTGCAAAAGTAATATAACGTATGTATTAAGAGCATTTTTACAATATTCGAGGC
CACTGAATGAGATATAGATATTAAAATGTGGATAATCATGGGATTTATGGGTAAATGGCACA
GAGTATAGACCGCTGAGAAGGCAAGTGCCGTGCATAATGATGTGAGTGCATTTGGCACTG
ATTTAGTGAGAGATGGGCCATGGAGTGGAGTGGAGTATGAGAGAGGGTAAGTTGAGATGG
TATATACTGTAGTATCCGTGTGCGTATGACATATCAGTATACAAGTGAAGGTGAGTGTGGC
AAGTGGTGGTGATGGTATAGAGTGATAGGGTAAGTATATGTGTATTGTTTACGATCATTTGT
TAACGTTTCAATATGGAGGGTAGAACAACAGTACAGTGAGTAGGACATGGTGGATGGTAG
GGTAATAGTAGGGTAAGTG

Chr 4-L
CGTTATTGGGTTCATTGCTCTAGAGTCAATTGTTTTTGTATTATTGTTGAAGAATAGAATATT
TTTATGTTTAGGTGATTTTAGTGGTGATTTTTCTGTAATATTGGCATAAGTGTATTTAAATTG
AGTGGTTAGATATGGTGCAAAAGTAATATAACGTATGTATTAAGAGCATTTTTACAATATTCG
AGGCCACTGAATGAGATATAGATATTAAAATGTGGATAATCATGGGATTTATGGGTAAATGG
CACAGAGTATATACTGCTTGTGAGGAGGTGCCGTGCATAATGATGTGAGTGCATTTGGCAC
TGATTTAGTGAGAGATGGGCCATGGAGTGGAGTGGAATATGAGAGTAGGGTAAGTTGAGA
TGGTATATACTGTAGTATCCGTGTGCGTATGACATATCAGTATACAAGTGAAGGTGAGTGT
GGCAAGTGGTGGTGATGGTATAGAGTGATAGGGTAAGTATATGTGTATTGTTTACGATCAT
TTGTTAACGTTTCAATATGGAGGGTAGAACAACAGTACAGTGAGTAGGACATGGTGGATGG
TAGGGTAATAGTAGGGTAAGTGGTAGTGGAGTTGGATATGGGTAATTGGAGGGTAACGGT
TATGGTGGACGGTGGTTAGTGGTAAGTAGAGAGATGGATGGTGGTTGGGAGTGGATGGTT
GAGTGGGGCAGGGTAACGAGTGGGAGTAGGGTAATGTGAGGGTAGGTTTGTAGATACAGT

AAAAATGAGGAATGTTATAGGTAGGTTAGGGGTAGTGTGTGGTGTGGTGGGTGTGGGTGT
GGTGTGTGGGTGTGGGTGTGGTGTGGGTGTGGGTGTGGTGTGGTGTGGTGTGTGGTGTG
TGGGGTGTGGGTGTGTGGGTGT

Chr 4-L
GTTATTGGGTTCATTGCTCTAGAGTCAATTGTTTTTGTATTATTGTTGAAGAATAGAATATTT
TTATGTTTAGGTGATTTTAGTGGTGATTTTTCTGTAATATTGGCATAAGTGTATTTAAATTGA
GTGGTTAGTATATGGTGCAAAAGTAATATAACGTATGTATTAAGAGCATTTTTACAATATTCG
AGGCCACTGAATGAGATATAGATATTAAAATGTGGATAATCATGGGATTTATGGTAAATGGC
ACAGAGTATAGACCGCTGAGGCAAGTGCCGGTGCATAATGATGGTGTGAGTGCATTTGGC
ACTGATTTAGTGAGAGATGGGCCATGGAGTGGAGTGGAATATGAGAGAGGGGGTAAGTTG
AGATGGTATATACTGTAGTATCCGTGTGTGTATGACATATCAGTATACAAGTGAAGGTGAGT
GTGGCAAGTGGTGGTGATGGTATAGAGTGATAGGGTAAGTATATGTGTATTATTTACGATC
ATTTGTTAACGTTTCAATATGGAGGGGTAGAACAACAGTACAGTGAGTAGGACATGGTGGA
TGGTAGGGTAATAGTAGGGTAAGTGGTAGTGGAGTTGGATATGGGTAATTGGAGGGTAAC
GGTTATGGTGGACGGTGGTTAGTGGTAAGTAGAGAGATGGATGGTGGTTGGGAGTGGATG
GTTGAAGTGGCAGGGTAACGAGTGGGGGAGGTAGGGTAATGTGAGGGTAGGTTTGGAGA
CAGGTAAAATCAGGGT

Chr 11-L
TATTGGGTTCATTGCTCTAGAGTCAATTGTTTTTGTATTATTGTTGAAGAATAGAATATTTTTA
TGTTTAGGTGATTTTAGTGGTGATTTTTCTGTAATATTGGCATAAGTGTATTTAAATTGAGTG
GTTAGTATATGGTGCAAAAGTAATATAACGTATGTATTAAGAGCATTTTTACAATATTCGAGG
CCACTGAATGAGATATAGATATTAAAATGTGGATAATCATGGGATTTCAGACCGGTAAATGG
CACAGAGTATAGACCGCTGAGGCAAGTGCCGTGCATAATGATGTGAGTGCATTTGGCACT
GATTTAGTGAGAGATGGGCCATGGAGTGGAGCGACATGAGTAGGGTAAGTTGAGATGGTA
TATACTGTAGTATCCGTGTGCGTATGACATATCAGTATACAAGTGAAGGTGAGTGTGGCAA
GTGGTGGTGATGGTATAGAGTGATAGGGTAAGTATATGTGTATTGTTTACGATTATTTGTTA
ACGTTTCAATATGGAGGGTAGAACAACAGTACAGTGAGTAGGACATGGTGGATGGTAGGG
TAATGGCAGGGTAAGTGGTAGTGGGGTTAAATATGAGTAATGGGAGGGTAACGGTTATGG
TGGACGGTGGGCTGGTGACAGTAGAGAGATGGATGGTGGGTGGGAGTGGTATGGTTGA

Chr 9-R
GCAAAGAGTGATAAAGATTTCGTTATTGGGTTCATTGCTCTAGAGTCAATTGTTTTTGTATTA
TTGTTGAAGAATAGAATATTTTTATGTTTAGGTGATTTTAGTGGTGATTTTTCTGTAATATTG
GCATAAGTGTATTTAAATTGAGTGGTTAGTATATGGTGCAAAAGTAATATAACGTATGTATTA
AGAGCATTTTTACAATATTCGAGGCCACTGAATGAGATATAGATATTAAAATGTGGATAATC
ATGGGATTTATGGGTAAATGGCACAGAGTATAGACCGCTGAGGCAAGTGCCGTGCATTAT
GTGTACTATTTGGCACTGATTTAGTGAGAGATGGGCCATGGAGTGGAGTGGGTGATGAGA
GTAGGGTAAGTTGAGATGGTATATACTGTAGTATCCGTGTGCGTATGACATATCAGTATACA
AGTGAAGGTGAGTGTGGCAAGTGGTGGTGATGGTATAGAGTGATAGGGTAAGTATATGTG
TATTGTTTACGATCATTTGTTAACGTTTCAATATGGTGGGTAGAACAACAGTATAGT

Chr 12-L
GTTATTGGGTTCATTGCTCTAGAGTCAATTGTTTTTGTATTATTGTTGAAGAATAGAATATTT
TTATGTTTAGGTGATTTTAGTGGTGATTTTTCTGTAATATTGGCATAAGTGTATTTAAATTGA
GTGGTTAGTATATGGTGCAAAAGTGGTATAACGTATGTATCAAGGGCATTTATACAATATTT
GGGGCCACTGAATGAGATATAGATATTAAAATGTGGATAATCATGGGATTTATGGGTAAAT
GGCACAGAGTATAGACCGCTGAGGCAAGTGCCGTGCATAATGATGTGAGTGCATTTGGCA
CTGATTTAGTGAGAGATGGGCCATGGAGTGGAGTGGAATATGAGAGTAGGGTAAGTTGGG
ATGGTATATACTGTAGTATCCGTGTGCGTATGACATATCAGTATACAAGTGGAGGTGAGTG

TGGCAAGTGGTGGTGATGGTATAGAGTGATAGGGTAAGTATATGTGTATTGTTTACGAGAT
CATTTTTTTTTCGTTGCAAAGATGGGTTAAAAGAGAAGGGCTTTCACGAAGCTTCCCGAGC
GTGAAAGGATTTGCCCGGACAGTTTGCTTCATGGAGCAGTTTTTTCCGCACCATCAGAGCG
GCAAACATGAGTGCTTTTATAAGTTTAGAGAATTGAGAAAAGCTCATTTCCTATAGTTAACA
GGACATGCCTTTGATATGA

Chr 7-L
TCGTTATTGGGTTCATTGCTCTAGAGTCAATTGTTTTTGTATTATTGTTGAAGAATAGAATAT
TTTTATGTTTAGGTGATTTTAGTGGTGATTTTTCTGGTAATATTGGCATAAGTGTATTTAAATT
GAGTGGTTAGTATATGGTGCAAAAGTAATATAACGTATGTATTAAGAGCATTTTTACAATATT
CGAGGCCACTGAATGAGATATAGATATTAAAATGTGGATAATCATGGGATTTATGGGTAAAT
GGCACAGAGTATAGACCGCTGAGGCAAGTGCCGTGCATAATGATGTGAGTGCATTTGGCA
CTGATTTAGTGAGAGATGGGCCATGGAGTGGAGTGGAATATGAGAGTAGGGTAAGTTGAG
ATGGTATATACTGTAGTATCCGTGTGCGTATGACATATCAGTATACAAGTGAAGGTGAGTGT
GGCAAGTGGTGGTGATGGTATAGAGTGATAGGGTAAGTATATGTGTATTGTTTACGATTATT
TGTTAACGTTTCAATATGGAGGGTAGAACAACAGTACAGTGAGTAGGACATGGTGGATGGT
AGGGTAATAGTAGGGTAATGGTAGTGGAGTTGGATATGGGTAATTGGAGGGTAACGGTTAT
GATGGGCGGTGGATGGTAGTAGTAAGTAGAGAGATGGATGGTGGTTGGAGTTGTAGAATG
GAATGGAACAGGGTAACGAGTGGGAGGTAGGGTAATGGAGGGTAAGTTGTGAGAAGGTT
GATCTGG

Chr 11-L
AAGAGTGATAAAGATTTCGTTATTGGGTTCATTGCTCTAGAGTCAATTGTTTTTGTATTATTG
TTGAAGAATAGAATATTTTTATGTTTAGGTGATTTTAGTGGTGATTTTTCTGTAATATTGGCA
TAAGTGTATTTAAATTGAGTGGTTAGTATATGGTGCAAAAGTAATATAACGTATGTATTAAGA
GCATTTTTACAATATTCGAGGCCACTGAATGAGATATAGATATTAAAATGTGGATAATCATG
GGATTTATGGGTAAATGGCACAGAGTATAGACCGCTGAGGCAAGTGCCGTGCATAATGAT
GTGAGTGCATTTGGCACTGATTTAGTGAGAGATGGGCCATGGAGTGGAGTGGAATATGAG
AGTAGGGTAAGTTGAGATGGTATATACTGTAGTATCCGTGTGCGTATGACATATCAGTATAC
AAGTGAAGGTGAGTGTGGCAAGTGGTGGTGATGGTATAGAGTGATAGGGTAAGTATATGT
GTATTATTTACGATTATTTGTTAACGTTTCAATATGGAGGGTAGAACAACAGTACAGTGAGT
AGGACATGGTGGATGGTAGGGTAATGGCAGGGTAGTTAGTGGGGGTTAAATATGAGTAAT
GGGAGGGTAACGGTTATGGTGGACGGTGGGCTGGTGACAGTAGAGAGATGGATGGTGGG
TGGGAGTGGTATGGTTGAGTGGGGCAGGGTAACGAGTGGAGAGGTAGGGTAATGTGAGG
GTAGGTTTGGAGACAGGTTGATCAGGGTTGGATTAGAATAGGGTTAGAGTAGTGGGTGTG
GTGTGGTGTGTGTGTGGGTGTGGGTGTGGTGTGTG

Chr 5-R
CGTTATTGGGTTCATTGCTCTAGAGTCAATTGTTTTTGTATTATTGTTGAAGAATAGAATATT
TTTATGTTTAGGTGATTTTAGTGGTGATTTTTCTGTAATATTGGAATAAGTGTATTTAAATTGA
GTGGTTAGTATATGATGCAAAAGTAATATAACGTATGTATTAAGAGCATTTTTACAATATTCG
AGGCCACTGAATGAGATATAGATATTAAAATGTGGATAATCATGGGATTTATGGGTAAATGG
CACAGAGTATAGACCGCTGAGGCAAGTGCCGTGCATAATGATGTGAGTGCATTTGGCACT
GATTTAGTGAGAGATGGGCCATGGAGTGGAGTGGAATATGAGAGTAGGGTAGTTTATATG
GTATATACTGTAGTATCCGTGTGCGTATGACATATCAGTATACAAGTGAAGGTGAGTGTGG
CAAGTGGTGGTGATGGTATAGAGTGATAGGGTAAGTATATGTGTATTGTTTACGATCATTTG
TTAACGTTTCAATATGGTGGTAGAACAACAGTATAGTGAGTAGGACATGGTGGATGGTAGG
GTAATGGTGGGGTAAGTGGTGGTGGAGTTGGATATGGGTAATTGGAGGGTAACGGTTATG
GTGGACGGTGGATGGTAGTAATAAGTAGAGAGATGGATGGTGGTTGG

Chr 12-R

CGTTATTGGGTTCATTGCTCTAGAGTCAATTGTTTTTGTATTATTGTTGAGAGAATAGAATAT
TTTTATGTTTAGGTGATTTTAGTGGTGATTTTTCTGTAATATTGGCATAAGTGTATTTAAATTG
AGTGGTTAGTATATGGTGCAAAAGTAATATAACGTATGTATTAAGAGCATTTTTACAATATTC
GAGGCCACTGAATGAGATATAGATATTAAAATGTGGATAATCATGGGATTTATGGGTAAATG
GCACAGAGTATAGACCGCTGAGGCAAGTGCCGTGCATAATGATGTGAGTGCATTTGGCAC
TGATTTAGTGAGAGATGGGCCATGGAGTGGAGTGGAATATGAGAGTAGGGTAAGTTGAGT
ATGGTATATACTGTAGTATCCGTGTGCGTATGACATATCAGTATACAAGTGAAGGTGAGTGT
GGCAAGTGGTGGTGATGATAGAGTGATAGGGTAAGTATATGTGTATTGTTTACGATCATTT
GTTAACGTTTCAATATGGTGGGTAGAACAACATATGGT

Chr 12-R
GTTATTGGGTTCATTGCTCTAGAGTCAATTGTTTTTGTATTATTGTTGAAGAATAGAATATTT
TTATGTTTAGGTGATTTTAGTGGTGATTTTTCTGTAATATTGGCATAAGTGTATTTAAATTGA
GTGGTTAGTATATGGTGCAAAAGTAATATAACGTATGTATTAAGAGCATTTTTACAATATTCG
AGGCCACTGAATGAGATATAGATATTAAAATGTGGATAATCATGGGATTTATGGTATATAGT
AGTATAGACCGCTGAGGCAAGTGCCGTGCATAATGATGTGAGTGCATTTGGCACTGATTTA
GTGAGAGATGGGCCATGGAGTGGAGTGGAATATGAGAGTAGGGTAAGTTGAGATGGTATA
TACTGTAGTATCCGTGTGCGTATGACATATCAGTATACAAGTGAAGGTGAGTGTGGCAAGT
GGTGGTGATGGTATAGAGTGATAGGGTAAGTATATGTGTATTGTTTACGATCATTTGTTAAC
GTTTCAATATGGTGGGTAGAACAACAGTATGGTGAGTAGTAGATGGGAGATGGTAGAGGA
ATGGCAGGGTAAGTGGTGGCGGAGTTGGATATGGGTAATTGGAGGGTAACGGTTATGGTG
GACGGTGGGTTGGTGGT

Chr 7-L
CGTTATTGGGTTCATTGCTCTAGAGTCAATTGTTTTTGTATTATTGTTGAAGAATAGAATATT
TTTATGTTTAGGTGATTTTAGTGGTGATTTTTCTGTAATATTGGCATAAGTGTATTTAAATTG
AGTGGTTATATATGGTGCAAAAGTAATATAACGTATGTATTAAGAGCATTTTTACAATATTCG
AGGCCACTGAATGAGATATAGATATTAAAATGTGGATAATCATGGGATTTATGGGTAAATGG
CACAGAGTATAGACCGCTGAGGCAAGTGCCGTGCATAATGATGTGAGTGCATTTGGCACT
GATTTAGTGAGAGATGGGCCATGGAGTGGAGTGGAATATGAGAGTAGGGTAAGTTGAGAT
GGTATATACTGTAGTATCCGTGTGCGTATGACATATCAGTATACAAGTGTAAGGTGAGTGT
GGCAAGTGGTGGTGATGGTATAGAGTGATAGGGTAAGTATATGTGTATTGTTTACGATTATT
TGTTAACGTTTCAATATGGAGGGTAGAACAACAGTACAGTGAGTAGGACATGGTGGATGGT
AGGGTAATAGTAGGGTAATGGTAGTGGAGTTGGATATGGGTAATTGGAGGGTAACGGTTAT
GATGGGCGGTGGATGGTAGTAGTAAGTAGAGAGATGGATGGTGGTTGGAGTTGTAGAATG
GAATGGAACAGGGTAACGAGTGGGGGAGGTAGGGTAATGGAGGGTAAGTTGTGAGAAGG
TTGATCTGGGTCTAATAGGGTTAGGGTAGTGTTAGGGTAGTGTGTGGGTGTGGGTGTGGT
GTGTGGTGTGGGTGTGGTGTGTGTGGGTGTGGTGTGTGTGTGTGGGTGTGGTGTGGTGT
GGGTGTGTGGGTGTGGTGTGTGGGTGTGGTGTGGGTGTGGTGTGTGTGGGTGTGGTGTG
TGTGGGTGTGTGTGTGGGTGTGGGTGTGTGTGTGTGGTGGGTGG

Chr 13-L
ATTGGGTTCATTGCTCTAGAGTCAATTGTTTTTGTATTATTGTTGAAGAATAGAATATTTTTAT
GTTTAGGTGATTTTAGTGGTGATTTTTCTGTAATATTGGCATAAGTGTATTTAAATTGAGTGG
TTAGTATATGGTGCAAAAGTAATATAACGTATGTATTAAGAGCATTTTTACAATATTCGAGGC
CACTGAATGAGATATAGATATTAAAATGTGGATAATCATGGGATTTATGGGTAAATGGCACA
GAGTATAGACCGCTGAGGCAAGTGCCGTGCATAATGATGTGAGTGCATTTGGCACTGATTT
AGTGAGAGATGGGCCATGGAGTGGAGTGGAATATGAGAGTAGGGTAAGTTGAGATGGTAT
ATACTGTAGCATCCGTGTGCGTATGACATATCAGTAGAAGTGAAGGTGAGTGTGGCAAGTG
GCGGTGGTGGTAGTGGTGGTATAGAGTGGTAGGGTAAGTATGTATG

Chr 11-R
TCGTTATTGGGTTCATTGCTCTAGAGTCAATTGTTTTTGTATTATTGTTGAAGAATAGAATAT
TTTTATGTTTAGGTGATTTTAGTGGTGATTTTTCTGTAGATTGGCATAAGTGTATTTAAATTG
AGTGGTTAGTATATGCTGCAAAAGTAATATAACGTATGTATTAAGAGCATTTTTACAATATTC
GAGGCCACTGAATGAGATATAGATATTAAAATGTGGATAATCATGGGATTTATGGTATGGG
CACAGAGTATAGACCGCTGAGGCAAGTGCCGTGCATAATGATGTGAGTGCATTTGGCACT
GATTTAGTGAGAGATGGGCCATGGAGTGGAGTGGAATATGAGAGTAGGGTAGTTTATATG
GTATATACTGTAGTATCCGTGTGCGTATGACATATCAGTATACAAGTGAAGGTGAGTGTGG
CAAGTGGTGGTGATGGTATAGAGTGATAGGGTAAGTATATGTGTATTGTTTACGATCATTTG
TTAACGTTTCAATATGGTGGGTAGAACAACAGTATAGTGAGTAGCAGATGGTGGATGGTAA
AGTAATGGCAGGGTAAGTGGTAGTGGAGTTGGATATGGGTAATTGGAGGGTAACGGTTAT
GATGGATGGTGGTTGGGATTGGTAGGGTTGAATGGCACAGGGTAACGAATGATGAGTTGG
GTAATGGAGGTAAGTTGTGA

Chr 4-L
ATTGGGTTCATTGCTCTAGAGTCAATTGTTTTTGTATTATTGTTGAAGAATAGAATATCTTTA
TGTTTAGGTGATTTTAGTGGTGATTTTTCTGTAATATTGGCATAAGTGTATTTAAATTGAGTG
GTTAGTATATGGTGCAAAAGTAATATAACGTATGTATTAAGAGCATTTTTACAATATTCGAGG
CCACTGAATGAGATATAGATATTAAAATGTGGATAATCATGGGATTTATGGGTAAATGGCAC
AGAGTATAGACCGCTGAGGCAAGTGCCGTGCATAATGATGTGAGTGCATTTGGTACTGATT
TAGTGAGAGATGGGCCATGGAGTGGAGTGGAATATGAGAGTAGGGTAAGTTGAGATGGTA
TATACTGTAGTATCCGTGTGCGTATGACATATCAGTATACAAGTGAAGGTGAGTGTGGCAA
GTGGCGGTGGTGGTAGTGGTGGTATAGAGTGGTAGGTATGTATGTATTATTTACGATCATT
TGTTAACGTTTCAATATGGAGGGTAGAACAACAGTACAGTGAGTAGGACATGGTGGATGGT
AGGGTAATAGTAGGGTAAGTGGTAGTGGAGTTGGATATGGGTAATTGG

Chr 12-R
ATTGGGTTCATTGCTCTAGAGTCAATTGTTTTTGTATTATTGTTGAAGAATAGAATATTTTTAT
GTTTAGGTGATTTTAGTGGTGATTTTTCTGTAATATTGGCATAAGTGTATTTAAATTGAGTGG
TTAGTATATGGTGCAAAAGTAATATAACGTATGTATTAAGAGCATTTTTACAATATTCGAGGC
CACTGAATGAGATATAGATATTAAAATGTGGATAATCATGGGATTTATGGGTAAATGGCACA
GAGTATAGACCGCTGAGGCAAGTGCCGTGCATAATGATGTGAGTGCATTTGGCACTGATTT
AGTGAGAGATGGGCCATGGAGTGGAGTGGAATATGAGAGTAGGGTAAGTTGAGATGGTAT
ATACTGTAGTATCCGTGTGCGTATGACATATCAGTATACAAGTGAAGGTGAGTGTGGCAAG
TGGTGGTGATGGTATAGAGTGATAGGGTAAGTATATGTGTATTGTTTACGATCATTTGTTAA
CGTTTCAATATGGTGGGTAGAACAACAGTATGGTGAGTAGTAGATGGGAGATGGTAGAGG
AATGGCAGCAGGGTAAGTGGTGGCGGAGTTGGATATGGGTAATTGGAGGGTAACGGTTAT
GGTGGACGGTGGGTTGGTGGTAGGAAGTAGAGAGGTGGATGGTAGTTGGGAGTGGTATA
GTTGAATGAGACAGGGTAACGAGTGGGGAGTAGGGTAAT

Chr 10-R
ATTGCAAAGAGTGATAAAGATTTCGTTATTGGGTTCATTGCTCTAGAGTCAATTGTTTTTGTA
TTATTGTTGAAGAATAGAATATTTTTATGTTTAGGTGATTTTAGTGGTGATTTTTCTGTAATAT
TGGCATAAGTGTATTTAAATTGAGTGGTTAGTATATGGTGCAAAAGTAATATAACGTATGTA
TTAAGAGCATTTTTACAATATTCGAGGCCACTGAATGAGATATAGATATTAAAATGTGGATA
ATCATGGGATTTATGGGTAAATGGCACAGAGTATAGACCGCTGAGGCAAGTGCCGTGCAT
AATGATGTGAGTGCATTTGGCACTGATTTAGTGAGAGATGGGCCATGGAGTGGAGTGGAA
TATGAGAGTAGGGTAAGTTGACATGGTATATACTGTAGTATCCGTGTGCGTATGACATATCA
GTATACAAGTGAAGGTGAGTGTGGCAAGTGGTGGTGATGGTATAGAGTGATAGGGTAAGT
ATATGTGTATTATTTACGATTATTTGTTAACGTTTCAATATGGAGGGTAGAACAACAGTACAG

TGAGTAGGACATGGTGGATGGTAGGGTAATAGTAGGGTAATGGTAGTGGAGTTGGATATG
GGTAATTGGAGGGTAACGGTTAT

Chr 12-R
TCGTTATTGGGTTCATTGCTCTAGAGTCAATTGTTTTTGTATTATTGTTGTAGAATAGAATAT
TTTTATGTTTAGGTGATTTTAGTGGTGATTTTTCTGTAATATTGGCATAAGTGTATTTAAATTG
AGTGGTTAGTATATGGTGCAAAAGTAATATAACGTATGTATTAAGAGCATTTTTACAATATTC
GAGGCCACTGAATGAGATATAGATATTAAAATGTGGATAATCATGGGATTTATGGGTAAATG
GCACAGAGTATAGACCGCTGAGGCAAGTGCCGTGCATAATGATGTGAGTGCATTTGGCAC
TGATTTAGTGAGAGATGGGCCATGGAGTGGAGTGGAATATGAGAGTAGGGTAAGTTGAGA
TGGTATATACTGTAGTATCCGTGTGCGTATGACATATCAGTATACAAGTGAAGGTGAGTGT
GGCAAGTGGTGGTGATGGTATAGAGTGATAGGGTAAGTGTATGTGTATTGTTTACGATCAT
TTGTTAACGTTTCAATATGGTGGGTAGAACAACAGTATGGTGAGTAGTAGATGGGAGATGG
TAGAGGAATGGCAGGGTAAGTGGTGGCGGAGTTGGAT

Chr 7-L
GTTATTGGGTTCATTGCTCTAGAGTCAATTGTTTTTGTATTATTGTTGAAGAATAGAATATTT
TTATGTTTAGGTGATTTTAGTGGTGATTTTTCTGTAATATTGGCATAAGTGTATTTAAATTGA
GTGGTTAGTATATGGTGCAAAAGTAATATAACGTATGTATTAAGAGCATTTTTACAATATTCG
AGGCCACTGAATGAGATATAGATATTAAAATGTGGATAATCATGGGATTTATGGGTAAATGG
CACAGAGTATAGACCGCTGAGGCAAGTGCCGTGCATAATGATGTGAGTGCATTTGGCACT
GATTTAGTGAGAGATGGGCCATGGAGTGGAGTGGAATATGAGAGTAGGGTAAGTTGAGAT
GGTATATACTGTAGTATCCGTGTGCGTATGACATATCAGTATACAAGTGAAGGTGAGTGTG
GCAAGTGGTGGTGATGGTATAGAGTGATAGGGTAAGTATATGTGTATTGTTTACGATTATTT
GTTAACGTTTCAATATGGAGGGTAGAACAACAGTACAGTGAGTAGGACATGGTGGATGGTA
GGGTAATAGTAGGGTAATGGTAGTGGAGTTGGATATGGGTAATTGGAGGGTAACGGTTAT
GATGGGCGGTGGATGGTAGTAGTAAGTAGAGAGATGGATGGTGGTTGGAGTTGTAGAATG
GAGTGGAACAGGGTAACGAGTGGGGAGGTAGGGTAATGGAGGGTAAGTTGTGAGAAGGT
TGATCTGGGTTAGAATAGGGTTAGGGTAAGTGTTAGGGGTAGTGTGTGGGTGTGGGTGTG
GTGTGGTGTGGGTGTGGTGTGTGTGTGGGTGTGGTGTGTGTGT

Chr 12-R
GTTATTGGGTTCATTGCTCTAGAGTCAATTGTTTTTGTATTATTGTTGAAGAATAGAATATTT
TTATGTTTAGGTGATTTTAGTGGTGATTTTTCTGTAATATTGGCATAAGTGTATTTAAATTGA
GTGGTTAGTATATGGTGCAAAAGTAATATAACGTATGTATTAAGAGCATTTTTACAATATTCG
AGGCCACTGAATGAGATATAGATATTAAAATGTGGATAATCATGGGATTTATGGGTAAATGG
CACAGAGTATAGACCGCTGAGGCAAGTGCCGTGCATAATGATGTGAGTGCATTTAATCGAT
CCTAGTGAGAGATGGGCCATGGAGTGGAGTGGAATATGAGAGTAGGGTAAGTTGAGATGG
TATATACTGTAGTATCCGTGTGCGTATGACATATCAGTATACAAGTGAAGGTGAGTGTGGC
AAGTGGTGGTGATGGTATAGAGTGATAGGGTAAGTATATGTGTATTGTTTACGATCATTTGT
TAACGTTTCAATATGGTGGGTAGAACAACAGTATGGTGAGTAGTAGATGGGAGATGGTAGA
GGAATGGCAGGGTAAGTGGTGGCGGAGTTGGATATGGGTAATTGGAGGGTAACGGTTATG
GTGGACGGTGGGTTGGTGGTAGGAAGTAGAGAGGTGGATGGTAGTTGTAGGTGGTATAGT
TGAATGAGACAGGGTAACGAGTGGGGAGTAGGGTAATGGAGGGTAAGTTGAGAGACAGG
TTGATCAGGGTTAGAGTAGGGTAGTGTTAGGGTTAGGTGTGTGTGTGTGTGGGTGTGG
TGTGTGGGTGTGTG

Chr 4-L
GCAAAGAGTGATAAAGATTTCGTTATTGGGTTCATTGCTCTAGAGTCAATTGTTTTTGTATTA
TTGTTGAAGAATAGAATATTTTTATGTTTAGGTGATTTTAGTGGTGATTTTTCTGTAATATTG

GCATAAGTGTATTTAAATTGAGTGGTTAGTATATGGTGCAAAAGTAATATAACGTATGTATTA
AGAGCATTTTTACAATATTCGAGGCCACTGAATGAGATATAGATATTAAAATGTGGATAATC
ATGGGATTTATGGGTAAATGGCACAGAGTATAGACCGCTGAGGCAAGTGCCGTGCATAAT
GATGTGAGTGCATTTGGCACTGATTTAGTGAGAGATGGGCCATGGAGTGGAGTGGAATAT
GAGAGTAGGGTAAGTTGAGATGGTATATACTGTAGTATCCGTGTGCGTATGACATATCAGT
ATACAAGTGAAGGTGAGTGTGGCAAGTGGCGGTGGTGGTAGTGGTGGTATAGAGTGGTAG
GGTAAGTATGTATGTATTATTTACGATCATTTGTTAACGTTTCAATATGGAGGGTAGAACAA
CAGTACAGTGAGTAGGACATGGTGGATGGTAGGGTAATAGTAGGGTAAGTGGTAGTGGAG
TTGGATATGGGTAATTGGAGGGTAACGGTTATGGTGGACGGTGGTTAGTGGTAAGTAGAG
AGATGGATGGTGGTTGGGAGTGGATGGTTGAGTGGGGCAGGGTAACGAGTGGGGAGGTA
GGGTAATGTGAGGGTAGGTTTGGAGACAGGTAAAATCAGGGTTAGAATAGGGTAGTGTTA
GGGGTAGTGTGTGGTGTGTGGGTGTGGGTGTGGTGTGTGGGTGTGGGTGTGGTGTGGGT
GTGGGTGTGGTGTGGTGTGGTGTGTGGTGTGTGGGTGTGGGTGTGTGGGTGTGTGGGTG
TGGGTGTGGTGTGTGTGGGTTTGTGTGGTGTGGGTGTGGGTGTGGTGTGGTGTGTGGGT
GTGGGTGTGGTGTGGGTGTGGTGTGGGTGTGGTGTGGG

Chr 10-R
GTTATTGGGTTCATTGCTCTAGAGTCAATTGTTTTTGTATTATTGTTGAAGAATAGAATATTT
TTATGTTTAGGTGATTTTAGTGGTGATTTTTCTGTAATATTGGCATAAGTGTATTTAAATTGA
GTGGTTAGTATATGGTGCAAAAGTAATATAACGTATGTATTAAGAGCATTTTTACAATATTCG
AGGCCACTGAATGAGATATAGATATTAAAATGTGGATAATCATGGGATTTATGGGTAAATGG
CACAGAGTATAGACCGCTGAGGCAAGTGCCGTGCATAATGATGTGAGTGCATTTGGCACT
GATTTAGTGAGAGATGGGCCATGGAGTGGAGTGGAATATGAGAGTAGGGTAAGTTGAGAT
GGTATATACTGTAGTATCCGTGTGCGTATGACATATCAGTATACAAGTGAAGGTGAGTGTG
GCAAGTGGTGGTGATGGTATAGAGTGATAGGGTAAGTATATGTGTATTGTTTACGATCATTT
GTTAACGTTTCAATATGGAGGGTAGAACAACAGTACAGTGAGTAGGACATGGTGGATGAAG
GTAGGGTAATAGTAGGGTAAT

Chr 12-R
CGTTATTGGGTTCATTGCTCTAGAGTCAATTGTTTTTGTATTATTGTTGAAGAATAGAATATT
TTTATGTTTAGGTGATTTTAGTGGTGATTTTTCTGTAATATTGGCATAAGTGTATTTAAATTG
AGTGGTTAGTATATGGTGCAAAAGTAATATAACGTATGTATTAAGAGCATTTTTACAATATTC
GAGGCCACTGAATGAGATATAGATATTAAAATGTGGATAATCATGGGATTTATGGGTAAATG
GCACAGAGTATAGACCGCTGAGGCAAGTGCCGTGCATAATGATGTGAGTGCATTTGGCAC
TGATTTAGTGAGAGATGGGCCATGGAGTGGAGTGGAATATGAGAGTAGGGTAAGTTGAGA
TGGTATATACTGTAGTATCCGTGTGCGTATGACATATCAGTATACAAGTGAGGTGAGTGTG
GCAAGTGGTGGTGATGGTATAGAGTGATAGGGTAAGTATATGTGTATTGTTTACGATCATTT
GTTAACGTTTCAATATGGTGGGTAGAACAACAGTATGGTGAGTAGTAGATGGGAGATGGTA
GAATAATGGC

Chr 5-R
AGTGATAAAGATTTCGTTATTGGGTTCATTGCTCTAGAGTCAATTGTTTTTGTATTATTGTTG
AAGAATAGAATATTTTTATGTTTAGGTGATTTTAGTGGTGATTTTTCTGTAATATTGGCATAA
GTGTATTTAAATTGAGTGGTTAGTATATGGTGCAAAAGTAATATAACGTATGTATTAAGAGC
ATTTTTACAATATTCGGGGCCACTGAATGAGATATAGATATTAAAATGTGGATAATCATGGG
ATTTATGGGTAAATGGCACAGAGTATAGACCGCTGAGGCAAGTGCCGTGCATAATGATGTG
AGTGCATTTGGCACTGATTTAGTGAGAGATGGGCCATGGAGTGGAGTGGAATATGAGAGT
AGGGTAAGTTGAGATGGTATATACTGTAGTATCCGTGTGCGTATGACATATCAGTATACAA
GTGAAGGTGAGTGTGGCAAGTGGTGGTGATGGTATAGAGTGATAGGGTAAGTATATGTGT

ATTGTTTACGATCATTTGTTAACGTTTCAATATGGTGGTAGAACAACAGTATAGTGAGTAGG
ACATGGTGGATGGTAGGGTAATGGTAGGGTAAGTGGTGG

Chr 5-R

CGTTATTGGGTTCATTGCTCTAGAGTCAATTGTTTTTGTATTATTGTTGAAGAATAGAATATT
TTTATGTTTAGGTGATTTTAGTGGTGATTTTTCTGTAATATTGGCATAAGTGTATTTAAATTG
AGTGGTTAGTATATGGTGCAAAAGTAATATAACGTATGTATTAAGAGCATTTTTACAATATTC
GAGGCCACTGAATGAGATATAGATATTAAAATGTGGATAATCATGGGATTTATGGGTAAATG
GCACAGAGTATAGACCGCTGAGGCAAGTGCCGTGCATAATGATGTGAGTGCATTTGGCAC
TGATTTAGTGAGAGATGGGCCAAAACTGGGAGTGGAGTGGAATATGAGAGTAGGGTAAGT
TGAGATGGTATATACTGTAGTATCCGTGTGCGTATGACATATCAGTATACAAGTGAAGGTG
AGTGTGGCAAGTGGTGGTGATGGTATAGAGTGATAGGGTAAGTATATGTGTATTGTTTACG
ATCATTTGTTAACGTTTCAAGATGGTAGAACAACAGTATAGTGGAGGACATGGTGGATGGT
AGGGTAAACGGGAGGGGAGAAGTGGTGGTGGAGTTGGATATGGAATCGGAGGGTAACGG
TTATGGTGGACGGTGACTTGTGTGGTAGTAAATAGAGATGGATGGTGGTTGGGAGTGGTA
TAGTTGAATGGGACAGGGTAACGACTGGGAGGTAGGGTAATGGAGGTAAGTTTGGA

Chr 10-R

GTTATTGGGTTCATTGCTCTAGAGTCAATTGTTTTTGTATTATTGTTGAAGAATAGAATATTT
TTATGTTTAGGTGATTTTAGTGGTGATTTTTCTGTAATATTGGCATAAGTGTATTTAAATTGA
GTGGTTAGTATATGGTGCAAAAGTAATATAACGTATGTATTAAGAGCATTTTTACAATATTCG
AGGCCACTGAATGAGATATAGATATTAAAATGTGGATAATCATGGGATTTATGGGTAAATGG
CACAGAGTATAGACCGCTGAGGCAAGTGCCGTGCATAATGATGTGAGTGCATTTGGCACT
GATTTAGTGAGAGATGGGCCATGGAGTGGAGTGTGAAGTAGGGTAAGTTTGAGAGTGGTA
TACTGTAGCATCTGTGTGCGTATGTCATCTCAATATACAAGTGATGGTGAGTATCTGGCATG
TGGTGGTGGGATTAGTGGTAGGGTAAGTATGTGTGTATTATTTACTTATTATTTGTTAACGT
TTCAATATGGTGGTAGAACAACAGTATAGTGAGTAGGACATGGTGGATGGTAGGGTAATGG
TAGGGTAAGTGGTGGTGGAGTTGGATATGGGTAATTGGAGGGTAACGGTTATGGTGGACG
GTAACTTGTGTGGTAGTAAGTAGAGAGATGGATGGTGGTTGGGAGTGGTATAGTTGAATG
GGACAGGGTAACGACTGGGGAGGTAGGGTAATGGAGGGTAAGTTTGGAGACAGGTTGGT
CAGGGTTAGAGTAGGGTAGCGTTAGGGTTAGGGTTGTGTTAAGGGTGTGGGTGTGGTGTG
TGGGTGTGGTGTGTGGGTGTGGTGTGGGTGTGGTGTGGGTGTGGTGTGGGTGTGGTGTG
TGGGTGTGGGTGT

Chr 14-R

CGTTATTGGGTTCATTGCTCTAGAGTCAATTGTTTTTGTATTATTGTTGAAGAATAGAATATT
TTTATGTTTAGGTGATTTTAGTGGTGATTTTTCTGTAATATTGGCATAAGTGTATTTAAATTG
AGTGGTTAGTATATGGTGCAAAAGTAATATAACGTATGTATTAAGAGCATTTTTACAATATTC
GAGGCCACTGAATGAGATATAGATATTAAAATGTGGATAATCATGGGATTTATGGGTAAATG
GCACAGAGTATAGACCGCTGAGGCAAGTGCCGTGCATAATGATGTGAGTGCATTTGGCAC
TGATTTAGTGAGAGATGGGCCATGGAGTGGAGTGGAATATGAGAGTAGGGTAAGTTGAGA
TGGTATATACTGTAGTATCCGTGTGCGTATGACATATCAGTATACAAGTGAAGGTGAGTGT
GGCATGTGGTGGTGGGATTAGAGTGGTAGGGTAAGTATATGTGTATTATTTACGATCATTT
GTTAACGTTTCAATATGGTGGGGTGAACAACAGTATAGTGAGTAGCAGATGGGGGATGGTA
GGGTAATGGCAGGGTAAGTGGTAGTGGGGTTGGATATGGGTAATTGGAGGGTAACGGTTA
TGGTGGGCGGTGGTTAGTGGTAAGTAGAGAGATGGATGGTGGTTGGAGTTGTAGAATGGA
ATGG

Chr 10-R
CGTTATTGGGTTCATTGCTCTAGAGTCAATTGTTTTTGTATTATTGTTGAAGAATAGAATATT
TTTATGTTTAGGTGATTTTAGTGGTGATTTTTCTGTAATATTGGCATAAGTGTATTTAAATTG
AGTGGTTAGTATATGGTGCGAAAGTAATATAACGTATGTATTAAGAGCATTTTTACAATATTC
GAGGCCACTGAATGAGATATAGATATTAAAATGTGGATAATCATGGGATTTATGGGTAAATG
GCACAGGGTATAGACCGCTGAGGCAAGTGCCGTGCATAATGATGCGAGTGCATTTGGTAC
TGATGGTGAGAGATGGGTGATGGAGTGGAATGTGAGAGTAGGGTAATTTTTGAGAGTGGT
ATATACTGTAGCATCCGTGTGCATATGCCATATCAGTATACAAGTGCAAGTGAGTATGGCAT
GTGGTGGTGGGATTAGAGTGAATAAAGATATGTGTATTATTTACGATTATTTGTTAACGTTT
CAATATGGAGGGTAGAACAACAGTACAGTGAGTAGGACATGGTGGATGGTAGGGTAATAG
TAGGGTAATGGTAGTGGAGTTGGATATGGGTAATTGGAGGGTAACGGTTATGGTGGACGG
TGGATGGTAGTAGTAAGTAGAGAGATGGATGGTGGTTGGGAGTGGTATAATGAAATGGGA
CAGGGTAACGAGTGGGGAGGTAGGGTAATGGAGGGTACGTTAAGAGACAGGTTTATCAGG
GTTGGATTAGAATAGGGTTAGGGTAGTGTTAGGGTAGTGTTAG

Chr 4-R
GTTATTGGGTTCATTGCTCTAGAGTCAATTGTTTTTGTATTATTGTTGAAGAATAGAACATTT
TTATGTTTAGGTGATTTTAGTGGTGATTTTTCTGTAATATTGGCATAAGTGTATTTAAATTGA
GTGGTTAGTATATGGTGCAAAAGTAATATAACGTATGTATTAAGAGCATTTTTACAATATTCG
AGGCCACTGAATGAGATATAGATATTAAAATGTGGATAATCATGGGATTTATGGGTAAATGG
CACAGAGTATAGACCGCTGAGGCAAGTGCCGTGCATAATGATGTGAGTGCATTTGGCACT
GATTTAGTGAGAGATGGGCCATGGAGTGGAGTGGAATATGAGAGTAGGGTAAGTTGAGAT
GGTATATACTGTAGTATCCGTGTGCGTATGACATATCAGTATACAAGTGAAGGTGAGTGTG
GCAAGTGGTGGTGATGGTATAGAGTGATAGGGTAAGTATATGTGTATTGTTTACGATTATTT
GTTAACGTTTCAACATGGAGGGTAGAACAACAGTACAGTGAGTAGGACATGGTGGATGGTA
GGGTAAGTGGTAGTGGAGTTGGATATGGGTAATTGGAGGGGAACGGTTATGGTGGACGGT
CGGTTGGTGGTAGTACACAGGGGGATGGATGGTGGTTGGGGTGGTATAGTTGAA

Chr 4-L
GTTATTGGGTTCATTGCTCTAGAGTCAATTGTTTTTGTATTATTGTTGAAGAATAGAATATTT
TTATGTTTAGGTGATTTTAGTGGTGATTTTTCTGTAATATTGGCATAAGTGTATTTAAATTGA
GTGGTTAGTATATGGTGCAAAAGTAATATAACGTATGTATTAAGAGCATTTTTACAATATTCG
AGGCCACTGAATGAGATATAGATATTAAAATGTGGATAATCATGGGATTTATGGGTAAATGG
CACAGAGTATAGACCGCTGAGGCAAGTGCCGTGCATAATGATGTGAGTGCATTTGGCACT
GATTTAGTGAGAGATGGGCCATGGAGTGGAGTGGAATATGAGAGTAGGGTAGTTTAATATG
GTATATACTGTAGTATCCGTGTGCGTATGACATATCAGTATACAAGTGAAGGTGAGTGTGG
CAAGTGGTGGTGATGGTATAGAGTGATAGGGTAAGTATATGTGTATTGTTTACGATCATTTG
TTAACGTTTCAATATGGAGGGTAGAACAACAGTACAGTGAGTAGGACATGGTGGATGGTAG
GGTAATAGTAGGGTAAGTGGTAGTGGAGTTGGATATGGGTAATTGGAGGGTAACGGTTAT
GGTGGACGGTGGTTAGTGGTAAGTAGAGAGATGGATGGTGGTTGGGAGTGGATGGTTGA
G

Chr 2-R
ATTGGGTTCATTGCTCTAGAGTCAATTGTTTTTGTATTATTGTTGAAGAATAGAATATTTTTAT
GTTTAGGTGATTTTAGTGGTGATTTTTCTGTAATATTGGCATAAGTGTATTTAAATTGAGTGG
TTAGTATATGGTGCAAAAGTAATATAACGTATGTATTAAGAGCACTTTACAGTATTCGAGGC
CACTGAATGAGATATAGATATTAAAATGTGGATAATCATGGGATTTATGGGTAAATGGCACA
GAGTATAGACCGCTGAGGCAAGTGCCGTGCATAATGATGTGAGTGCATTTGGCACTGATTT
AGTGAGAGATGGGCCATGGAGTGGAGTGGAATATGAGAGTAGGGTAAGTTGAGATGGTAT
ATACTGTAGTATCCGTGTGCGTATGACATATCAGTATACAAGTGAAGGTGAGTGTGGCAAG
TGGTGGTGATGGTATAGAGTGATAGGGTAAGTATATGTGTATTGTTTACGATGATTTGTTAA

CGTTTCAATATGGAGGGTAGAACAACAGTACAGTGAGTAGGACATGGTGGATGGTAGGGT
AATAGTAGGGTAAGTGGTAGTGGGATGGATATGGGTAATTGGAGGGTAACGGTTATGGTG
GACGGTGGTTAGTGGTAAGTAGAGAGATGATGGATGGTGGTTGGGAGTGGTATGGTTGAA
TGAGACAGGGTAACGAGTGGGGAGGTAGGGTAATGGAGGGTAGGTTTGGA

Chr 5-R
GTTATTGGGTTCATTGCTCTAGAGTCAATTGTTTTTGTATTATTGTTGAAGAATAGAATATTT
TTATGTTTAGGTGATTTTAGTGGTGATTTTTCTGTAATATCGGCATAAGTGTATTTAAATTGA
GTGGTTAGTATATGGTGCAAAAGTAATATGGATGTATGTATTAAGAGCATTTTTACAATATTC
GAGGCCACTGAATGAGATATAGATATTAAAATGTGGATAATCATGGGATTTAATGCAATGGC
ACAGAGTATAGACCGCTGAGGCAAGTGCCGTGCATAATGATGTGAGTGCATTTGGCACTG
ATTTAGTGAGAGATGGGCCATGGAGTGGAGTGGAATATGAGAGTAGGGTAAGTTGAGATG
GTATATACTGTAGTATCCGTGTGCGTATGACATATCAGTATACAAGTGAAGGTGAGTGTGG
CAAGTGGTGGTGATGGTATAGAGTGATAGGGTAAGTATATGTGTATTGTTTACGATCATTTG
TTAACGTTTCAATATGGTGGTAGAACAACAGTATAGTGAGTAGGACATGGTGGATGGTAGG
GTAATGGTAGGGTAAGTGGTGGTGGAGTTGGATATGGGTAATTGGAGGATAACGGTTATG
GTGGACGGTAACTTGTGTGGTAGTAAGTAGAGAGATGGATGGTGGTTGGGAGTGGTATAG
TTGAATGGGACAGGGTAACGACTGGGGAGGTAGGGT

Chr 12-R
CGTTATTGGGTTCATTGCTCTAGAGTCAATTGTTTTTGGTATTATTGTTGAAGAATAGAATAT
TTTTATGTTTAGGTGATTTTAGTGGTGATTTTTCTGTAATATTGGTATAAGTGTATTTAAATTG
AGTGGTTAGTATATGGTGCAAAAGTAATATAACGTATGTATTAAGAGCATTTTTACAATATTC
GAGGCCACTGAATGAGATATAGATATTAAAATGTGGATAATCATGGGATTTATGGGTAAATG
GCACAGAGTATAGACCGCTGAGGCAAGTGCCGTGCATAATGATGTGAGTGCATTTGGCAC
TGATTTGTAGAGATGGGCGATGGAGTGGAGTGGAATATGAGAGTAGGTAAGTTGAGATGG
TATATACTGTAGTATCCGTGTGCGTATGACATATCAGTATACAAGTGAAGGTGAGTGTGGC
AAGTGGTGGTGATGGTATAGAGTGATAGGGTAAGTATATGTGTATTGTTTACGATCATTTGT
TAACGTTTCAATATGGTGGGTAGAACAACAGTATGGTGAGTAGTAGATGGGAGATGGTAGA
GGAATGGCAGGGTAAGTGGTGGCGGAGTTGGATATGGGTAATTGGAGGGTAACGGTTATG
GTGGACGG

Chr 13-L
TCGTTATTGGGTTCATTGCTCTAGAGTCAATTGTTTTTGTATTATTGTTGAAGAATAGAATAT
TTTTATGTTTAGGTGATTTTAGTGGTGATTTTTCTGTAATATTGGCATAAGTGTATTTAAATTG
AGTGGTTAGTATATGGTGCAAAAGTAATATAACGTATGTATTAAGAGCATTTTTACAATATTC
GAGGCCACTGAATGAGATATAGATATTAAAATGTGGATAATCATGGGATTTATGGGTAAATG
GCACAGAGTATAGACCGCTGAGGCAAGTGCCGTGCATAATGATGTGAGTGCATTTGGCAC
TGATTTAGTGAGAGATGGGCCATGGAGTGGAGTGGAATATGAGAGTAGGGTAGTTTATATG
GTATATACTGTAGTATCCGTGTGCGTATGACATATCAGTATACAAGTGAAGGTGAGTGTGG
CAAGTGGTGGTGATGGTATAGAGTGATAGGGTAAGTATATGTGTATTGTTTACGATCATTTG
TTAACATTTCAATATGTTGGGTAGAACAACAGTATAGTGAGTAACAAGATGGGGCATGGTA
GGGTAATAGTAGGGTAAGTGGTAGTGGAGTTGGATATGGGTAATTGGAGGGTAACGGTTA
TGGTGGACGGTGGTTAGTGGTAAGTAGAGAGATGATGGATGGTGGTTGGGAGTGGTATGG
TTGAATGAGACAGGGTAACGAGTGGGGAGGTAGGGTAATGGAGGGTAGGTTTGGAGACA
GGTTCATCAGGGTTAGAATAGGGTACTGTTAGGATTGTGTTAGGGTG

Chr 2-L
CGTTATTGGGTTCATTGCTCTAGAGTCAATTGTTTTTGTATTATTGTTGAAGAATAGAATATT
TTTATGTTTAGGTGATTTTAGTGGTGATTTTTCTGTAATATTGGCATAAGTGTATTTAAATTG
AGTGGTTAGTATATGGTGCAAAAGTAATATAACGTATGTATTAAGAGCATTTTTACAATATTC

GAGGCCACTGAATGAGATATAGATATTAAAATGTGGATAATCATGGGATTTATGGGTAAATG
GCACAGAGTATAGACCGCTGAGGCAAGTGCCGTGCATAATGATGTGAGTGCATTTGGCAC
TGATTTAGTGAGAGATGGGCCATGGAGTGGAGTGGAATATGAGAGTAGGGTAAGTTGAGA
TGGTATATACTGTAGTATCCGTGTGCGTATGACATATCAGTATACAAGTGAAGGTGAGTGT
GGCAAGTGGTGGTGATGGTATAGAGTGATAGGGTAAGTATATGTGTATTGTTTACGATCAT
TTGTTAACGTTTCAATATGGAGGGTAGAACAACAGTATGGTGAGTAGCAGATGGTGGATGG
TAGAGTAATGGCAAGGTAAGTGGTAGTGAAGTTGAATATGGCTAATTGGAGGTAACGGTTA
TGGTGGACGGTTGATTGGTGGTAGTAAGTAGAGGGATGGATGGTGGTTGGGAGTGGTATG
GTTGAA

Chr 14-R
CGTTATTGGGTTCATTGCTCTAGAGTCAATTGTTTTTGTATTATTGTTGAAGAATAGAATATT
TTTATGTTTAGGTGATTTTAGTGGTGATTTTTCTGTAATATTGGCATAAGTGTATTTAAATTG
AGTGGTTAGTATATGGTGCAAAAGTAATATAACGTATGTATTAAGAGCATTTTTACAATATTC
GAGGCCACTGAATGAGATATAGATATTAAAATGTGGATAATCATGGGATTTATGGGTAAATG
GCACAGAGTATAGACCGCTGAGGCAAGTGCCGTGCATAATGATGTGAGTGCGTTTGGCAC
TGATTTAGTGAGAGATGGGCCATGGAGTGGAGTGGAATATGAGAGTAGGGTAAGTTGAGA
TGGTATATACTGTAGTATCCGTGTGCGTATGACATATCAGTATACAAGTGAAGGTGAGTGT
GGCAAGTGGTGGTGATGGTATAGAGTGATAGGGTAAGTATATGTGTATTGTTTACGATCAT
TTGTTAACGTTTCAATATGGTGGATACAATATATAGTGAGTAGCAGATGGTGGATGGTAAAG
TAATGGC

Chr 4-R
GTTATTGGGTTCATTGCTCTAGAGTCAATTGTTTTTGTATTATTGTTGAAGAATAGAATATTT
TTATGTTTAGGTGATTTTAGTGGTGATTTTTCTGTAATATTGGCATAAGTGTATTTAAATTGA
GTGGTTAGTATATGGTGCAAAAGTAATATAACGTATGTATTAAGAGCACTTTTACAATATTC
GAGGCCACTGAATGAGATATAGATATTAAAATGTGGATAATCATGGGATTTATGGGTAAATG
GCACAGAGTATAGACCGCTGAGGCAAGTGCCGTGCATAATGATGTGAGTGCATTTGGCAC
TGATTTAGTGAGAGATGGGCCATGGAGTGGAGTGGAATATGAGATAGGTAAGTTGAGATG
GTATATACTGTAGTATCCGTGTGCGTATGACATATCAGTATACAAGTGAAGGTGAGTGTGG
CAAGTGGTGGTGATGGTATAGAGTGATAGGGTAAGTATATGTGTATTGTTTACGATCATTTG
TTAGCGTTTCAATAGTGGTGGGTAGGGCAATAGTATGGTGAGTAGTAGATGGGAGATGGTA
GGGTAAGTGGTAGTGGAGTTGGATATGGGTAATTGGAGGGTAACGGTTATGGTGGACGGT
CGGTTGGTGGTAGTACACAGGGAGATGGATGGTGGTTGGGGTGGTATAGTTGAATGAGTC
AGGGTAACGAGTGGGAGGTAGGGTAATGGAGGGTAAGTTGAGAGACAGGTTGGTCAGGG
TTGGATTGTGTTAGTGTTAGGGTTAGGGTTGTGTGTGGTGTGGTGTGTGGGTGTGGTGTGT
GGGTGTGGGTGTGGTGTGGGTGAGGGCGTG

Chr 3-R
CGTTATTGGGTTCATTGCTCTAGAGTCAATTGTTTTTGTATTATTGTTGAAGAATAGAATATT
TTTATGTTTAGGTGATTTTAGTGGTGATTTTTCTGTAATATTGGCATAAGTGTATTTAAATTG
AGTGGTTAGTATATGGTGCAAAAAGTAATATAACGTATGTATTAAGAGCATTTTTACAATATT
CTAGGCCACTGAATGAGATATAGATATTAAAATGTGGATAATCATGGGATTTATGGGTATGG
TACATGGAGGACACTGAGGCAAGTGCCGTGCATAATGTGATGTGAGTGCATTTGGCACTG
ATTTAGTGAGAGATGGGCCATGGAGTGGAGTGGAATATGAAAGAGCAAGGGTAAGTTGAG
ACGGGTATATATACTGTATAGTATCCGTGTGCGTATGACATATCAGTATACAAGTGAAGGTG
AGTGTGGCAAGTGGTGGTGATGGTATAGAGTGATAGGGTAAGTATATGTGTATTGTTTACG
ATCATTTGTTAACGTTTCAATATGGTGGGTGAACAACAGTACAGTGAGTAGGACAT

Chr 8-R
GTTATTGGGTTCATTGCTCTAGAGTCAATTGTTTTTGTATTATTGTTGAAGAATAGAATATTT
TTATGTTTAGGTGATTTTAGTGGTGATTTTTCTGTAATATTGGCATAAGTGTATATAAATTAA
GTGGTTAGTATACGGTGTAAAAGTGGTATAACGTATGTATTAAGAGCAGTTATACAATATTT
GGGGCCACTGAATGAGATATAGATATTAAAATGTGGATAATCATGGGATTTATGGGTAAAT
GGCACAGAGTATAGACCGCTGAGGCAAGTGCCGTGCATAATGATGTGAGTGCATTTGGCA
CTGATTTAGTGAGAGATGGGCCATGGAGTGGAGTGGAATATGAGAGTAGGGTAAGTTGAG
ATGGTATATACTGTAGTATCCGTGTGCGTATGACATATCAGTATACAAGTGAAGGTGAGTGT
GGCAAGTGGTGGTGATGGTATAGAGTGATAGGGTAAGTATATGTGTATTGTTTACGATTATT
TGTTAACGTTTCAACATGGAGGGTAGAACAACAGTACAGTGAGTAGGACATGGTGGATGGT
AGGGTAATGGCAGGGTAATGGTAGTAGAGTTGGATATGGGTAATTGGAGGGTAACGGTTA
TGATGGGCGGTGGATGGTAGTAGTAAGTAGAGAGATGGATGGTGGTTGGGAGTGGTATGG
TTGAGTGGGGCAGGGTAACGAGTGGGGAGGTAGGGTAATGGAGGGTAGGTTAAGAGACA
GGTTAGATAGGGTGGTGTGTGGTGTGTGGGTGTGGTGTGGTGTGGGTGTGGGTGTGGTG
TGTGGGTGTGGTGTGTGTGGGTGTGGGTGTGGTGTGGGTGTGGGTGTGTGTGGGTGTGT
GGGTGTGGGTGAGTG

Chr 7-L
CGTTATTGGGTTCATTGCTCTAGAGTCAATTGTTTTTGTATTATTGTTGAAGAATAGAATATT
TTTATGTTTAGGTGATTTTAGTGGTGATTTTTCTGTAATATTGGCATAAGTGTATTTAAATTG
AGTGGTTAGTATATGGTGCAAAAGTAATATAACGTATGTATTAAGAGCATTTTTACAATATTC
GAGGCCACTGAATGAGATATAGATATTAAAATGTGGATAATCATGGGATTTATGGGTAAATG
GCACAGAGTATAGACCGCTGAGGCAAGTGCCGTGCATAATGATGTGAGTGCATTTGGCAC
TGATTTAGTGAGAGATGGGCCATGGAGTGGAGTGGAATATGAGAGTAGGGTAAGTTGAGA
TGGTATATACTGTAGTATCCGTGTGCGTATGACATATCAGTATACAAGTGAAGGTGAGTGT
GGCAAGTGGTGGTGATGGTATAGAGTGATAGGGTAAGTATATGTGTATTGTTTACGATTATT
TGTTAACGTTTCAATATGGAGGGTAGAACAACAGTACAGTGAGTAGGACATGGTGGATGGT
AGGGTAATAGTAGGGTAATGGTAGTGGAGTTGGATATGGGTAATTGGAGGGTAACGGTTAT
GATGGGCGGTGGATGGTAGAGAAGTAGAGAGATGGATGGTGATTGGAGTTGTAGAATGGA
ATGGAACAGGGTAACGAGTGGGGGAGGTAGGGTAATGGAGGGTAAGTTGTGAGAAGGTT
GATCTGGGTTAGAATAGGGTTAGGGTAGTGTTAGGGTAGTGTGTGGGTGTGGGTGTGGTG
TGTGGTGTGGGTGTGGTGTGTGTGGGTGTGGTGTGTGTGTGTGTGT

Chr 6-L
GTTATTGGGTTCATTGCTCTAGAGTCAATTGTTTTTGTATTATTGTTGAAGAATAGAATATTT
TTATGTTTAGGTGATTTTAGTGGTGATTTTTCTGTAATATTGGCATAAGTGTATTTAAATTGA
GTGGTTAGTATATGGTGCAAAAGTAATATAACGTATGTATTAAGAGCATTTTTACAATATTCG
AGGCCACTGAATGAGATATAGATATTAAAATGTGGATAATCATGGGATTTATGGGTAAATGG
CACAGAGTATAGACCGCTGAGGCAAGTGCCGTGCATAATGATGTGAGTGCATTTGGCACT
GATTTAGTGAGAGATGGGCCATGGAGTGGAGTGGAATATGAGAGTAGGGTAAGTTGAGAT
GGTATATACTGTAGTATCCGTGTGCGTATGACATATCAGTATACAAGTGAAGGTGAGTGTG
GCAAGTGGTGGTGGTGGTAGTGGTGGTATAGAGTGGTAGGCTCCTTTACTTCGAAGCGTG
AGGTCGTATACCTAATAAGGAAATGTAATTTATAACTTTTTATTATATTGGTCTTTTCGAGAG
CGGAAGAAGTTGTAGGCTAAGCGCAGGCTAAGCGTAGGTCCATGTTTAAAGTATCCAAGA
GAATATCCACGAATCCTGGTTCTCCTCGACTAAGCAGATAGTTAAGATACTGTGCACCATG
GAAATTGAAAACGAGCTGGACTACTTTATTTTTGCAGGCCGGAAATCAAGCGATGAATGAG
ACCTC

Chr 7-L
CGTTATTGGGTTCATTGCTCTAGAGTCAATTGTTTTTGTATTATTGTTGAAGAATAGCGTATT
TTTATTTTTTAGGTGATTTTAGTGGTGATTTTTCTGTAATATTGGCATAAGTGTATTTAAATTG

AGTGGTTAGTATATGGTGCAAAAGTAATATAACGTATGTATTAAGAGCATTTTTACAATATTC
GAGGCCACTGAATGAGATATAGATATTAAAATGTGGATAATCATGGGATTTATGGGTAAATG
GCACAGAGTATAGACCGCTGAGGCAAGTGCCGTGAATAATGATGTGGGTGCATTTAGTACT
GATTTAGTGAGAGAGATGGGCCATGGATTGGAGTGTGAGAGTAGGGGAAAGTTTGAGAGT
GGTATATACTGTAGCATCCGTGTGCGTATGACCGATCAGAATACAAGTGAGGATGGCTATG
GCATGTGGTAGTGGGATTAGAGTGGTAGGGTAAGTGTATGTGTATTATTTACGATTATTTGT
TAACGTTTCAATATGGAGGGTAGAACAACAGTACAGTGAGTAGGACGTGGATGGTAGGGT
AATAGTAGGGTAATGGTAGTGGAGTTGGATATG

Chr 4-R
CGTTATTGGGTTCATTGCTCTAGAGTCAATTGTTTTTGTATTATTGTTGAAGAATAGAATATT
TTTATGTTTAGGTGATTTTAGTGGTGATTTTTCTGTAATATTGGCATAAGTGTATTTAAATTG
AGTGGTTAGTATATGGTGCAAAAGTAATATAACGTATGTATTAAGAGCATTTTTACAATATTC
GAGGCCACTGAATGAGATATAGATATTAGAGATGTGGGATAATCATGGGATTTATGGGTAA
ATGGCACAGAGTATAGACCGCTGAGGCAAGTGCCGTGTATAATGATGTGAGTGCATTTGTA
CTGATTTAGTGAGAGATGGGCCATGGAGTGGAGTGGAATGTGAGAGTAGGGTAAGTTCAG
ATGGTATATACTGTAGCATCCGTGTGCGTATGGCATATCAGTATACAAGTGAGTGAGTATG
GCATGTGGTGGTGGGATTAGAGTGGTAGAGTAAGTATGTGTGTATTATTTACGATCATTTGT
TAGCGTTTCAATAGTGGTGGGTAGAACAATAGTATGGTGAGTAGTAGATGGAGATGGTAGG
GTAAGTGGTAGTGGAGTTGGATATGGGTAATTGGAGGGAACGGTTATGGGTGGATGGTCG
GTTGGTGGTAGTACACAGGGAGATGGATGGTGGTTGGGGTGGTATAGTTGAA

Chr 3-R
CGTTATTGGGTTCATTGCTCTAGAGTCAATTGTTTTTGTATTATTGTTGAAGAATAGAATATT
TTTATGTTTAGGTGATTTTAGTGGTGATTTTTCTGTAATATTGGCATAAGTGTATTTAAATTG
AGTGGTTAGTATATGGTGCAAAAGTAATATAACGTATGTATTAAGAGCATTTTTACAATATTC
GAGGCCACTGAATGAGATATAGATATTAAAATGTGGATAATCATGGGATTTATGGGTAAATG
GCACAGAGTATAGACCGCTGAGGCAAGTGCCGTGCATAATGATGTGAGTGCATTTGGCAC
TGATTTAGTGAGAGATGGGCCATGGAGTGGAGTGGAATATGAGAGTAGGGTAAGTTGAGA
TGGTATATACTGTAGTATCCGTGTGCGTATGACATATCAGTATACAAGTGAAGGTGAGTGT
GGCAAGTGGTGGTGATGGTATAGAGTGATAGGGTAAGTATATGTGTATTGTTTACGATCAT
TTGTTAACGTTTCAATATGGTGGGTGAACAACAGTACAGTGAGTAGGACATGGTGGATGGT
AGGGTAATAGTAGGGTAAGTGGTGGTGGAGTTGGATATGGGTAATTGGAGGGTAACGGTT
ATGATGGGCGGTGGATGGTGGTAGTAAGTAGAGAGATGGATGGTGGTTGGGAGTGGTATG
GTTGAGTGGGGCAGGGTAACGAGTGGGGGAGGCTGGGTAATGTGAGGGTAGGTTTGGAG
ACAGGTAAAATCAGGGTTAGAATAGGGTAGT

Chr 14-L
CGTTATTGGGTTCATTGCTCTAGAGTCAATTGTTTTTGTATTATTGTTGAAGAATAGAATATT
TTTATGTTTAGGTGATTTTAGTGGTGATTTTTCTGTAATATTGGCATAAGTGTATTTAAATTG
AGTGGTTAGTATATGGTGCAAAAGTAATATAACGTATGTATTAAGAGCATTTTTACAATATTC
GAGGCCACTGAATGAGATATAGATATTAAAATGTGGATAATCATGGGATTTATGGGTAAATG
GCACAGAGTATAGACCGCTGAGGCAAGTGCCGTGCATAATGATGTGAGTGCATTTGGCAC
TGATTTAGTGAGAGATGGGCCATGGAGTGGAGTGGAATATGAGAGTAGGGTAAGTTGAGA
TGGTATATACTGTAGTATCCGTGTGCGTATGACATATCAGTATACAAGTGAAGGTGAGTGT
GGCAAGTGGTGGTGATGGTATAGAGTGATAGGGTAAGTATATGTGTATTGTTTACGATTATT
TGTTAACGTTTCAATATGGAGGGTAGAACAACAGTATAGTGAGTAGCAGATGGTCGATGGT
AGGGTAATGGTAGTAGA

Chr 8-R

GTTATTGGGTTCATTGCTCTAGAGTCAATTGTTTTTGTATTATTGTTGAAGAATAGAATATTT
TTATGTTTAGGTGATTTTAGTGGTGATTTTTCTGTAATATTGGCATAAGTGTATTTAAATGCA
GTGGTTAGTATATGGTGCAAAAGTAATATAACGTATGTATTAAGAGCATTTTTACAATATTCG
AGGCCACTGAATGAGATATAGATATTAAAATGTGGATAATCATGGGATTTATGGGTAAATGG
CACAGAGTATAGACCGCTGAGGCGAGTGCCGTGCATAATGATGTGAGTGCATTTGGCACT
GATTTAGTGAGAGATGGGCCATGGAGTGGAGTGGAATATGAGAGTAGGGTAAGTTGAGAT
GGTATATACTGTAGTATCCATGTGCGTATGACATATCAGTATACAAGTGAAGGTGAGTGTG
GCAAGTGGTGGTGATGGTATAGAGTGATAGGGTAAGTATATGTGTATTGTTTACGATTATTT
GTTAACGTTTACATGGAGGGTAGAACAACAGTACAGTGAGTAGGACATGGTGGATGGTAG
GGTAATAGTAGGGTAATGGTAGTGGAGTTGGATATGGGTAATTGGAGGGTAACGGTTATGA
TGGGCGGTGGATGGTAGTAGTAAGTAGAGAGATGGATGGTGGTTGGGAGTGGTATGGTTG
A

Chr 12-R
GTTATTGGGTTCATTGCTCTAGAGTCAATTGTTTTTGTATTATTGTTGAAGAATAGAATATTT
TTATGTTTAGGTGATTTTAGTGGTGATTTTTCTGTAATATTGGCATAAGTGTATTTAAATTGA
GTGGTTAGTATATGGTGCAAAAGTAATATAACGTATGTATTAAGAGCATTTTTACAATATTCG
AGGCCACTGAATGAAAGATAGATATTAAAATGTGGATAATCATGGGATTTATGGGTAAATGG
CACAGAGTATAGACCGCTGAGGCAAGTGCCGTGCATAATGATGTGAGTGCATTTGGCACT
GATTTAGTGAGAGATGGGCTATGGAGTGGAGTGGAATATGAGAGTAGGGTAAGTTGAGAT
GGTATATACTGTAGTATCCGTGTGCGTATGACATATCAGTATACAAGTGAAGGTGAGTGTG
GCAAGTGGTGGTGATGGTATAGAGTGATAGGGTAAGTATATGTGTATTGTTTACGATCATTT
GTTAACGTTTCAATATGGTGGGTAGAACAACAGTATGGTGAGTAGTAGATGGGAGATGGTA
GAGGAATGGCAGGGTAAGTGGTGGCGGAGTTGGATATGGGTAATTGGAGGGTAACGGTTA
TGGTGGACGGTGGGTTGGTGGTAGGAAGTAGAAGGGTGGATGGTAGTTGGAGTGGTATA
GTTGAATGAGACAGGGTAACGAGTGGGGAGTAGGGTAATGGAGGGTAAGTTGAGAGACA
GGTTGATCAGGGTTAGAGTAG

Chr 8-R
CGTTATTGGGTTCATTGCTCTAGAGTCAATTGTTTTTGTATTATTGTTGAAGAATAGAATATT
TTTATGTTTAGGTGATTTTAGTGGTGATTTTTCTGTAATATTGGCATAAGTGTATTTAAATTG
AGTGGTTAGTATATGGTGCAAAAGTAATATAACGTATGTATTAAGAGCATTTTTACAATATTC
GAGGCCACTGAATGAGATATAGATATTAAAATGTGGATAATCATGGGATTTATGGGTAAATG
GCACAGAGTATAGACCGCTGAGGCAAGTGCCGTGCATAATGATGTGAGTGCATTTGGCAC
TGATTTAGTGAGAGATGGGCCATGGAGTGGAGTGGAATATGAGAGTAGGGTAAGTTGAGA
TGGTATATACTGTAGTATCCGTGTGCGTATGACATATCAGTATACAAGTGAAGGTGAGTGT
GGCAAGTGGTGGTGATGGTATAGAGTGATAGGGTAAGTATATGTGTATTGTTTACGATTATT
TGTTAACGTTTCAACATGGAGGGTAGAACAACAGTACAGTGAGTAGGACATGGTGGATGGT
AGGGTAATGGCAGGGTAATGGTAGTAGAGTTGGATATGGGTAATTGGAGGGTAACGGTTA
TGATGGGCGATGGTAGTAGTAAGTAGAGAGATGGATGGTGGTTGGGAGTGGTATGGTTGA
GTGGGGCAGGGTAACGAGTGGGGAGGTAGGGTAATGGAGGGTAGGTTAAGAGACAGGTT
AGATAGGGTGGTGTGTGGTGTGTGGGTGTGGTGTGGTGTGGGTGTGGGTGTGGTGTGTG
GGTGTGGTGTGTGTGGGTGTGGGTGTGGTGTGGGTGTGGGTGTGTGTGGGTGTGTGTGT
GTGGGTGTGTGTGGGTGTGGGTGTGGGTGTGTGTGGTGTGTGT

Chr 13-R
CGTTATTGGGTTCATTGCTCTAGAGTCAATTGTTTTTGTATTATTGTTGTAGAATAGAATATT
TTTATGTTTAGGTGATTTTAGTGGTGATTTTTAATATTGGCATAAGTGTATTTAAATTGAGTG
GTTAAGTATATGGTGCAAAAGTAATATAACGTATGTATTAAGAGCATTTTTACAATATTCGAG
GCCACTGAATGAGATATAGATATTAAAATGTGGATAATCATGGGATTTATGGGTAAATGGCA
CAGAGTATAGACCGCTCAGGCAAGTGCCGTGCATAATGATGTGAGTGCATTTGGCACTGAT

TTAGTGAGAGATGGGCCATGGAGTGGAGTGGAATATGAGAGTAGGTAAGTTGAGATGGTA
TATACTGTAGTATCCGTGTGCGTATGACATATCAGTATACAAGTGAAGGTGAGTGTGGCAA
GTGGTGGTGATGGTATAGAGTGATAGGGTAAGTATATGTGTATTGTTTACGATCATTTGTTA
ACGTTTCAATATGGTAGGTAGTATAGTATATGGTGAGTAGCAGATGGTGGATGGTAGAGGA
ATAGCAGGGTAAGTGGTAGTGGAGTTGGATATGGGTAATTGGAGGTAACGGTTATGGTGC
ACGATGGGTTGGTGGAGCAAGTAGAGATGGATGGTGGTTGGAGCGGTATGGTTGAAGGG
GACAGGGTAACGAGTGGGAGGTAGCGTAATGGAGGGTAAGTTAAGAGACATGCTAAATCA
GGGTAAGAATAGGGTAGGGTTAGGGTAGGGTTAGGTAGTGTTAGGGTGTGGGTGTGGTGT
GTGTGTGTGGGTGTGGTGTGTGTGGGGTGTGGTGTGTGTGTGGGTGTGGTGTGTGTGTG
GGTGTGTGGGTGTGTGGGTGTGTGTGTGGGTGTGTGGGGTGTGTGGA

Chr 3-R
GCAAAGAGTGATAAAGATTTCGTTATTGGGTTCATTGCTCTAGAGCTAATTGTTTTTGTATTA
TTGTTGAAGAATAGAATATTTTTATGTTTAGGTGATTTTAGTGGTGATTTTTCTGTAATATTG
GCATAAGTGTATTTAAATTGAGTGGTTAGTATATGGTGCAAAAGTAATATAACGTATGTATTA
AGAGCATTTTTACAATATTCGAGGCCACTGAATGAGATATAGATATTAAAATGTGGATAATC
ATGGGATTTATGGGTAAATGGCACAGGGTATAGACCGCTGAGGCAAGTGCCGTGCATAAT
GATGTGAGTGCATTTGGCACTGATTTAGTGAGAGATGGGCCATGGAGTGGAGTGGAATAT
GAGAGTAGGGTAAGTTGAGATGGTATATACTGTAGTATCCGTGTGCGTATGACATATCAGT
ATACAAGTGAAGGTGAGTGTGGCAAGTGGTGGTGATGGTATAGAGTGATAGGGTAAGTAT
GTGTGTATTGTTTACGATCATTTGTTAACGTTTCAATATGGTGGGTGAACAACAGTACAGTG
AGTAGGACATGGTGGATGGTAGGGTAATAGTAGGGTAAGTGGTGGTGGAGTTGGATATGG
GTAATTGGAGGGTAACGGTTATGATGGGCGGTGGATGGTGGT

Chr 1-L
CGTTATTGGGTTCATTGCTCTAGAGTCAATTGTTTTTGTATTATTGTTGAAGAATAGAATATT
TTTATGTTTAGGTGATTTTAGTGGTGATTTTTCTGTAATATTGGCATAAGTGTATTTAAATTG
AGTGGTTAGTATATGGTGCAAAAGTAATATAACGTATGTATTAAGAGCATTTTTACAATATTC
GAGGCCACTGAATGAGATATAGATATTAAAATGTGGATAATCATGGGATTTATGGGTAAATG
GCACAGAGTATAGACCGCTGAGGCAAGTGCCGTGCATAATGATGTGAGTGCATTTGGCAC
TGATTTAGTGAGAGATGGGCCATGGAGTGGAGTGGAATATGAGAGTAGGGTAAGTTGAGA
TGGTATATACTGTAGTATCCGTGTGCACCACATATCAGTATACAAGTGAAGGTGAGTGTGG
CAAGTGGTGGTGATGGTATAGAGTGATAGGGTAAGTATATGTGTATTGTTTACGATCATTTG
TTAGCGTTTCAATATGGTGGGTAGAAGAACAGTATGGTGAGTAGGTCATGGTGGATGGTAG
GGTAATGGTAGGGTAAGTGGCAGTGGGTTGGATATGGGGGTAATTGGAGGGTAACGGTG
GGTGAGTGGTAGTAAGTAGAGGGATGGATGGTGGTTCGG

Chr 5-R
GTTATTGGGTTCATTGCTCTAGAGTCAATTGTTTTTGTATTATTGTTGAAGAATAGAATATTT
TTATGTTTAGGTGATTTTAGTGGTGATTTTTCTGTAATATTGGCATAAGTGTATTTAAATTGA
GTGGTTAGTATATGGTGCAAAGTAGATAACGTATGTATTAAGAGCATTTTTACAGATTGAGG
CCGCTGAATGAGATATAGATATTAAAATGTGGATAATCATGGATTTATGGGTAAATGGCACA
GAGTATAGACCGCTGAGGCAAGTGCCGTGCATAATGATGTGAGTGCATTTGGCACTGATTT
AGTGAGAGATGGCTACTAGTGGAGTGGAATATGATAAATAGGGGGTAAGTTGAATATGGTA
TATACTGTAGTATCCGTGTGCGATGGAGACATATCAGTATAGAGACAAGTGAAGGTGAGTG
TGGCAAGTGGTGGTGATGGATAGAGTGATAGGGTAAGTATATGTGTATTGTTTACGATCAT
TTGTTAACGTTTCAATATGGTGGTAGAACAACAGTATAGTGAGTAGGACAT

Chr 11-R

GTTATTGGGTTCATTGCTCTAGAGTCAATTGTTTTTGTATTATTGTTGAAGAATAGAATATTT
TTATGTTTAGGTGATTTTAGTGGTGATTTTTCTGTAATATTGGCATAAGTGTATTTAAATTGA
GTGGTTAGTATATGGTGCAAAAGTAATATAACGTATGTATTAAGAGCATTTTTACAATATTCG
AGGCCACTGAATGAGATATAGATATTAAAATGTGGATAATCATGGGATTTATGGGTAAATGG
CACAGAGTATAGACCGCTGAGGCAAGTGCCGTGCATAATGATGTGAGTGCATTTGGCACT
GATTTAGTGAGAGATGGGCCATGGATTGGAGTGTGAGGGTAGGGTAACTTGAGAGTGGTA
TATACTGTAGCATCCGTGTGCGTATGACCGATCAGAATACAAGTGAGGATGGCTATGGCAT
GTGGTAGTGGGATTAGAGTGGTAGGGTAAGTATGTATGTATTATTTACGATCATTTGTTAAC
GTTTCATATGGTGGGTAGAACAACAGTATGGTGAGTAACAG

Chr 4-R
TCGTTATTGGGTTCATTGCTCTAGAGTCAATTGTTTTTGTATTATTGTTGAAGAATAGAATAT
TTTTATGTTTAGGTGATTTTAGTGGTGATTTTTCTGTAATATTGGCATAAGTGTATTTAAATTG
AGTGGTTAGTATATGGTGCAAAAGTAATATAACGTATGTATTAAGAGCATTTTTACAGGTTT
GAGGCCACTGAATGAGATATAGATATTAAAATGTGGATAATCATGGGATTTATGGGTAAATG
GCACAGAGTATAGACCGCTGAGGCAAGTGCCGTGCATAATGATGTGAGTGCATTTGGCAC
TGATTTAGTGAGAGATGGGCCATGGAGTGGAGTGGGATATGAGAGTAGGGTAAGTTGAGA
TGGTATATACTGTAGTATCCGTGTGCGTATGACATATCAGTATACAAGTGAAGGTGAGTGT
GGCAAGTGGTGGTGATGGTATAGAGTGATAGGGTAAGTATATGTGTATTGTTTACGATCAT
TTGTTAGCGTTTCAATAGTGGTGGGTAGAGCAATAGTATGGTGAGTAGTAGATGGGAGATG
GTAGGGTAAGTGGTAGTGGAGTTGGATATGGGGTAATTGGAGGGTAACGGTTATGGTGGA
CGGTCGGTTTGTTGGCGGGAGTACACAGGGAGATGGATGGTGGTTGGGGTGGTATAGTT
GGATGAGTCAGGGTAACGAGTGGGAGGTAGGGTAATGGAGGGGCTGACACAGGTTGGTC
AGGGTTGGATTGTGTTAGTGTTAGGGTTAGGGTTGTGTGTGGTGTGGTGTGTGGGTGTGG
TGTGTGGTGTGGTGGG

Chr 7-R
GTTATTGGGTTCATTGCTCTGAGGGTCAATTGTTTTTGTATTATTGTTAATAAATAGAATATT
TTTATGTTTAGGTGATTTTAGTGGTGATTTTTCTGTAATATTGGCATAAGTGTATTTAAATTG
AGTGGTTAGTATATGGTGCAAAAGTAATATAACGTATGTATTAAGAGCATTTTTACAATATTC
GAGGCCACTGAATGAGATATAGATATTAAAATGTGGATAATCATGGGATTTATGGGTAAATG
GCACAGAGTATAGACCGCTGAGGCAAGTGCCGTGCATAATGATGTGAGTGCATTTGGCAC
TGATTTAGTGAGAGATGGGCCATGGAGTGGAGTGGAATATGAGAGTAGGGTAGTTTAGTA
CTGTATATACTGTAGTATCCGTGTGCGTATGACATATCAGTATACAAGTGAAGGTGAGTGT
GGCAAGTGGTGGTGATGGTATAGAGTGATAGGGTAAGTATATGTGTATTGTTTACGATCAT
TTGTTAACATTTCAATATGTTGGGTAGAACAACAGTATAGTGAGTAACAAGATGGGGCATG
GTAGGGTAATGGCAGGGTAAGTGGTAGTGGAGTTGAATATGGGCAATTGGAGGGTAACAG
GTGGTGGATGTGGGTGAGTGGTAGTAAGTAGAGAGATGGATGGTGGTTGGGGTGTGGTAT
AGTTGAATGAGACAGGGTAACTTGTGGGGGAGTAGGGTAATGGAGGGTAGGTTAAGAGAC
AGGTTA

Chr 3-R
CGTTATTGGGTTCATTGCTCTAGAGTCAATTGTTTTTGTATTATTGTTGAAGAATAGAATATT
TTTATGTTTAGGTGATTTTAGTGGTGATTTTTCTGTAATATTGGCATAAGTGTATTTAAATTG
AGTGGTTAGTATGTGGTGCAAAAGTAATATAACGTATGTATTAAGAGCATTTTTACAATATTC
GAGGCCACTGAATGAGATATAGATATTAAAATGTGGATAATCATGGGATTTATGGGTAAATG
GCACAGAGTGTAGACCGCTGAGGCAAGTGCCGTGCATAATGATGTGAGTGCATTTGGCAC
TGATTTAGTGAGAGATGGGCCATGGAGTGGAGTGGAATATGAGAGTAGGGTAAGTTGAGA
TGGTATATACTGTAGTATCCGTGTGCGTATGACATATCAGTATACAAGTGAAGGTGAGTGT
GGCAAGTGGTGGTGATGGTATAGAGTGATAGGGTAAGTATATGTGTATTGTTTACGATCAT

TTGTTCGCGTTTCAATAGATGGTGGGTGAACAACAGTACAGTGAGTAGGACATGGTGGATG
GTAGG

Chr 12-R
AAAGAGTGATAAAGATTTCGTTATTGGGTTCATTGCTCTAGAGTCAATTGTTTTTGTATTATT
GTTGAAGAATAGAATATTTTTATGTTTAGGTGATTTTAGTGGTGATTTTTCTGTAATATTGGC
ATAAGTGTATTTAAATTGAGTGGTTAGTATATGGTGCAAAAGTAATATAACGTATGTATTAAG
AGCATTTTTACAATATTCGAGGCCACTGAATGAGATATAGATATTAAAATGTGGATAATCAT
GGGATTTATGGGTAAATGGCACAGAGTATAGACCGCTGAATAAGGCAAGTGCCGTGCATA
ATGATGTGAGTGCATTTGGCACTGATTTAGTGAGAGATGGGCCATGGAGTGGAGTGGAAT
ATGAGAGTAGGGTAAGTTGAGATGGTATATACTGTAGTATCCGTGTGCGTATGACATATCA
GTATACAAGTGAGGTGAGTGTGGCAAGTGGTGGTGATGGTATAGAGTGATAGGGTAAGTA
TATGTGTATTGTTTACGATCATTTGTTAACGTTTCAATATGGTGGTAGAACAACAGTATAGTG
AGTAGGACATGGTGGATGGTAGGGTAATGGTAGGGTAAGTGGTGGTGGAGTTGGATATGG
GTAATTGGAGGGTAACGGTTATGGTGGACGGTAACTTGTGTGGTAGTAAGTAGAGAGATG
GATGGTGGTTGGGAGTGGTATAGTTGAATGGGACAGGGTAACGACTGGGGAGGTAGGGT
AATGGAGGGTAAGTTTGGAGACAGGTTGGTCAGGGTTAGAGTAGGGTAGCGTTAGGGTTA
GGGTTGTGTTAAGGGTGTGGGTGTGGTGTGTGGGTGTGGTGTGTGGGTGTGGTGTGGGT
GTGGTGTGGGTGTGGTGTGGGTGTGGTGTGTGGGTG

Chr 4-R
GTTATTGGGTTCATTGCTCTAGAGTCAATTGTTTTTGTATTATTGTTGAAGAATAGAATATTT
TTATGTTTAGGTGATTTTAGTGGTGATTTTTCTGTAATATTGGCATAAGTGTATTTAAATTGA
GTGGTTAGTATATGGTGCAAAAGTAATATAACGTATGTATTAAGAGCATTTTTACAATATTCG
AGGCCACTGAATGAGATATAGATATTAAAATGTGGATAATCATGGGATTTATGGGTAAATGG
CACAGAGTATAGACCGCTGAGGCAAGTGCCGTGCATAATGATGTGAGTGCATTTGGCACT
GATTTAGTGAGAGATGGGCCATGGAGTGGAGTGGAATATGAGAGTAGGGTAAGTTGAGAT
GGTATATACTGTAGTATCCGTGTGCGTATGACATATCAGTATACAAGTGAAGGTGAGTGTG
GCAAGTGGTGGTGATGGTATAGAGTGGTAGAGTAAGTATATGTGTATTGTTTACGATCATTT
GTTAGCGTTTCAATAGTGGTGGGTAGAACAATAGTATGGTGAGTAGTAGATGGGAGATGGT
AGGGTAAGTGGTAGTGGAGTTGGATATGGGTAATTGGAGGGTAACGGTTATGGTGGACGG
TCGGTTGGTGGTAGTACACAGGGAGATGGATGGTGGTTGGGGTGGTATAGTTGAATGAGT
CAGG

Chr 3-R
CGTTATTGGGTTCATTGCTCTAGAGTCAATTGTTTTTGTATTATTGTTGAAGAATAGAATATT
TTTATGTTTAGGTGATTTTAGTGGTGATTTTTCTGTAATATTGGCATAAGTGTATTTAAATTG
AGTGGTTAGTAGATCCCTAAAAAGCATATAACGTATGTATTAAGAGCATTTTTACAATATTCG
AGGCCACTGAATGAGATATAGATATTAAAATGTGGATAATCATGGGATTTATGGGTAAATGG
CACAGAGTATAGACCGCTGAGGCAAGTGCCGTGCATAATGATGATGTGAGTGCATTTGGC
ACTGATTTAGTGAGAGATGGGCCATGGAGTGGAGTGGAATATGAGAGTAGGGTAAGTTGA
GATGGTATATACTGTAGTATCCGTGTGCGTATGACATATCAGTATACAAGTGAAGGTGAGT
GTGGCAAGTGGTGGTGATGGTATAGAGTGATAGGGTAAGTATATGTGTATTGTTTACGATC
ATTTGTTAACGTTTCAATATGGTGGGTGAACAACAGTACAGTGAGTAGGACATGGTGGATG
GTAGGGTAATAGTAGGGTAAGTGGTGGTGGAGTTGGATATGGGTAATTGGAGGGTAACGG
TTATGATGGGCGGTGGATGGTGGT

Chr 2-L
CGTTATTGGGTTCATTGCTCTAGAGTCAATTGTTTTTGTATTATTGTTGAAGAATAGAATATT
TTTATGTTTAGGTGATTTTAGTGGTGATTTTTCTGTAATATTGGCATAAGTGTATTTAAATTG
AGTGGTTAGTATATGGTGCAAAAGTAATATAACGTATGTATTAAGAGCATTTTTACAATATTC

GAGGCCACGAATGAGATATAGATATTAAAATGTGGATAATCATGGGATTTATGGGTAAATG
GCACAGAGTATAGACCGCTGAGGCAAGTGCCGTGCATAATGATGTGAGTGCATTTGGCAC
TGATTTAGTGAGAGATGGGCCATGGAGTGGAGTGGAATATGAGAGTAGGGTAAGTTGAGA
TGGTATATACTGTAGTATCCGTGGCGCTATGTACATATCAGTATACAAGTGAAGGTGAGTG
TGGCAAGTGGTGGTGATGGTATAGAGTGATAGGGTAAGTATGTGTGTATTATTTACGATCA
TTTATTAGCGTTTCAATAGTGGTGGGTAGAACAATAGTATGGTGAGTAGTAGATGGGAGAT
GGTAGGGTAAGTGGTAGTGAAGTTGAATATGGCTAATTGGAGGGTAACGGTTATGGTGGA
CGGTTGATTGGTGGTAGTAAGTAGAGGGATGGATGGTGGTTGGGAGTGGTATGGTTGAAT
GGGACAGGGTAACAAGTGGAGAGGTAGGGTAATGTGAGGGTAAGTTGAGTGA

Chr 14-R

CAAAGAGTGATAAAGATTTCGTTATTGGGTTCATTGCTCTAGAGTCAATTGTTTTTGTATTAT
TGTTGAAGAATAGAATATTTTTATGTTTAGGTGATTTTAGTGGTGATTTTTCTGTAATATTGG
CATAAGTGTATTTAAATTGAGTGGTTAGTATATGGTGCAAAAGTAATATAACGTATGTATTAA
GAGCATTTTTACAATATTCGAGGCCACTGAATGAGATATAGATATTAAAATGTGGATAATCA
TGGGATTTATGGGTAAATGGCACAGAGTATAGACCGCTGAGGCAAGTGCCGTGCATAATG
ATGTGAGTGCATCTAGTACTGATAAAGTGAGAGATGGGCCATGGAGTGGAATGTGAAGAG
GGGGAAGTTTGAGAGTGGTATACTGTAGCATCTGTGTGCGTATGTCATCTCAATATACAAG
TGATGGTGAGTATGGCATGTGGTGGTGGGATTAGAGTGGTAGGGTAAGTATGTGTGTATTA
TTTACGATCATTTGTTAACGTTTCAATATGGTGGTAGAATAACAGGATAGTGAGTAGGACAT
GGTGGATGGTAGGGTAATGGTAGGGTAAGTGGTGGTGGAGTTGGATATGGGTAATTGGAG
GGTAACGGTTATGGTGGACGGTAACTTGTGTGGTAGTAAGTAGAGAGATGGATGGTGGTT
GGGAGTGGTATAGTTGAATGGGACAGGGTAACGACTGGGGAGGTAGGGTAATGGAGGGT
AAGTTTGGAGACAGGTTGGTCAGGGTTAGAGTAGGGTAGCGTTAGGGTTAGGGTTGTGTT
AAGGGTGTGGGTGTGGTGTGTGGGTGTGGTGTGTGGGTGTGGTGTGGGGTGTGGTGTGG
GTGTGGTGTGGGGTGTGGTGTGTGGGTGTGGGTGTGGGTGTGGGTGTGGGTGTGGTTGT
GGTGTGGGTGTGTGTGTGGGTGTGGTGTGTGGGTGTGGTGTGGGTGTGGGTGTGGTGTG
TGGTGTGGTGTGTGGGTGTGGTGTGGGTGTGGGTGTGGTGTGGGTGTGGTGTGTGGGTG
TGGGTGTGGTGTGTGGGTGTGGGTGT

Chr 12-L

CGTTATTGGGTTCATTGCTCTAGAGTCAATTGTTTTTGTATTATTGTTGAAGAATAGAATATT
TTTATGTTTAGGTGATTTTAGTGGTGATTTTTCTGTAATATTGGCATAAGTGTATTTAAATTG
AGTGGTTAGTATATGGTGCAAAAGTAATATAACGTATGTATTAAGAGCATTTTTACAATATTC
GAGGCCACTGAATGAGATATAGATATTAAAATGTGGATAATCATGGGATTTATGGGTAAATG
GCACAGAGTATAGACCGCTGAGGCAAGTGCCGTGCATAATGATGCGAGTGCATTTGGTAC
TGATGGTGAGAGATGGGTGATGGAGTGGAATGTGAGAGTAGGGTAAGTTTGAGAGTGGTA
TATACTGTAGCATCCGTGTGCATATGCCATATCAGTATACAAGTGAAGGTGAGTATGGCAT
GTGGTAGTGGGATTAGAGTGGTAGGATAAGTATATGTGTATTATTTACGATCATTTGTAGAC
GTTTCAATATGGTGGGTGAACAACAGTACAGTGAGTAGGACATCGTCGATGGTAGGGTAA
GCGGTAGTGGAGTTGGATATGGGTAATTGGAGGGTAACGGTTATGGTGGACGGTGGTTAG
TGGTAAGTAGAGAGATGGATGGTGGTTGGGAGTGGTACGGTTGAATGAGACAGGGTAACG
AGTGGAGAGGTAGGGTAATGGAGGGTAGGTTTGGAGGCAGGTTCATCAGGGTCTGATTAG
GGGTTGT

Chr 4-R

CGTTATTGGGTTCATTGCTCTAGAGTCAATTGTTTTTGTATTATTGTTGAAGAATAGAATATT
TTTATGTTTAGGTGATTTTAGTGGTGATTTTTCTGTAATATTGGCATAAGTGTATTTAAATTG
AGTGGTTAGTATATGGTGCAAAAGTAATATAACGTATGTATTAAGAGCATTTTTACAATATTC
GAGGCCACTGAATGAGATATAGATATTAAAATGTGGATAATCATGGGATTTATGGGTAAATG
GCACAGAGTATAGACCGCTGAGGCAAGTGCCGTGCATAATGATGTGAGTGCATTTGGCAC

TGATTTAGTGAGAGATGGGCCATGGAGTGGAGTGGAATATGAGAGTAGGGTAAGTTGAGA
TGGTATATACTGTAGTATCCGTGTGCGTATGACATATCAGTATACAAGTGAAGGTGAGTGT
GGCAAGTGGTGGTGATGGTATAGAGTGATAGGGTAAGTATATGTGTATTGTTTACGATCAT
TTGTTAGCGTTTCAATAGTGGTGGGTAGAACAATAGTATGGTGAGTAGTAGATGGGAGATG
GTAGGGTAAGTGGTAGTGGAGTTGGATATGGGTAATTGGAGGGTAACGGTTATGGTGGAC
GGTCGGTTGGTGGTAGTACACAGGGAGATGGATGGTGGTTGGGGTGGCATAGTTGAATGA
GTCAGGGTAACGAGTGGGGAGGTAGGGTAATGGAGGGTAAGTTGAGAGACAGGTTGGTC
AGGGTTGGATTGTGTTAGTGTTAGGGTTAGG

Chr 10-R
GCAAAGAGTGATAAAGATTTCGTTATTGGGTTCATTGCTCTAGAGTCAATTGTTTTTGTATTA
TTGTTGAAGAATAGAATATTTTTATGTTTAGGTGATTTTAGTGGTGATTTTTCTGTAATATTG
GCATAAGTGTATTTAAATTGAGTGGTTAGTATATGGTGCAAAAGTAATATAACGTATGTATTA
AGAGCATTTTTACAATATTCGAGGCCACTGAATGAGATATAGATATTAAAATGTGGATAATC
ATGGGATTTATGGGTAAATGGCACAGAGTATAGACCGCTGAGGCAAGTGCCGTGCATAAT
GATGTGAGTGCATTTGGCACTGATTTAGTGAGAGATGGGCCATGGAGTGGAGTGGAATAT
GAGGGTAGGGTAGTTGATGGTATATACTGTAGTATCCGTGTGCGTATGACATATCAGTATA
CAAGTGAAGGTGAGTGTGGCAAGTGGTGGTGATGGTATAGAGTGATAGGGTAAGTATATG
TGTATTGTTTACGATTATTTGTTAACGTTTCAATATGGAGGGTAGAACAACAGTACAGTGAG
TAGGACATGGTGGATGGTAGGGTAATAGTAGGGTAATGGTAGTGGAGTTGGATATGGGTA
ATTGGAGGGTAACGGTTATGGTGGACGGTGGGTTGGTGGTAGTA

Chr 4-R
GTTATTGGGTTCATTGCTCTAGAGTCAATTGTTTTTGTATTATTGTTGAAGAAATAGAATGTT
TTTATGTTTAGGTGATTTTAGTGGTGATTTTTCTGTAATATTGGCATAAGTGTATTTAAATTG
AGTGGTTAGTATATGGTGCAAAAGTAATGTAACGTATGTATTAAGAGCATTTTTACAATATTC
GAGGCCACTGAATGAGATATAGATATTAAAATGTGGATAATCATGGGATTTATGGGTAAATG
GCACAGAGTATAGACCGCTGAGGCAAGTGCCGTGCATAATGATGTGAGTGCATTTGGCAC
TGATTTAGTGAGAGACGGCCATGGGAGGGAGTGGAATATGAGAGTAGGGTAAGTTGAGAT
GGTATATACTGTAGTATCCGTGTGCGTATGACATATCAGTATACAAGTGAAGGTGAGTGTG
GCAAGTGGTGGTGATGGTATAGAGTGATAGGGTAAGTATATGTGTATTGTTTACGATCATTT
GTTAGCGTTTCAATAGTGGTGGGTAGAACAATAGTATGGTGAGTAGTAGATGGGAGATGGT
AGGGTAAGTGGTAGTGGAGTTGGATATGGGTAATTGGAGGGTAACGGTTATGGTGGACGT
CGGT

Chr 4-L
TCGTTATTGGGTTCATTGCTTATAGTTGTATTGTTTTTGTATTATTGTTGAAGAATAGAATATT
TTTATGTTTAGGTGATTTTAGTGGTGATTTTTCTGTAATATTGGCATAAGTGTATTTAAATTG
AGTGGTTAGTATATGGTGCAAAAGTAATATAACGTATGTATTAAGAGCATTTTTACAATATTC
GAGGCCACTGAATGAGATATAGATATTAAAATGTGGATAATCATGGGATTTATGGGTAAATG
GCACAGAGTATAGACCGCTGAGGCAGTGCTCTATGATGTGAGTGCATTTGGCACTGATTTA
GTGAGAGATGGGCCATGGAGTGGAGTGGAATATGAGAGTAGGGTAAGTTGAGATGGTATA
TACTGTAGTATCCGTGTGCGTATGACATATCAGTATACAAGTGAAGGTGAGTGTGGCAAGT
GGTGGTGATGGTATAGAGTGATAGGGTAAGTATATGTGTATTGTTTACGATCATTTGTTAAC
GTTTCAATATGGAGGGTAGAACAACAGTACAGTGAGTAGGACATGGTGGATGGTAGGGTA
ATAGTAGGGTAAGTGGTAGTGGAGTTGGATATGGGTAATTGGAGGGTAACGGTTATGGTG
GACGGTGGTTAGTGGGGTAAGTAGAGAGATGGATGGTGGTTGGGAGTGGATGGTTGAGT
GGGGCAGGGTAACGAGTGGGGAGGTAGGGTAATGTGAGGGTAGGTTTGGAGACAGGTAA
AATCAGGGTTAGAGAGGCAGCGTTAGGGGTAGGTGTGTGGTGTGTGGGTGTGGGTGTGG
TGTGTGGGTGTGGGTGTGGTGTGGGTGTGGGTGTGGTGTGGTGTGGTGTGTGGTGTGTG
GGTGTGGGTGTGTGGGTGTGTGGGTGTGGGTGTGTG

Chr 14-R
CGTTATTGGGTTCATTGCTCTAGAGTCAATTGTTTTTGTATTATTGTTGAAGAATAGAATATT
TTTATGTTTAGGTGATTTTAGTGGTGATTTTTCTGTAATATTGGCATAAGTGTATTTAAATTG
AGTGGTTAGTATATGGTGCAAAAGTAATATAACGTATGTATTAAGAGCATTTTTACAATATTC
GAGGCCACTGAATGAGATATAGATATTAAAATGTGGATAATCATGGGATTTATGGGTAAATG
GCACAGAGTATAGACCGCTGAGGCAAGTGCCGTGCATAATGATGTGAGTGCATTTGGCAC
TGATTTAGTGAGAGATGGGCCATGGAGTGGAGTGGAATATGAGAGTAGGGTAAGTTGAGA
TGGTATATACTGTAGTATCCGTGTGCGTATGACATATCAGTATACAAGTGAAGGTGAGTGT
GGCAAGTGGTGGTGATGGTATAGAGTGATAGGGTAAGTATATGTGTATTGTTTACGATCAT
TTGTTAACGTTTCATATGGTGGGTGAACAACAGTATAGTGAGTAGCAGATGGGGGATGGTA
GG

Chr 14-L
GTTATTGGGTTCATTGCTCTAGAGTCAATTGTTTTTGTATTATTGTTGAAGAATAGAATATTT
TTATGTTTAGGTGATTTTAGTGGTGATTTTTCGTAATATTGGCATAAGTGTATTTAAATTGAG
TGGTTAGTATATGGTGCAAAAGTAATATAACGTATGTATTAAGAGCATTTTTACAATATTCGA
GGCCACTGAATGAGATATAGATATTAAAATGTGGATAATCATGGGATTTATGGGTAAATGGC
ACAGAGTATAGACCGCTGAGGCAAGTGCCGTGCATAATGATGTGAGTGCATTTGGCACTG
ATTTAGTGAGAGATGGGCCATGGAGTGGAGTGGAATATGAGAGTAGGGTAAGTTGAGATG
GTATATACTGTAGTATCCGTGTGCGTATGACATATCAGTATACAAGTGAAGGTGAGTATGG
CATGTGGTAGTGGGATTAGAGTGGTAGGGTAAGTATATGTGTATTATTTACGATTATTTGTT
AACGTTTCAATATGGAGGGTAGAACAACAGTATAGTGAGTAGCAGATGGTCGATG

Chr 7-R
GTTATTGGGTTCATTGCTCTAGAGTCAATTGTTTTTGTATTATTGTTGAAGAATAGAATATTT
TTATGTTTAGGTGATTTTAGTGGTGATTTTTCTGTAATATTGGCATAAGTGTATTTAAATTGA
GTGGCTAGTATATGGTGCAAAAGTAATATAACGTATGTATTAAGAGCATTTTTACAATATTC
GAGGCCACTGAATGAGATATAGATATTAAAATGTGGATAATCATGGGATTTATGGGTAAATG
GCACAGAGTATAGACCGCTGAGGCAAGTGCCGTGCATAATGATGTGAGTGCATTTGGCAC
TGATTTAGTGAGAGATGGGCCATGGAGTGGAGTGGAATATGAGAGTAGGGTAAGTTGAGA
TGGTATATACTGTAGTATCCGTGTGCGTATGACATATCAGTATACAAGTGAAGGTGAGTGT
GGCAAGTGGTGGTGATGGTATAGAGTGATAGGGTAAGTATATGTGTATTGTTTACGATCAT
TTGTTAACATTTCAATATGTTGGGTAGAACAACAGTATAGTGAGTAACAAGATGGGGCATG
GTAGGGAGCAGGGTAAGTGGTAGTGG

Chr 3-R
GTTATTGGGTTCATTGCTCTAGAGTCAATTGTTTTTGTATTATTGTTGAAGAATAGAATATTT
TTATGTTTAGGTGATTTTAGTGGTGATTTTTCTGTAATATTGGCATAAGTGTATTTAAATTGT
GGTTATATATGGTGCAAAAGTAATATAACGTATGTATTAAGAGCATTTTTACAATATTCGAGG
CCACTGAATGAGATATAGATATTAAAATGTGGATAATCATGGGATTTATGGGTAAATGGCAC
AGAGTATAGACCGCTGAGGCAAGTGCCGTGCATAATGATGTGAGTGCATTTGGCACTGATT
TAGTGAGAGATGGGCCATGGAGTGGAGTGGAATATGAGAGTAGGGTAAGTTGAGATGGTA
TATACTGTAGTATCCGTGTGCGTATGACATATCAGTATACAAGTGAAGGTGAGTGTGGCAA
GTGGTGGTGATGGTATAGAGTGATAGGGTAAGTATATGTGTATTGTTTACGATCATTTGTTA
ACGTTTCAATATGGTGGGTGAACAACAGTACAGTGAGTAGGACATGGTGGATGGTAGGGT
AATAGTAGGGTAAGTGGTGGTGGAGTTGGATATGGGTAATTGGAGGGTAACGGTTATGAT
GGGCGGTGGATGGTGGCAGTAAGTAGAGAGATGGATGGTGGTTGGGAGTGGTATGGTTG
AGTGGGGCAGGGTAACGAGTGGGGAGGTAGGGTAATGTGAGGGTAGGTTTGGAGACAGG
TAAAATCAGGGTTAGAATAGGGTAGTGTTAGGGTAGTGTGTGGTGTGGTGTGTGGTGTGT
GGTGTGTGGGTGTGGTGTGTGTGGGTGTGGGTGTGGTGTGTGTGTGGGTGTG

Chr 2-L
GTTATTGGGTTCATTGCTCTAGAGCCAATTGTTTTTGTATTATTGTTGAAGAATAGAATATTT
TTATGTTTAGGTGATTTTAGTGGTGATTTTTCTGTAATATTGGCATAAGTGTATTTAAATTGA
GTGGTTAGTATATGGTGCAAAAGTAATATAACGTATGTATTAAGAGCATTTTTACAATATTCG
AGGCCACTGAATGAGATATAGATATTAAAATGTGGATAATCATGGGATTTATGGGTAAATGG
CACAGAGTATAGACCGCTGAGGCAAGTGCCGTGCATAATGATGTGAGTGCATTTGGCACT
GATTTAGTGAGAGATGGGCCATGGAGTGGAGTGGAATATGAGAGTAGGGTAAGTTGAGAT
GGTATATACTGTAGTATCCGTGTGCGTATGACATATCAGTATACAAGTGAAGGTGAGTGTG
GCAAGTGGTGGTGATGGTATAGAGTGATAGGGTAAGTATATGTGTATTGTTTACGATCATTT
GTTAACGTTTCAATATGGAGGGTAGAACAACAGTATGGTGAGTAGCAGATGGTGGATGGTA
GAGTAATGGCAGGGTAAGTGGTAGTGAAGTTGAATATGGCTAATTGGAGGGTAACGGTTAT
GGTGGACGGTTGATTGGTGGTAGTAAGTAGAGGGATGGATGGTGGTTG

Chr 11-L
CGTTATTGGGTTCATTGCTCTAGAGTCAATTGTTTTTGTATTATTGTTGAAGAATAGAATATT
TTTATGTTTAGGTGATTTTAGTGGTGATTTTTCCGTAATATTGGCATAAGTGTATTTAAATTG
AGTGGTTAGTATATGGTGCAAAAGTAATATAACGTATGTATTAAGAGCATTTTTACAATATTC
GAGGCCACTGAATGAGATATAGATATTAAAATGTGGATAATCATGGGATCTATGGGTAAAT
GGCACAGAGTATAGACCGCTGAGGCAAGTGCCGTGCATAATGATGTGAGTGCATTTGGCA
CTGATTTAGTGAGAGATGGGCCATGGAGTGGAGTGGAATATGAGAGTAGGGTAAGTTGAG
ATGGTATATACTGTAGTATCCGTGTGCGTATGACATATCAGTATACAAGTGAAGGTGAGTGT
GGCAAGTGGTGGTGATGGTATAGAGTGATAGGGTAAGTATATGTGTATTATTTACGATTATT
TGTTAACGTTTCAATATGGAGGGTAGAACAACAGTACAGTGAGTAGGACATGGTGGATGGT
AGGGTAATGGCAGGGTAAGTGGTAGTGGGGTTAAATATGAGTAATGGGAGGGTAACGGTT
ATGGTGGACGGTGGGCTGGTGACAGTAGAGAGATGGATGGTGGGTGGGAGTGGTATGGT
TGAGTGGGGCAGGGTAACGAGTGGAGAGGTAGGGTAATGTGAGGGTAGGTTTGGAGACA
GGTTGATCAGGGTTGGATTAGAATAGGGTTAGAGTAGTGGGTGTGGTGTGTGGGTGTGGT
GTGTGGGTGTGGTGTGGGTGTGGGT

Chr 14-L
GTTATTGGGTTCATTGCTCTTAGAGTCAATTGTTTTTGTATTATTGTTGAAGAATAGAATATT
TTTATGTTTAGGTGATTTTAGTGGTGATTTTTCTGTAATATTGGCATAAGTGTATTTAAATTG
AGTGGTTAGTATATGGTGCAAAAGTAATATAACGTATGTATTAAGAGCATTTTTACAATATTC
GAGGCCACTGAATGAGATATAGATATTAAAATGTGGATAATCATGGGATTTATGGGTAAATG
GCACAGAGTATAGACCGCTGAGGCAAGTGCCGTGCATAATGATGTGAGTGCATTTGGCAC
TGATTTAGTGAGAGATGGGCCATGGAGTGGAGTGGAATATGAGAGTAGGGTAAGTTGAGA
TGGTATATACTGTAGTATCCGTGTGCGTATGACATATCAGTATACAAGTGAAGGTGAGTGT
GGCAAGTGGTGGTGATGGTATAGAGTGATAGGGTAAGTATATGTGTATTATTTACGATTATT
TGTTAACGTTTCAATATGGAGGGTAGAACAACAGTATAGTGAGTAGCAGATGGTCGATGGT
AGGGTAATGGTAGTAGA

Chr 12-R
GTTATTGGGTTCATTGCTCTAGAGTCAATTGTTTTTGTATTATTGTTGAAGAATAGAATATTT
TTATGTTTAGGTGATTTTAGTGGTGATTTTTCTGTAATATTGGCATAAGTGTATTTAAATTGA
GTGGTTAGTATATGGTGCAAAAGTAATATAACGTATGTATTAAGAGCATTTTTACAATATTCG
GGGCCACTGAATGAGATATAGATATTAAAATGTGGATAATCATGGGATTTATGGGTAAATG
GCACAGAGTATAGACCGCTGAGGCAAGTGCCGTGCATAATGATGTGAGTGCATTTGGCAC
TGATTTAGTGAGAGATGGGCCATGGAGTGGAGTGGAATATGAGAGTAGGGTAAGTTGAGA
TGGTATATACTGTAGTATCCGTGTGCGTATGACATATCAGTATACAAGTGAAGGTGAGTGT
GGCAAGTGGTGGTGATGGTATAGAGTGATAGGGTAAGTATATGTGTATTGTTTACGATCAT

TTGTTAACGTTTCAATATGGGGGGTAGAACAACAGTATGGTGAGTAGTAGATGGGAGATGG
TAGAGGAATGGC

Chr 1-L
CGTTATTGGGTTCATTGCTCTAGAGTCAATTGTTTTTGTATTATTGTTGAAGAATAGAATATT
TTTATGTTTAGGTGATTTTAGTGGTGATTTTTCTGTAATATTGGCATAAGTGTATTTAAATTG
AGTGGTTAGTATATGGTGCAAAAGTAATATAACGTATGTATTAAGAGCATTTTTACAATATTC
GAGGCCACTGAATGAGATATAGATATTAAAATGTGGATAATCATGGGATTCTAATGAAAATG
GCACAGAGTATAGACCGCTGGTGCAAGTGCCGTGCATAATGATGTGAGTGCATTTGGCAC
TGATTTAGTGAGAGATGGGCCATGGAGTGGAGTGGAATATGAGAGTAGGGTAAGTTGAGA
TGGTATATACTGTAGTATCCGTGTGCGTATGACATATCAGTATACAAGTGAAGGTGAGTGT
GGCAAGTGGCGGTGGTATAAAGTGGTAGGGTAAGCACGTGTGTGTTATTTACGGATCATTT
GTTAGCGTTTCAATATGGTGGGTACAGTATGGTGAGTAGGTCATGGTGGATGGTAGGGTAA
TGGTAGGGTAAGTGGCAGTGGGTTGGATATGGGTAATTGGAGGGTAACGGTGGGTGAGT
GGTAGTAAGTAGAGGGATGGATGGTGGTTCGGAGTGGTATGGTTGAATGGGACAGGGTAA
CGAGTGGAGGCAGGGTAATGGAGGGTAAGTTGAGAGACAGGTTGGCCAGGGTTAGATTA
GGGCTGT

Chr 15-L
GATAAAGATTTCGTTATTGGGTTCATTGCTCTAGAGTCAATTGTTTTTGTATTATTGTTGAAG
AATAGAATATTTTTATGTTTAGGTGAAATTAGTGGTGATTTTTCTGTAATATTGGCATAAGTG
TATTTAAATTGAGTGGTTAGTATATGGTGCAAAAGTAATATAACGTATGTATTAAGAGCATTT
TTACAATATTCGAGGCCACTGAATGAGATATAGATATTAAAATGTGGATAATCATGGGATTT
ATGGGTAAATGGCACAGAGTATAGACCGCTGAGGCAAGTGCCGTGCATAATGATGTGAGT
GCATTTGGCACTGATTTAGTGAGAGATGGGCCATGGAGTGGAGTGGAATATGAGAGTAGG
GTAAGTTGAGTATGGTATATACTGTAGTATCCGTGTGCGTATGACATATCAGTATACAAGTG
AAGGTGAGTGTGGCAAGTGGTGGTGATGGTATAGAGTGATAGGGTAAGTATATGTGTATTG
TTTACGATCATTTGTTAGCGTTTCAATATGGTGGGTAGAACAACAGTATAGTGAGTACCAGA
TGATGGATGGTAGAGGAATGGCAGGGTAAGTGGCAGTTGA
